# π-UltraProt: a multimodal foundation model with run-adaptive rescoring for proteomics mass spectrometry

**DOI:** 10.64898/2026.12.12.773531

**Authors:** Pan Liu, Tianze Ling, Yifan Li, Zikun Wang, Chenming Xu, Yunhua Zhong, Jingbo Zhou, Shaorong Chen, Lecheng Zhang, Yixuan Du, Bozhen Hu, Zhiyuan Yuan, Yuqiang Li, Fuchu He, Stan Z. Li, Cheng Chang, Jun Xia

**Affiliations:** Data Science and Analytics Thrust, Information Hub, The Hong Kong University of Science and Technology (Guangzhou), Guangzhou 511453, China; State Key Laboratory of Medical Proteomics, Beijing Proteome Research Center, National Center for Protein Sciences (Beijing), Beijing Institute of Lifeomics, Beijing 102206, China; The Chinese University of Hong Kong, Shenzhen, Guangdong 518172, China; School of Engineering, Westlake University, Hangzhou 310030, China; BioMap Research, Beijing 100086, China; Department of Chemistry, The University of Hong Kong, Hong Kong SAR, China; Research Unit of Proteomics Driven Cancer Precision Medicine, Chinese Academy of Medical Sciences, Beijing 102206, China; School of Computer Science and Technology, Tianjin University, Tianjin 300350, China; AI for Science Center, Shanghai Artificial Intelligence Laboratory, Shanghai 200232, China; School of Engineering, The Hong Kong University of Science and Technology, Hong Kong SAR, China; Institute of Science and Technology for Brain-inspired Intelligence, Fudan University, Shanghai 200433, China; School of Life Sciences, Tsinghua University, Beijing 100084, China; Zhejiang University, Hangzhou 310058, China

## Abstract

Comprehensive, scalable interpretation of tandem mass spectra across diverse tissues, species and acquisition regimes is essential for characterizing proteome diversity and uncovering disease mechanisms. Although public repositories such as MassIVE-KB and ProteomeTools have amassed vast collections of annotated spectra, modeling these heterogeneous spectra within a unified architecture remains a fundamental challenge. Existing pipelines instead assemble fragmented, task-specific models with disjoint representations that leave closely competing candidate sequences difficult to resolve. Here we present *π*-UltraProt (hereafter UltraProt), a 266-million-parameter multimodal foundation model designed to learn the shared language linking peptide sequences and tandem mass spectra through large-scale pretraining on 136 million annotated peptide–spectrum matches. By jointly optimizing spectrum–sequence alignment, autoregressive sequence reconstruction and peak-level fragment annotation, UltraProt learns transferable representations supporting database search, *de novo* sequencing and spectral clustering without further training, as well as fragment-ion intensity, retention-time and collision-cross-section prediction after task-specific fine-tuning. Across multi-species and multi-protease benchmarks, these unified representations consistently deliver leading sequence recall, candidate ranking accuracy, property-prediction fidelity and spectral clustering purity. Building on this fixed pretrained backbone, we further introduce UltraProt+, a run-adaptive rescoring workflow that leverages within-run consensus between native search and teacher-forced decoder scoring to calibrate identification and property evidence without target or decoy labels, adapting directly to spectral variation across acquisition conditions and sample types. Applied to human leukocyte antigen class I immunopeptidomes across genetic perturbations of antigen processing, UltraProt+ substantially expands reproducible, structurally plausible ligand recovery and integrates with quantitative measurements to reveal widespread within-protein ligand remodeling hidden beneath stable source-protein abundance, including pronounced rebalancing of a differentially antibody-recognized NDC80 epitope pair replicated across ERAP1 allotypes in melanoma cells. Deployed on human gastric mucosa and paired gastric cancer cohorts, the framework pushes identification and quantification into the low-signal regime and increases protein sequence coverage. Tracking proteins across paired tissues with protein-specific peptides resolves seven neutrophil-associated proteins at the extreme upper tail of tumor enrichment, backed by residue-level peptide support and orthogonal replication across independent antibody-based and mass-spectrometry cohorts. Together, UltraProt and UltraProt+ establish a generalizable framework for multimodal spectral interpretation and adaptive discovery, empowering deep exploration of complex, low-abundance proteomes and unspecifically cleaved peptidomes.

## 1 Introduction

Liquid chromatography–tandem mass spectrometry (LC–MS/MS) underpins modern proteomics, enabling large-scale identification and quantification of proteins across tissues, species and clinical cohorts [1, 2]. High-resolution instrumentation and open data sharing through repositories such as ProteomeXchange, PRIDE, MassIVE-KB and ProteomeTools have expanded public experimental archives to massive scale, capturing peptide fragmentation across diverse organisms, instruments and acquisition protocols [3–6]. Yet raw tandem mass spectra present intrinsic modeling challenges distinct from discrete biological sequences. Each spectral peak carries continuous mass-to-charge (*m/z*) and intensity values whose chemical identity depends on sequence context, charge state and dissociation chemistry, while the same peptide can exhibit shifted fragment intensities and chromatographic behavior across instruments, collision energies and gradients. In complex biological mixtures, spectral sparsity, noise and heterogeneity leave a substantial fraction of experimental spectra uninterpreted or ambiguous, particularly when multiple candidate sequences explain the observed fragmentation pattern equally well.

Deep learning has reshaped individual stages of computational proteomics. Database search engines such as MSFragger and Sage [7, 8] have been complemented by neural scoring models including DeepSearch and DDA-BERT [9, 10], while *de novo* sequencing models such as Casanovo, InstaNovo, PrimeNovo and XuanjiNovo infer peptide sequences directly from spectra without a reference database [11–14]. In parallel, learned embedding methods such as GLEAMS organize repeated acquisitions by unsupervised spectral clustering [15], and sequence-based predictors including Prosit, pDeep, AlphaPeptDeep and IM2Deep forecast fragment-ion intensities, retention time (RT) and collision cross section (CCS) [16–19]. Post-search rescoring tools such as Mokapot can further combine search scores with predicted properties to separate true matches from false assignments [20]. However, existing workflows typically assemble separately trained, task-specific models with disjoint representations that fail to share structural knowledge across spectrum annotation, sequence generation and property prediction. Moreover, conventional rescoring generally relies on target–decoy supervision to fit feature weights [20, 21] rather than exploiting cross-task consistency directly within each acquisition. Although emerging foundation models such as DreaMS in small-molecule mass spectrometry demonstrate the promise of large-scale spectral pretraining [22], a unified multimodal framework uniting sequence inference, property modeling and adaptive candidate scoring for proteomics remains lacking.

Here we introduce *π*-UltraProt (hereafter UltraProt), a 266-million-parameter multimodal foundation model pretrained on 136 million annotated peptide–spectrum matches (PSMs) aggregated from MassIVE-KB, a human liver tissue proteome and the ProteomeTools synthetic peptide collection [5, 6, 23] (Fig. 1). Standardized curation unifies peptide representations, precursor metadata, fragment peaks and shared fragment-ion and neutral-loss annotations across diverse dissociation modes. Within a single transformer architecture connecting a spectral encoder, a peptide encoder and an autoregressive peptide decoder with shared peptide-side parameters, UltraProt jointly optimizes bidirectional spectrum–sequence alignment, autoregressive sequence reconstruction and peak-level fragment annotation. The resulting shared representations directly support database search, *de novo* sequencing and unsupervised spectral clustering without additional training, while separate fine-tuning of the peptide encoder yields predictors for fragment-ion intensities, RT and CCS. To unify these complementary cues during sequence assignment, we pair the frozen backbone with UltraProt+, a run-adaptive workflow that combines search, decoding, property-agreement and peak-matching signals for every candidate peptide. Within every MS run, agreement between native database search and teacher-forced decoder scoring provides consensus supervision to fit a run-specific rescoring classifier without target or decoy labels, adapting candidate ranking directly to sample- and instrument-specific spectral variation while keeping all neural network weights fixed.

**Figure 1.**
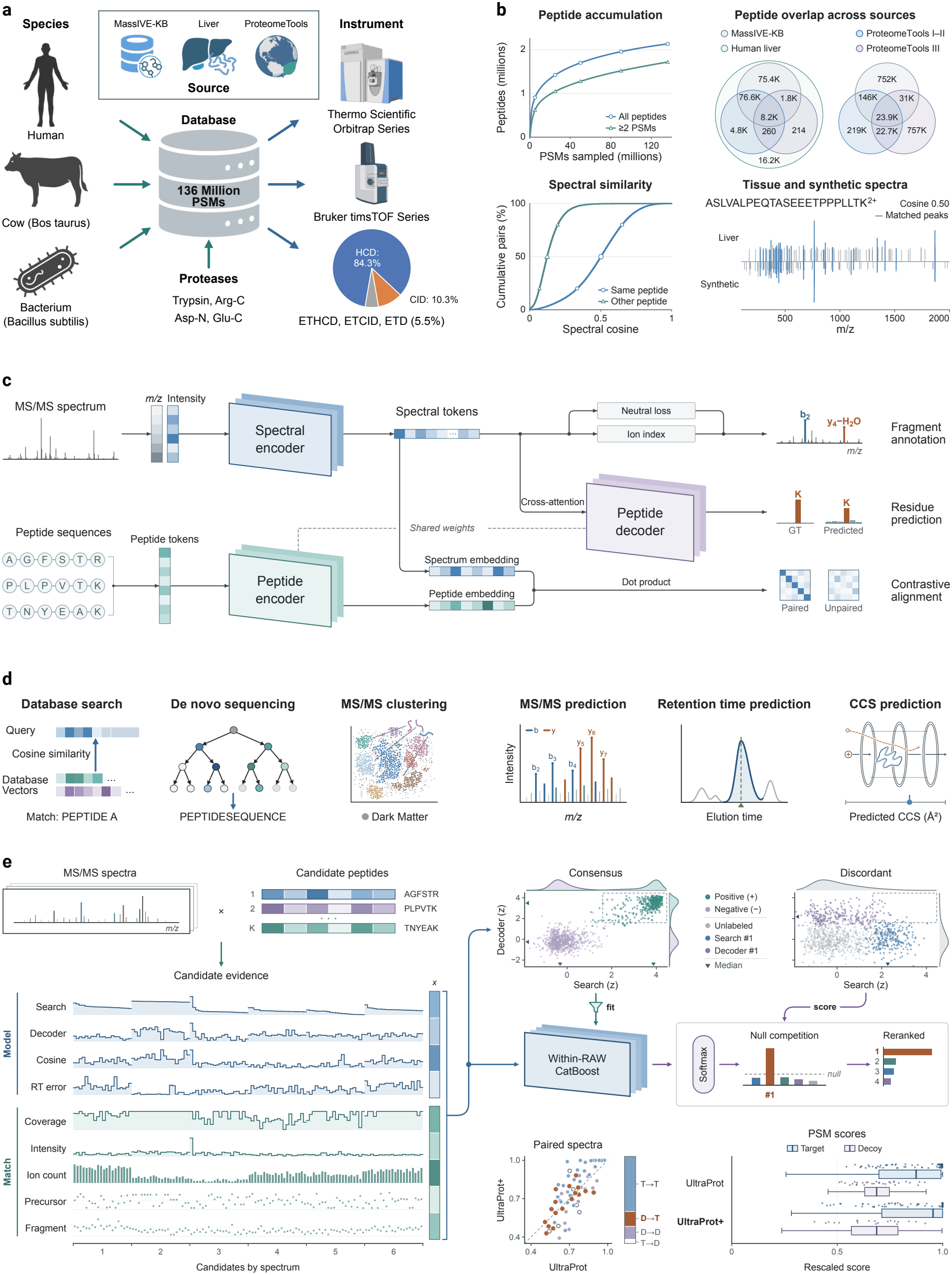
UltraProt multimodal pretraining and run-adaptive peptide identification. **a**, Five-source pretraining corpus of 136,151,040 annotated PSMs spanning MassIVE-KB, human liver (IPX0000937001) and three ProteomeTools collections; schematic icons illustrate example species, instruments and proteases, and the pie chart summarizes dissociation modes (HCD 84.3%, CID 10.3% and combined EThcD, ETciD and ETD 5.5%). **b**, Sequence coverage and cross-source spectral reproducibility. Top left, expected distinct unmodified peptide backbones sampled without replacement at thresholds of at least one (2.13 million) or two (1.72 million) PSMs. Top right, mutually exclusive intersections across MassIVE-KB, ProteomeTools I–II and ProteomeTools III, stratified by presence (left) versus absence (right) in human liver (8,196 shared across all four groups and 16,173 liver-exclusive). Bottom left, cumulative spectral cosine similarity across 81,821 charge-matched precursors (69,785 sequences) comparing liver tissue spectra with same-peptide synthetic spectra (median 0.502) or matched different-peptide controls (median 0.122). Bottom right, mirror spectra for the median-similarity pair ASLVALPEQTASEEETPPPLLTK^2+^ (cosine 0.50; matched peaks in blue). **c**, Joint pretraining architecture uniting spectrum–sequence contrastive alignment, autoregressive peptide reconstruction and peak-level fragment-ion and neutral-loss annotation across a shared multimodal transformer. **d**, Direct zero-shot deployment for database search, *de novo* sequencing and spectral clustering (left), alongside separate peptide-encoder fine-tuning for fragment-intensity, RT and CCS prediction (right). **e**, Run-adaptive candidate rescoring with UltraProt+. Left, four model-derived scores and five spectrum–peptide match features from six representative spectra (PXD011821) forming candidate feature vectors. Top right, within-run consensus spectra supply positive (+) and strictly dominated negative (*−*) pseudo-labels to fit a CatBoost classifier without target or decoy labels; this classifier then rescores all candidate pools via softmax null competition. Bottom right, paired top-PSM score transitions across one gastric fundus RAW file (*n* = 55,240 spectra; T*→*T, D*→*T, D*→*D and T*→*D stacked bar; 96 sampled spectra plotted) and rescaled target versus decoy score distributions.

We evaluate the versatility and biological utility of this framework across three tiers of proteomic analysis. First, across multi-species and multi-protease benchmarks, UltraProt improves *de novo* peptide recall, candidate ranking, RT and CCS accuracy, fragment-intensity prediction and spectral clustering purity, while UltraProt+ achieves the highest identification yield across 97 multi-species acquisitions. Second, applied to human leukocyte antigen class I (HLA-I) immunopeptidomics across wild-type and 11 single-gene knockout HAP1 backgrounds, UltraProt+ identifies 57.46% more distinct peptides than the strongest comparator while preserving canonical anchor motifs and orthogonal sequence support. Integrated with quantitative profiling, these assignments expose widespread within-protein ligand remodeling across antigen-processing perturbations despite stable source-protein abundance, exemplified by a sharp shift in a functionally annotated NDC80 epitope pair whose direction recurs across reconstituted ERAP1 allotypes in an independent melanoma dataset. Third, in clinical gastric proteomics, UltraProt+ identifies 25.86% more distinct peptides on a regional benchmark, with gains concentrated at the lowest signal intensities, increases protein sequence coverage and expands paired gastric cancer detection across 49 patients. Using uniquely mapping peptides to compare matched tumor and adjacent samples surfaces seven neutrophil-associated proteins at the top of the tumor-enrichment distribution, corroborated by fragment-level evidence and external ELISA, Olink and mass-spectrometry validation datasets. Together, these results establish unified multimodal pretraining coupled with consensus-guided rescoring as a generalizable basis for deep, adaptive spectral interpretation across complex biological systems.

## 2 Results

### 2.1 UltraProt unites multimodal spectral pretraining with adaptive candidate rescoring

Learning generalizable relationships between peptide sequences and tandem mass spectra requires broad coverage of fragmentation diversity and experimental acquisition contexts. We assembled a pretraining corpus of 136 million annotated peptide–spectrum matches (PSMs) from five public resources, where three ProteomeTools synthetic-peptide collections contribute 59.5% of records, MassIVE-KB contributes 25.9% and a human liver tissue proteome dataset supplies 14.6% (Fig. 1a) [5, 6, 23]. Across the corpus, higher-energy collisional dissociation accounts for 84.3% of spectra, collision-induced dissociation for 10.3% and electron-transfer dissociation modes for 5.5%. Removing modification annotations yielded 2.13 million distinct peptide backbones spanning 6 to 51 residues, of which 1.72 million, or 80.5%, appeared in at least two spectra. Each resource added complementary coverage, with 81.3% of backbones unique to a single source and 18.7% shared across at least two, including 8,196 present in all four grouped collections (with ProteomeTools I and II combined). These shared peptides bridge biological and synthetic spectra within the corpus. Across 81,821 evaluable charge-matched precursors covering 69,785 sequences present in both human liver and ProteomeTools, same-peptide pairs reached a median cosine similarity of 0.502 compared with 0.122 for different-peptide controls, 4.1-fold higher (Fig. 1b and Supplementary Note 1). Even at the distribution median, paired tissue and synthetic spectra retain shared diagnostic fragment peaks despite shifts in relative intensity.

UltraProt is a 266-million-parameter multimodal transformer uniting a spectral encoder with a peptide encoder and an autoregressive peptide decoder that share peptide-token representations and self-attention projections (Fig. 1c). Rather than training separate task-specific models, we supervise these modules jointly with three complementary objectives. Bidirectional contrastive alignment maps matched spectra and peptides into a shared embedding space, autoregressive sequence reconstruction generates amino-acid residues conditioned on the observed spectrum, and peak-level annotation supervises individual peaks with fragment-ion and neutral-loss labels. Together, these pretrained representations support six core proteomics tasks through a single interface (Fig. 1d and Supplementary Note 2). Without further training, UltraProt performs database search by embedding similarity, *de novo* peptide sequencing by mass-constrained decoding and spectral clustering in the shared embedding space. Separately fine-tuning the peptide encoder adapts the backbone to predict fragment-ion intensities, retention time (RT) and collision cross section (CCS) [16, 24].

Because competing candidate peptides can yield comparable embedding similarity to the same tandem spectrum, native search alone can leave closely matched assignments unresolved. We therefore developed UltraProt+, a run-adaptive candidate rescoring workflow that integrates pretrained identification and property predictors while keeping all neural weights fixed (Fig. 1e). For each candidate, UltraProt+ combines four model-derived signals, namely native search score, decoder sequence likelihood, fragment-intensity similarity and within-run calibrated RT error, with five spectrum–peptide match features capturing coverage, explained intensity, matched-ion count and mass accuracy. Crucially, adaptation requires no target or decoy labels. Within each MS run, consensus spectra on which native search and the decoder uniquely agree on the top candidate provide positive pseudo-labels, while alternatives strictly dominated by both criteria provide negative pseudo-labels. A lightweight CatBoost classifier fitted to these consensus comparisons then scores all candidate pools, including discordant spectra where the two scorers disagree, and calibrates each score against competing candidates via softmax null competition (Supplementary Note 3) [25]. Within-run adaptation widens separation between target and decoy score distributions and promotes true matches over competing decoys, connecting multimodal pretraining directly to adaptive sequence assignment across diverse proteomics regimes.

### 2.2 UltraProt improves cross-species *de novo* sequencing and database search sensitivity

*De novo* sequencing infers peptide sequences directly from tandem mass spectra without a reference database, providing a stringent test of cross-species generalization. We benchmarked UltraProt against DeepNovo, Casanovo, InstaNovo, PrimeNovo and XuanjiNovo on the nine-species dataset using a beam size of five, counting a spectrum as recovered when any of the top five candidates matched the reference sequence [11–14, 26]. Although several methods recovered most references among their highest-confidence predictions, performance diverged rapidly as more spectra were retained. At 80% coverage, UltraProt achieved the highest peptide recall in all nine species, including 92.0% on the human dataset compared with 77.1% for InstaNovo, the next-best method (Fig. 2a). Across all evaluable spectra, UltraProt recalled 64% to 81% of reference peptides across species, exceeding the strongest comparator by 4.9 to 16.7 percentage points in every species (Fig. 2b).

**Figure 2.**
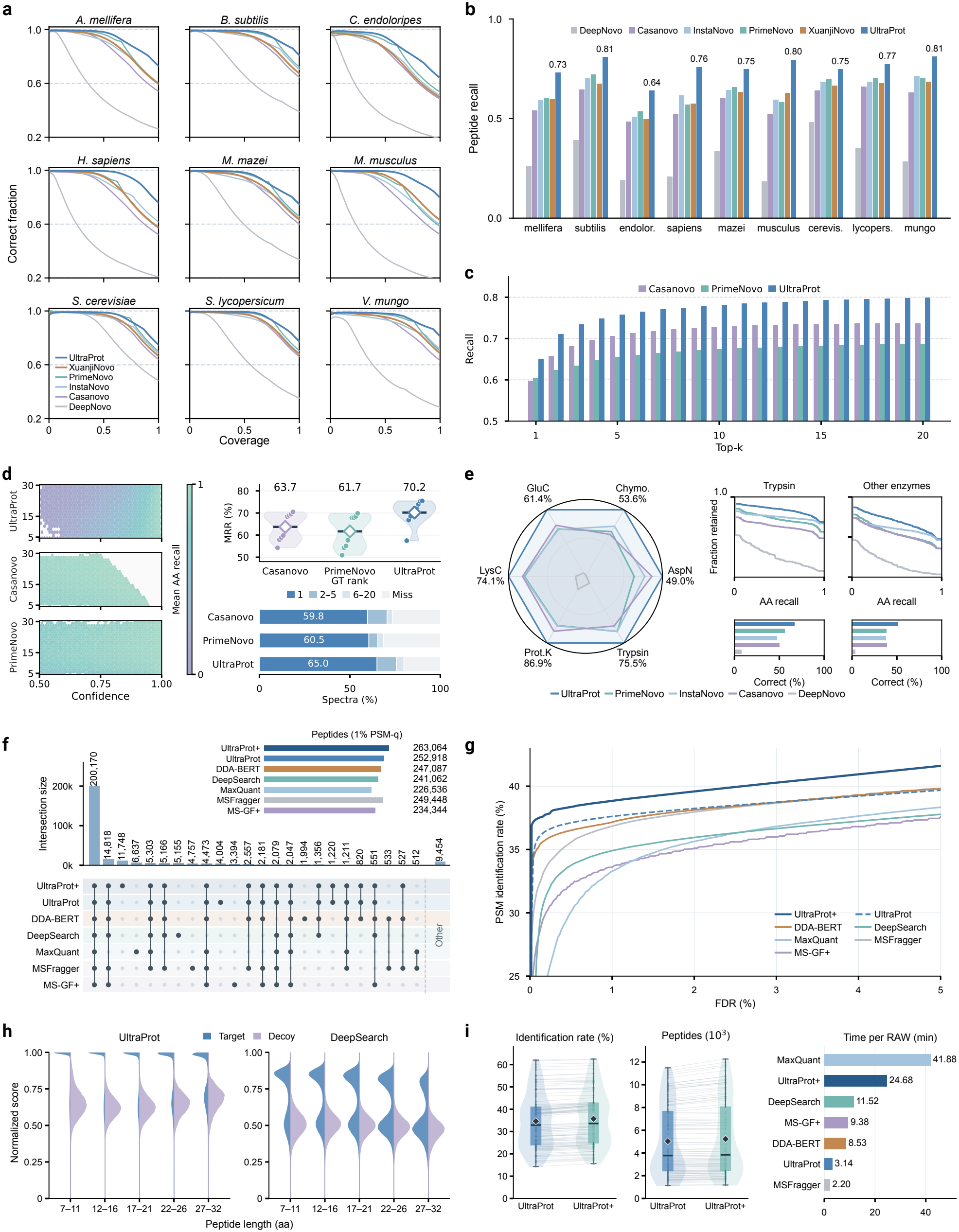
UltraProt *de novo* peptide sequencing and database search benchmarks. **a**, Top-5 peptide recall versus confidence-filtered spectral coverage across nine species for DeepNovo, Casanovo, InstaNovo, PrimeNovo, XuanjiNovo and UltraProt (beam size 5). **b**, Full-coverage top-5 peptide recall per species in **a**; numeric labels mark UltraProt values. **c**, Cumulative peptide recall as successively lower-ranked candidates are included from top 1 to top 20 for Casanovo, PrimeNovo and UltraProt (beam size 20). **d**, Candidate confidence and ranking from the same top-20 runs. Left, mean amino-acid recall of the first prediction stratified by native confidence and reference peptide length. Upper right, mean reciprocal rank across the nine species. Lower right, distribution of the first matching candidate rank pooled across species. **e**, Multi-enzyme IgG1 sequencing across five heavy-chain digests and light-chain proteinase K (beam size 5). Left, normalized top-5 peptide recall across digests, with raw UltraProt percentages labeled. Right, top-1 residue-recall retention curves and full-peptide accuracy for heavy-chain trypsin and the four shared non-tryptic heavy-chain digests. **f**, Overlap of distinct unmodified peptides identified across seven search workflows in 97 RAW files from four species at 1% PSM FDR, with inset workflow totals. **g**, Fraction of input spectra identified across PSM FDR thresholds up to 5%. **h**, Pre-FDR target and decoy score distributions across five peptide-length groups, scaled within each method. **i**, Left and center, paired per-RAW PSM identification rates and distinct peptide counts comparing UltraProt and UltraProt+ across all 97 files; diamonds denote means. Right, single-RAW runtime on 49,273 human spectra.

When the first prediction misses the reference sequence, practical recovery depends on how highly the true peptide remains ranked and whether confidence scores track residue accuracy. Comparing up to 20 candidates per spectrum across Casanovo, PrimeNovo and UltraProt, UltraProt achieved the highest recall both at rank 1, reaching 65.0% versus 60.5% for PrimeNovo and 59.8% for Casanovo, and across the full top-20 list at 79.9% (Fig. 2c). Of the additional matches recovered below rank 1, 72.4% fell within ranks 2 to 5, lifting cross-species mean reciprocal rank to 70.2%, compared with 63.7% for Casanovo and 61.7% for PrimeNovo (Fig. 2d and Supplementary Fig. S1). For first-ranked predictions, mean amino-acid recall rose consistently with UltraProt confidence at matched peptide lengths, while longer sequences remained harder to reconstruct in full across all methods. UltraProt led both comparators in amino-acid recall across all length bins and in full-sequence recovery up to 44 residues (Supplementary Fig. S2).

To test whether sequencing accuracy holds beyond tryptic cleavage rules, we evaluated an IgG1 antibody digested separately with six proteases comprising trypsin, Lys-C, Glu-C, chymotrypsin, Asp-N and proteinase K [27]. Within the first five candidates, UltraProt achieved the highest recall across all six cleavage specificities, reaching 86.9% on light-chain proteinase K compared with 71.5% for Casanovo, alongside 75.5% on heavy-chain trypsin and 74.1% on Lys-C (Fig. 2e). Across the four non-tryptic digests shared by DeepNovo, Casanovo, InstaNovo, PrimeNovo and UltraProt, similar fractions of first predictions from UltraProt and InstaNovo recovered at least 90% of reference residues, at 52.9% and 50.7%. The gap widened when exact full-peptide identity was required, where UltraProt reached 51.0% full-sequence recovery, compared with 38.7% for Casanovo, 38.1% for PrimeNovo and 37.6% for InstaNovo (Supplementary Fig. S3).

When a reference proteome database is available, embedding-based search can be paired with run-adaptive rescoring across large multi-species cohorts. We compared seven workflows, namely UltraProt+, native UltraProt, MSFragger, DDA-BERT, DeepSearch, MS-GF+ and MaxQuant, across 97 RAW files from human, *Arabidopsis thaliana*, *Caenorhabditis elegans* and *Escherichia coli* at a common 1% PSM false discovery rate (FDR) [7, 9, 10, 28–30]. All seven workflows identified a shared core of 200,170 distinct peptides. Native UltraProt identified 252,918 peptides, surpassing MSFragger at 249,448, the highest-yielding external engine. UltraProt+ retained 98.2% of native UltraProt identifications and expanded its total to 263,064 peptides, including 11,748 found by UltraProt+ alone (Fig. 2f), achieving the highest yield in each species individually (Supplementary Fig. S4). Across PSM FDR thresholds from 0.1% to 5%, UltraProt+ assigned the largest fraction of spectra throughout (Fig. 2g). At 1% FDR, it identified 38.84% of input spectra, compared with 37.62% for native UltraProt and 37.15% for DDA-BERT, the closest external workflow.

Examining score distributions before FDR filtering showed why sensitivity held across peptide sizes. Although target and decoy scores overlapped more on the longest peptides for both UltraProt and DeepSearch, UltraProt preserved a clear high-scoring target population above the decoy bulk across all five length groups (Fig. 2h and Supplementary Fig. S5). Across individual acquisitions, UltraProt+ improved the PSM identification rate in all 97 RAW files relative to native UltraProt with a median paired gain of 0.95 percentage points and identified more distinct peptides in 92 of the 97 files (Fig. 2i). On a human acquisition of 49,273 spectra, native UltraProt completed encoding and search in 3.14 min, second only to MSFragger at 2.20 min and 2.7- to 3.7-fold faster than DDA-BERT at 8.53 min, MS-GF+ at 9.38 min and DeepSearch at 11.52 min. Full evidence extraction and within-run adaptation brought UltraProt+ to 24.68 min, remaining 1.7-fold faster than MaxQuant at 41.88 min (Fig. 2i and Supplementary Note 4). Together, these benchmarks establish UltraProt as a fast, high-sensitivity backbone for both database-free sequencing and proteome-scale search across species and proteases.

### 2.3 UltraProt accurately predicts peptide properties and clusters tandem mass spectra at low error

Chromatographic retention and gas-phase ion mobility provide orthogonal constraints on peptide identity beyond fragment-mass matching. We fine-tuned the pretrained peptide encoder separately for RT and CCS prediction and calibrated RT outputs onto each benchmark’s reference scale in RT units [16, 31]. UltraProt achieved the lowest mean absolute error (MAE), root mean squared error (RMSE) and 90th-percentile absolute error on all four benchmarks (Fig. 3a). On the ProteomeTools Prosit holdout set [6, 16], UltraProt cut MAE by 39.6% relative to Prosit, from 1.82 to 1.10 RT units versus 2.41 for AlphaPeptDeep [18], lowered RMSE from 2.37 to 1.86 and held the lowest median absolute error across all four peptide-length groups. On PXD028248, UltraProt achieved an MAE of 8.65 RT units and an RMSE of 11.23, essentially matching Prosit at 8.66 and 11.26 and outperforming AlphaPeptDeep at 10.45 and 13.21. For CCS, UltraProt reached a Pearson correlation of 0.992 on both benchmarks, achieving an MAE of 9.25 Å^2^ on ProteomeTools synthetic peptides from PXD019086 [24] versus 10.05 for IM2Deep [19] and 14.98 Å^2^ for AlphaPeptDeep. On the cross-platform traveling-wave ion mobility dataset PXD028735, UltraProt lowered MAE to 18.16 Å^2^ versus 18.60 and 21.01 Å^2^, cutting RMSE from 25.88 to 23.44 Å^2^ and 90th-percentile error from 39.23 to 34.26 Å^2^ relative to IM2Deep (Supplementary Fig. S6 and Supplementary Table S5). Thus, the pretrained encoder transfers reliably across chromatographic scales and ion-mobility platforms while curbing extreme errors.

**Figure 3.**
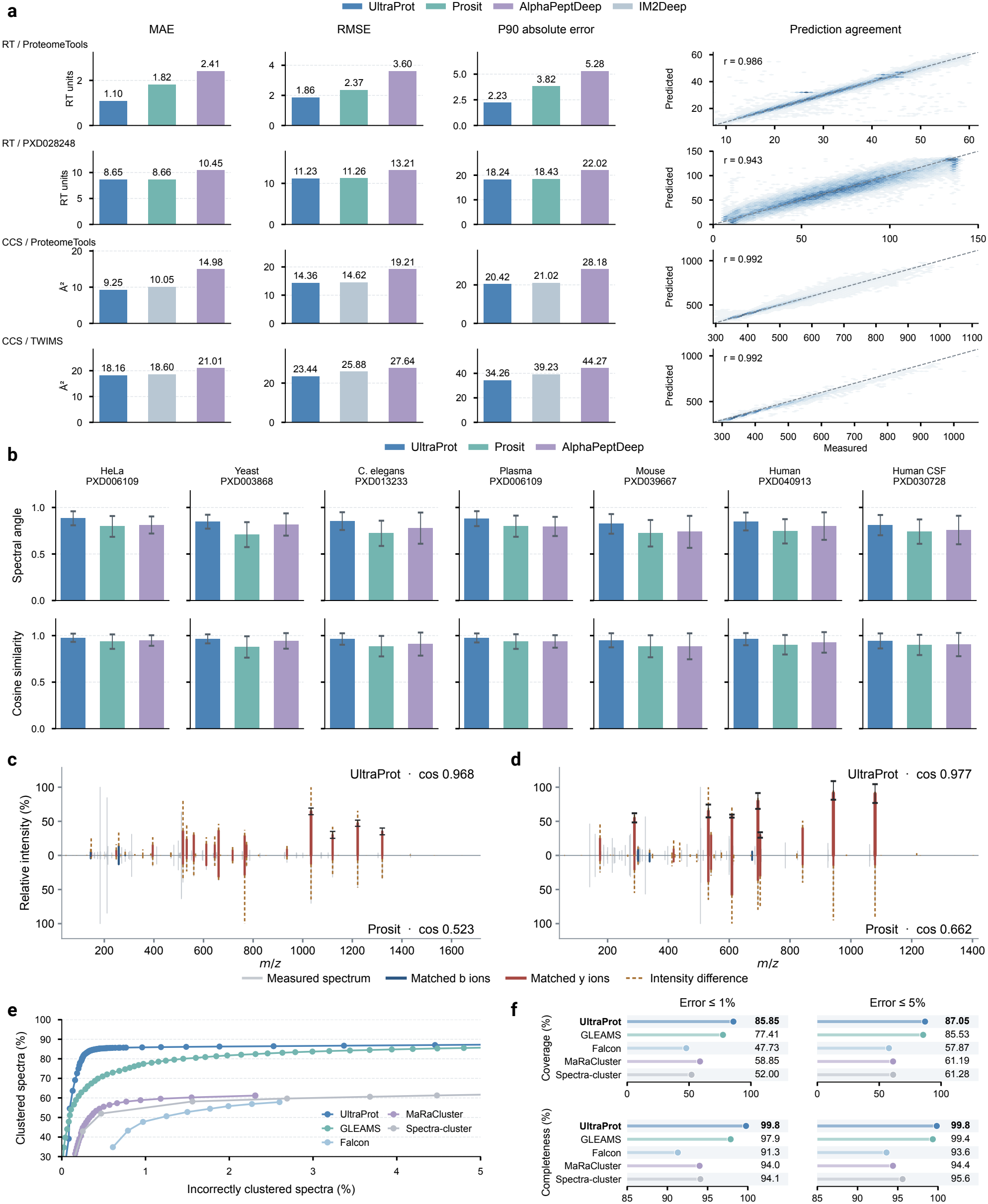
Peptide property prediction and spectral clustering with UltraProt. **a**, RT prediction on the ProteomeTools Prosit holdout set (PXD004732 and PXD010595, labeled RT / ProteomeTools) and PXD028248, and CCS prediction on ProteomeTools synthetic peptides (PXD019086, labeled CCS / ProteomeTools) and on the traveling-wave ion mobility spectrometry (TWIMS) dataset (PXD028735). Bars show mean absolute error (MAE), root mean squared error (RMSE) and the 90th percentile of absolute error. Density plots on the right compare predicted and measured values for UltraProt, where darker shading indicates more observations, dashed lines mark equality and *r* is Pearson’s correlation coefficient. RT predictions are calibrated onto each dataset’s reference RT scale in RT units (Supplementary Fig. S6 and Supplementary Table S5). **b**, Spectral-angle (top row) and cosine (bottom row) similarities between predicted and measured spectra for UltraProt, Prosit and AlphaPeptDeep across seven measured-spectrum collections. Bars show the mean across spectra and error bars indicate *±*1 standard deviation (Supplementary Table S6). **c,d**, Predicted and measured fragment intensities for two human cerebrospinal fluid peptides from PXD030728, SGIPIVTSPYQIHFTK (**c**, four replicate scans) and IWHHTFYNELR (**d**, three replicate scans). UltraProt predictions are shown above the baseline and Prosit predictions below. Gray peaks show a representative measured spectrum, and blue and red show the overlap between predicted and measured intensities for matched *b* and *y* ions, respectively. For selected ions detected in every replicate, black error bars show the median measured intensity *±*1 standard deviation across replicate scans from the same RAW file. Cosine similarities are calculated against the median fragment spectrum, and orange dashed lines indicate intensity differences. **e**, Fraction of 410,366 HeLa spectra (PXD006109) assigned to clusters versus the percentage of incorrectly clustered spectra. **f**, Clustering coverage (top row) and completeness (bottom row) at error ceilings of 1% and 5%. Each method is shown at the highest coverage achieved within the indicated error ceiling, with completeness taken from the same clustering solution and corresponding error rates reported in Supplementary Table S7.

A peptide sequence defines the theoretical *b* and *y* ions at each backbone cleavage, yet measured peak intensities vary widely with sequence context and collision energy. We fine-tuned the peptide encoder for fragment-ion intensity prediction and evaluated seven measured MS/MS collections spanning yeast, nematode, mouse and human samples. UltraProt achieved higher mean cosine and spectral-angle similarities than both Prosit and AlphaPeptDeep in every collection (Fig. 3b). Mean cosine similarity for UltraProt spanned 0.943 in human cerebrospinal fluid to 0.977 in HeLa, compared with 0.885 to 0.947 for AlphaPeptDeep and 0.878 to 0.936 for Prosit. Mean spectral-angle similarity likewise spanned 0.810 to 0.884, versus 0.738 to 0.817 for AlphaPeptDeep and 0.708 to 0.799 for Prosit, so UltraProt’s lowest dataset means exceeded Prosit’s highest on both metrics. Per-spectrum standard deviation was also lowest for UltraProt in both metrics across all seven collections (Supplementary Table S6), confirming consistent intensity modeling across diverse proteomes.

Two human cerebrospinal fluid peptides illustrate how these whole-spectrum gains arise at individual fragment peaks. For SGIPIVTSPYQIHFTK, three consecutive ions, *y*_9_, *y*_10_ and *y*_11_, appeared in all four replicate scans. Prosit underestimated all three peaks and yielded a cosine similarity of 0.523 against the median measured spectrum, whereas UltraProt tracked each peak closely and reached 0.968. For *y*_11_, the median measured relative intensity was 0.35, versus 0.36 predicted by UltraProt and 0.05 by Prosit (Fig. 3c). A second peptide, IWHHTFYNELR, demonstrated accurate intensity ordering across fragment charge states. In the median spectrum from three replicate scans, singly charged *y*_7_ and *y*_8_ were both stronger than doubly charged 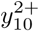. UltraProt preserved this order at a cosine similarity of 0.977, whereas Prosit predicted 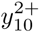 as the strongest of the three and fell to 0.662 (Fig. 3d). Together, these examples show faithful intensity prediction along consecutive cleavage series and across competing charge states.

Repeated acquisitions generate redundant spectra from the same peptide, making clustering valuable for grouping observations before sequence assignment at low false-merge rates [15, 32]. Using 410,366 annotated HeLa spectra from PXD006109, we tested whether the pretrained embeddings used for UltraProt native search directly cluster spectra sharing peptide sequence and precursor charge without further training. At approximately 85% coverage, UltraProt cut the clustering error rate nearly tenfold relative to GLEAMS, from 4.19% to 0.42% [15] (Fig. 3e). At a 1% error ceiling, UltraProt clustered 85.85% of spectra at 0.96% error and 99.8% completeness, surpassing GLEAMS at 77.41% and 97.9% as well as MaRaCluster, Spectra-cluster and Falcon at 58.85%, 52.00% and 47.73% coverage [33–35] (Fig. 3f). This 1%-ceiling coverage already exceeded GLEAMS at a 5% ceiling, 85.53% at 4.80% error and 99.4% completeness, where UltraProt led at 87.05% versus 57.87% to 61.28% for classical tools (Supplementary Table S7). Thus, one pretrained spectral embedding space generalizes directly to high-purity, unsupervised spectrum organization.

### 2.4 UltraProt resolves deep HLA-I immunopeptidomes to uncover within-protein ligand remodeling

HLA class I (HLA-I) immunopeptidomes provide an informative testbed for spectral modeling because endogenous ligands lack fixed enzymatic termini and shift extensively across antigen-processing states. We applied UltraProt to 61 data-dependent acquisition (DDA) runs of HLA-I eluates spanning 44 biological replicates from wild-type HAP1 cells and 11 single-gene knockouts targeting antigen processing and presentation (Fig. 4a) [36]. Against the same canonical human Swiss-Prot database with unspecific digestion across 8 to 14 residues at a within-run PSM *q*-value of 0.01, the run-adaptive UltraProt+ workflow identified 33,201 distinct human peptides after merging I/L, compared with 24,450 for native UltraProt, 21,086 for Sage [8] and 20,802 for MSFragger with Mokapot [20], a 57.46% gain over the highest-yielding external workflow (Fig. 4b and Supplementary Table S8). Among the four workflows, 7,440 sequences were recovered uniquely by UltraProt+, and this identification advantage held in wild-type cells and in every single-gene knockout background (Supplementary Fig. S7). Consistent with canonical HLA-I biology, UltraProt+ identifications concentrated sharply at nine residues with characteristic position-2 and C-terminal anchor motifs across functional backgrounds, captured the expected shift toward 10- and 11-mer peptides upon loss of the trimming aminopeptidase ERAP1 and collapsed in B2M-knockout cells to 159 nine-mers lacking P2 anchor enrichment (Supplementary Fig. S8). Together, these results show that UltraProt expands recovery of unspecifically cleaved endogenous HLA-I ligands across genetic perturbations while preserving canonical immunopeptidome structure.

**Figure 4.**
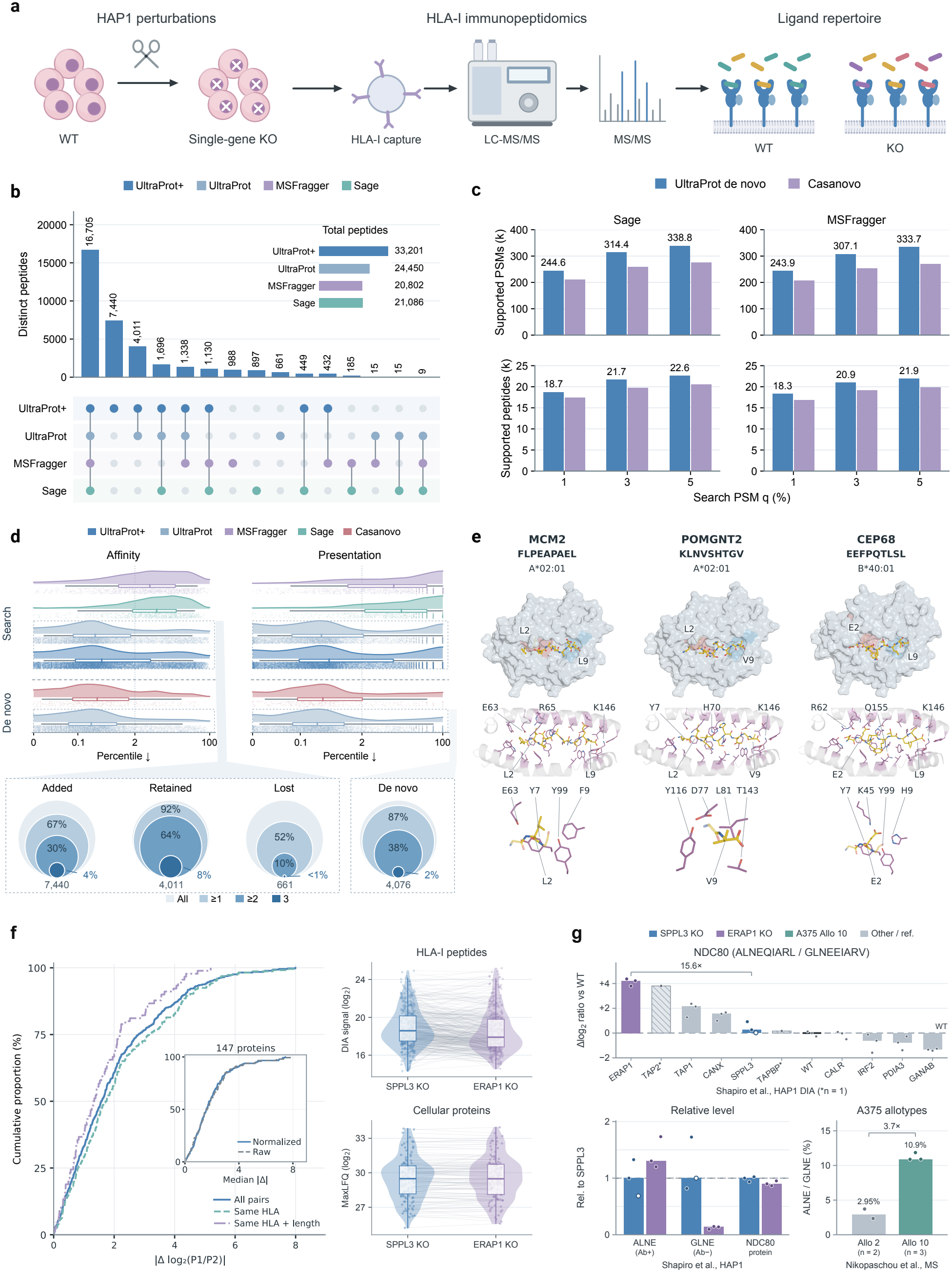
UltraProt expands HLA-I ligand identification and resolves within-protein ligand composition across antigen-processing perturbations. **a**, Experimental workflow for WT HAP1 cells and 11 single-gene knockouts (61 DDA runs, 44 biological replicates), integrated with published DIA and whole-cell proteomics in **f** and **g** [36]. **b**, Totals and intersections of distinct I/L-merged human peptides across four search workflows (within-run PSM *q ≤* 0.01). **c**, Top-1 *de novo* agreement for UltraProt and Casanovo against Sage or MSFragger assignments at PSM *q* of 1%, 3% and 5% (top, PSMs; bottom, distinct peptides). **d**, Predicted HLA affinity and presentation percentile ranks (arcsinh(percentile*/*0.02) axis) for method-exclusive peptides relative to MSFragger and Sage. Nested circles show cumulative fractions of comparator-exclusive UltraProt+ added, retained or lost peptides (relative to native UltraProt after excluding MSFragger and Sage hits) and exclusive proteome-mapped, search-supported *de novo* peptides meeting at least one, two or all three criteria (exact HLA Ligand Atlas match, detection in at least two biological replicates and both affinity and presentation percentiles *≤* 2 for the top presentation allele). **e**, PMGen AlphaFold binding-groove models for FLPEAPAEL (MCM2) and KLNVSHTGV (POMGNT2) bound to HLA-A*02:01 and EEFPQTLSL (CEP68) bound to HLA-B*40:01. **f**, Within-protein ligand composition in ERAP1- versus SPPL3-knockout cells. Left, cumulative |Δ log_2_(*P*_1_/*P*_2_)| across 450 pairs (147 proteins), 226 same-HLA pairs and 90 equal-length same-HLA pairs; inset shows protein-level medians for raw and normalized DIA signals. Right, paired medians for 382 ligands (DIA log_2_ signal) and 111 source proteins (MaxLFQ log_2_ intensity), with boxes denoting medians and interquartile ranges and gray lines linking matched features (overlap counts in Supplementary Fig. S15a). **g**, NDC80 nine-mer pair ALNEQIARL (ALNE, residues 274–282, TCR-mimic Ab+) and GLNEEIARV (GLNE, residues 330–338, control Ab*−* [41]). Top, biological-replicate Δ log_2_(ALNE*/*GLNE) relative to the WT median (4.19%, dashed line) across 11 quantified HAP1 backgrounds (*n* = 3; hatched bars with asterisks, *n* = 1). The bracket marks same-day ERAP1 KO versus SPPL3 KO (2020-12-11; 15.6-fold). Bottom left, median signals relative to SPPL3 KO for ALNE, GLNE and whole-cell NDC80. Bottom right, published A375 cohort comparing ERAP1 allotypes 2 (*n* = 2) and 10 (*n* = 3; back-transformed medians 2.95% versus 10.9%, 3.7-fold) [42]. Points show biological replicates; open circles indicate SPPL3_BR3, confirmed in technical injection R04 (Supplementary Fig. S18).

To verify sequence fidelity and biological compatibility independently of the search score, we combined spectrum-level *de novo* sequencing with peptide-level external evidence. Across spectra assigned by Sage at PSM *q ≤* 0.01 with valid top-1 predictions from both models, UltraProt reconstructed the identical sequence directly from the fragment spectrum in 93.2% of cases, compared with 80.0% for immunopeptide-fine-tuned Casanovo. This advantage held across PSM *q*-value thresholds of 1%, 3% and 5%, with either Sage or MSFragger as the reference and across every perturbation background (Fig. 4c and Supplementary Fig. S9). We next evaluated the 7,440 peptides uniquely added by UltraProt+ by biological-replicate recurrence, exact matches to human HLA-I elution records in the HLA Ligand Atlas [37] and predicted binding and presentation ranks from MHCflurry across the HAP1 alleles HLA-A*02:01, HLA-B*40:01 and HLA-C*03:04 [38]. Of the added set, 2,640 peptides recurred in at least two biological replicates and 547 matched exact external elution records. Combining all three criteria, 4,973 added peptides, or 66.8%, received at least one form of support and 2,221, or 29.9%, received at least two, while retained native UltraProt peptides reached 92% and 64% (Fig. 4d). Predicted affinity and presentation distributions remained favorable across each knockout condition and across individual HLA-I alleles (Supplementary Figs. S10 and S11). In parallel, label-blind spectral embeddings of all 1,499,031 HAP1 tandem mass spectra organized smoothly by precursor charge, precursor *m/z*, peptide length, predicted HLA allele and run recurrence, with assignments exclusive to UltraProt+ overlapping the shared multiply charged core and populating an adjacent singly to doubly charged cluster exhibiting predicted HLA-I compatibility and multi-run recurrence (Supplementary Fig. S12). Thus, the added assignments remain concordant with orthogonal sequencing, prior elution evidence and global spectral organization.

To connect newly assigned sequences to structural presentation geometry, we modeled 12 representative nine-mer candidate complexes using PMGen with AlphaFold parameter sets [39, 40] and inspected measured fragment spectra for five of these ligands (Supplementary Figs. S13 and S14). Focusing on three relaxed complexes for HAP1-expressed alleles, FLPEAPAEL from MCM2 and KLNVSHTGV from POMGNT2 seated their canonical position-2 and position-9 anchor side chains within the hydrophobic B and F pockets of HLA-A*02:01 and formed stabilizing local polar contacts across the groove (Fig. 4e). Likewise, the CEP68-derived nine-mer EEFPQTLSL, which matched a prior HLA-I elution record from normal human thymus in the HLA Ligand Atlas [37] and received concordant *de novo* support from both UltraProt and Casanovo, occupied HLA-B*40:01 with canonical acidic Glu2 and hydrophobic Leu9 anchor orientation. Together, the observed fragment spectra and structural models indicate that newly recovered candidates adopt canonical HLA-I groove geometry.

We next asked whether perturbations yielding comparable total repertoire sizes still remodel the relative composition of ligands derived from the same protein. In UltraProt+ DDA repertoires, ERAP1- and SPPL3-knockout cells yielded 14,107 and 14,092 distinct human peptides, differing by only 15 sequences, yet shared just 8,697, whereas published whole-cell proteomics shared 4,264 of 5,084 detected proteins [36]. Integrating DDA sequence support with published data-independent acquisition (DIA) measurements across all three biological replicates of both knockouts defined 450 non-overlapping ligand pairs from 147 source proteins, encompassing 382 distinct ligands quantified in all six replicates [36]. Across those 382 ligands, UltraProt+ supplied 20,092 accepted PSMs versus 12,169 for Sage, a 65.1% gain, and 12,298 for MSFragger with Mokapot, a 63.4% gain, raising median support from 19.5 and 20.0 to 28.0 biological replicates per ligand and surpassing both individual comparators for 312 ligands. Under the three-replicate cutoff, 57 pairs fell below threshold in Sage and 54 in MSFragger with Mokapot, with 17 pairs across six proteins still below threshold in their union, while direct DDA detection of both members in both knockouts rose from 216 for Sage, 231 for MSFragger with Mokapot and 276 for their union to 315 of 450 pairs (Supplementary Fig. S15 and Supplementary Table S9). In normalized DIA comparisons, 301 of 450 pairs shifted their within-protein ratio by at least twofold, with 437 concordant in sign between raw and normalized signals at Pearson *r* = 0.995. At the protein level, 106 of 147 proteins maintained a median pairwise shift of at least twofold, and this pattern held after excluding the 125 CENPF pairs, with 215 of the remaining 325 pairs shifting at least twofold (Fig. 4f and Supplementary Fig. S16). Remodeling also persisted across 160 of 226 same-allele pairs and 56 of 90 allele- and length-matched pairs. Whereas individual ligands dispersed widely at a median absolute DIA shift of 1.17 log_2_ units, bulk abundance remained stable across the 111 source proteins quantified in both backgrounds at a median absolute MaxLFQ shift of 0.19 log_2_ units.

To illustrate how within-protein ligand shifts affect a functionally annotated epitope pair, we examined two equal-length nine-mers from NDC80, namely ALNEQIARL spanning residues 274–282 and GLNEEIARV spanning residues 330–338, both predicted to bind HLA-A*02:01 and robustly supported across DDA workflows. Prior flow-cytometry assays in peptide-pulsed T2 cells showed that a T-cell receptor-mimic antibody selectively recognizes HLA-A*02-bound ALNEQIARL without binding GLNEEIARV as an autologous specificity control [41]. Across all 11 HAP1 backgrounds with measurable normalized DIA ratios after excluding undetected B2M knockout, SPPL3-knockout cells showed a median ALNEQIARL-to-GLNEEIARV ratio of 5.0%, closely tracking wild-type cells at 4.2%. By contrast, ERAP1-knockout cells reached 78.1%, a 15.6-fold shift or +3.96 log_2_ units relative to same-day SPPL3-knockout acquisitions and +4.22 log_2_ units relative to wild-type, while perturbations including TAP1 knockout and single-replicate TAP2 knockout also shifted the ratio upward. Decomposing the ERAP1-versus-SPPL3 contrast across marginal condition medians revealed minimal change in whole-cell NDC80 protein at 0.90-fold and a modest rise in ALNEQIARL to 1.30-fold, whereas GLNEEIARV fell sharply to 0.14-fold, rebalancing presentation toward the antibody-recognized epitope (Fig. 4g and Supplementary Fig. S17). Targeted precursor and library-fragment chromatograms confirmed coeluting peaks in at least one technical injection per biological replicate at both 5 ppm and 10 ppm tolerances (Supplementary Fig. S18 and Supplementary Note 4). Finally, querying the same NDC80 pair in an independent melanoma A375 immunopeptidomics dataset comparing the lower-activity ERAP1 allotype 10 against allotype 2 showed a concordant shift, with the back-transformed median ratio rising from 2.95% across two allotype 2 units to 10.9% across three allotype 10 units, a 3.7-fold increase or +1.88 log_2_ units (Fig. 4g and Supplementary Fig. S17) [42]. Collectively, UltraProt expands reproducible coverage of unspecifically cleaved HLA-I repertoires and exposes within-protein epitope rebalancing hidden from bulk protein abundance.

### 2.5 UltraProt extends clinical gastric proteome depth to reveal a validated neutrophil-associated tumor signature

We further evaluated UltraProt on a large-scale human gastric proteome cohort encompassing distinct anatomical regions and matched tumor and adjacent tissues [43] (Supplementary Table S10). Because protein abundance in human gastric mucosa spans approximately seven orders of magnitude, abundant proteins such as pepsinogens and mucins are readily detected, whereas profiling low-abundance proteins depends critically on accurately assigning and quantifying weaker peptide signals. On a regional benchmark of 50 LC–MS/MS runs containing 3,035,606 tandem spectra from the cardia, fundus, lesser curvature and greater curvature of five patients, the run-adaptive UltraProt+ workflow identified 109,823 distinct human peptides from 1,236,856 PSMs at a within-run PSM *q*-value threshold of 0.01, a 25.86% increase over Sage at 87,256, the highest-yielding comparator, including 16,235 peptides recovered uniquely by UltraProt+ (Fig. 5a and Supplementary Table S11). UltraProt+ achieved the highest median numbers of accepted PSMs and distinct peptides per run in all four regions (Fig. 5b). Nearly half of this exclusive gain originated from ambiguous spectra containing closely competing candidates. Among the 39,745 PSMs supporting the 16,235 peptides exclusive to UltraProt+, 19,728, or 49.6%, had an alternative target candidate scored higher in native UltraProt search before run-adaptive rescoring prioritized the accepted assignment. Reference-free *de novo* sequencing independently confirmed that these tissue spectra retain rich sequence information. Across shared spectra with valid predictions from both models, UltraProt recovered 41,439 distinct *de novo* peptides matching Sage, a 67.8% gain over Casanovo at 24,697, maintaining this lead in every patient regardless of reference engine (Fig. 5c and Supplementary Table S12). Moreover, 101,122 of the 109,823 UltraProt+ peptides mapped uniquely to a single human protein and 72,377 recurred in at least two patients (Fig. 5d), confirming that deeper coverage retains high protein specificity and cross-patient reproducibility.

**Figure 5.**
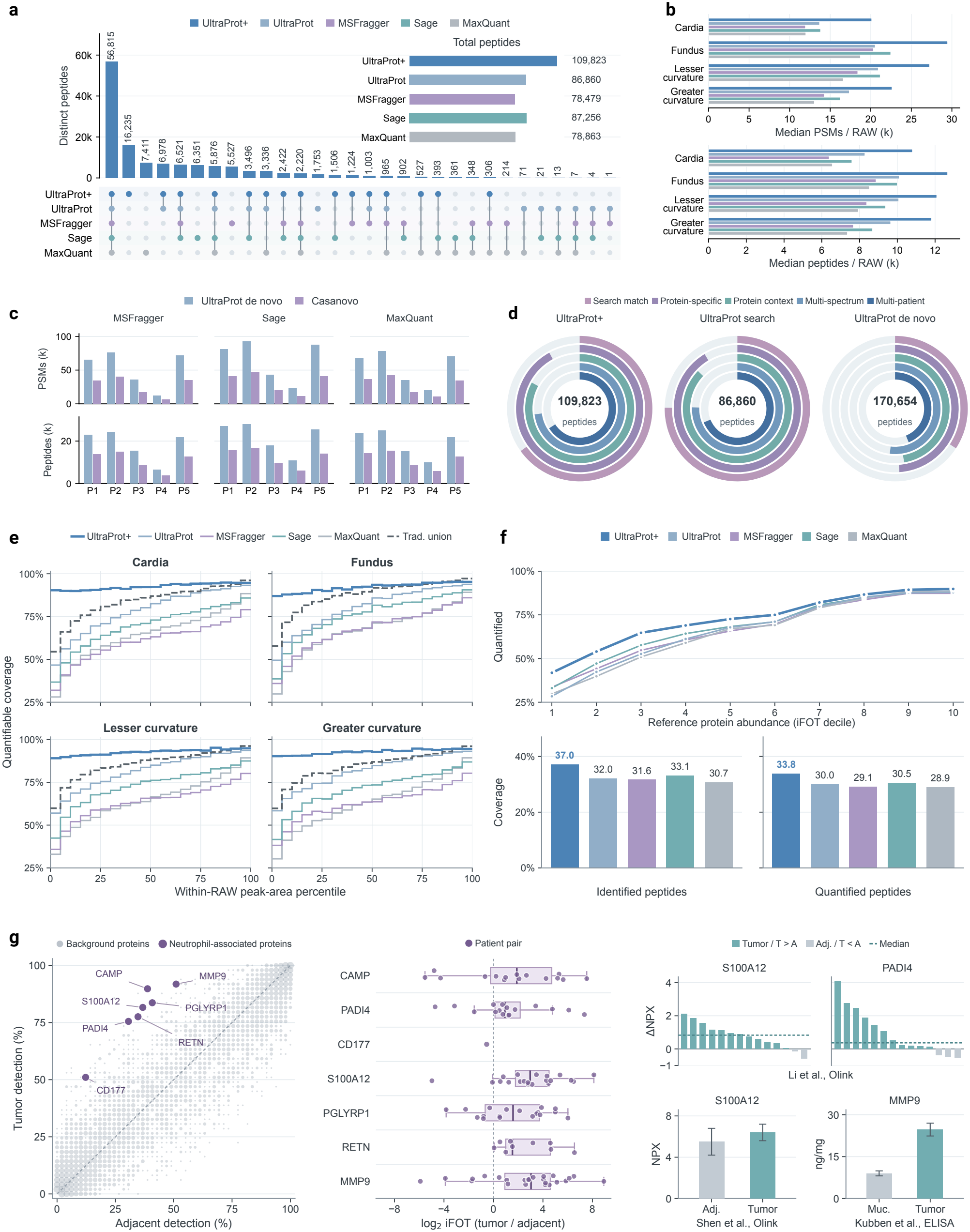
UltraProt deepens low-abundance gastric proteome coverage and reveals an orthogonally validated neutrophil-associated tumor signature. Panels **a–f** use 50 RAW files from five patients. **a**, Totals and 30 non-empty intersections of distinct human peptides across five search workflows (within-run PSM *q ≤* 0.01). **b**, Median accepted PSMs (top) and distinct peptides (bottom) per RAW file across four gastric regions. **c**, Top-1 *de novo* agreement of UltraProt and Casanovo with MSFragger, Sage and MaxQuant on shared spectra, showing matched predictions (top) and distinct peptides (bottom) per patient. **d**, Support fractions for UltraProt+, UltraProt and UltraProt *de novo* (confidence *≥* 0.95) peptides across MSFragger match, unique protein mapping, protein context, multi-spectrum and multi-patient recurrence; centers report distinct peptide totals. **e**, Recovery of OpenMS-quantifiable peptides across within-run MS1 peak-area percentiles relative to the five-workflow union; dashed curve combines MSFragger, Sage and MaxQuant. **f**, Top, fraction of 8,763 reference gene products (ranked by iFOT in 14 additional donors [43]) within each decile quantified with at least two non-overlapping unique peptides. Bottom, mean identified and quantified sequence coverage across 5,573 shared protein groups. **g**, Left, UltraProt+ detection prevalence across 11,415 proteins in 49 paired tumor and adjacent tissues (requiring at least two non-overlapping unique peptide regions; median difference, 0), highlighting seven neutrophil-associated proteins. Middle, paired log_2_ tumor-to-adjacent iFOT ratios in the source study [43] for patients with positive measurements in both tissues (CAMP *n* = 15, PADI4 *n* = 16, CD177 *n* = 1, S100A12 *n* = 20, PGLYRP1 *n* = 18, RETN *n* = 9, MMP9 *n* = 24); boxes show medians and IQR, whiskers 1.5 *×* IQR. Right, independent antibody validation on original scales. Top, ranked within-patient ΔNPX (tumor minus adjacent) from 14-pair tissue Olink assays of S100A12 (*P* = 0.0023, *q* = 0.0046) and PADI4 (*P* = 0.035, *q* = 0.035; exact two-sided Wilcoxon, two-test BH; dashed lines, medians) [45]. Bottom, reported group summaries for tissue Olink S100A12 (100 enrolled pairs, mean *±* s.d., FDR = 6.75 *×* 10*^−^*^6^) [46] and tissue ELISA MMP9 (81 pairs, mean *±* s.e.m., *P ≤* 0.001) [47].

We next tested whether these sequence gains extended into the low-signal regime that commonly constrains tissue proteomics and translated into protein-level depth. Linking accepted MS/MS identifications to MS1 precursor features in OpenMS [44] yielded directly quantifiable peak areas in at least one run for 7,857 of the 16,235 peptides exclusive to UltraProt+, or 48.4%. Stratifying quantifiable peptide–run observations by within-run peak area showed that gains concentrated at the faintest signal intensities. In the lowest signal quartile, UltraProt+ alone recovered 88.4% to 90.7% of the five-workflow union across the four regions, outperforming MSFragger, Sage and MaxQuant combined at 69.5% to 74.5%, while recovery in the highest quartile differed by at most 1.2 percentage points (Fig. 5e). Among 5,573 protein groups quantified by all five workflows, 2,442, or 43.8%, contained sequence regions covered by low-signal UltraProt+ peptides lacking quantitative support from all three conventional search engines combined. At the protein level, we ranked 8,763 reference gene products using normal gastric tissue abundances from 14 non-overlapping donors and required at least two non-overlapping, uniquely mapping quantified peptides per protein. Consistent with peptide-level trends, the largest gain occurred in the lowest abundance decile, where UltraProt+ quantified 367 of 877 gene products, or 41.8%, compared with 295, or 33.6%, for MSFragger, the strongest comparator in this stratum, a 24.4% relative gain of 8.2 percentage points, while the gap in the highest decile was 1.1 percentage points. Across the 5,573 shared protein groups, UltraProt+ also elevated mean sequence coverage to 37.0% using identified peptides and 33.8% using quantified peptides alone, surpassing Sage at 33.1% and 30.5% (Fig. 5f). Recovering weaker competing spectra therefore both pushed additional low-abundance proteins above the two-peptide quantification threshold and expanded coverage of previously quantified proteins.

We then applied UltraProt to the full clinical cohort of 49 gastric cancer patients with matched tumor and adjacent tissues across 586 LC–MS/MS runs and 98 tissues to assess whether deeper coverage reveals reproducible disease-associated signatures. Scaling database search to all 586 runs expanded strict two-region protein detection from 9,542 proteins with native UltraProt to 11,415 with UltraProt+, adding 1,873 proteins or 19.6%, while maintaining a median global tumor-minus-adjacent prevalence difference of zero (Fig. 5g). Consistent with this absence of global tissue bias, tissue-label-blind embeddings of 599,789 sampled spectra from the same 586 runs organized smoothly by precursor charge, *m/z*, RT and fragment-peak count while broadly intermixing acquisition fractions and tumor versus adjacent tissues (Supplementary Fig. S19). Across a curated panel of 46 gastric candidate proteins, UltraProt+ achieved a net gain of 54 protein-specific peptides from 108 additions and 54 losses, including recurrent multi-patient additions in 16 proteins (Supplementary Fig. S20 and Supplementary Table S13). Against this calibrated 11,415-protein background, seven neutrophil-associated proteins, namely CAMP, PADI4, CD177, S100A12, PGLYRP1, RETN and MMP9, occupied the extreme upper tail of tumor enrichment, with detection prevalences 38.8 to 51.0 percentage points higher in tumors than in adjacent tissues, reaching a median gain of 42.9 percentage points at the 99.86th percentile proteome-wide and 99.44th percentile among prevalence-matched proteins (Fig. 5g). This enrichment arose mainly from 20 to 25 tumor-only pairs per protein, including 25 for CAMP and 20 for MMP9 with zero adjacent-only detections, and persisted across one to three non-overlapping peptide regions (Supplementary Fig. S21) as well as across Lauren histological subtypes and major gastric regions (Supplementary Table S13).

To trace how deeper peptide recovery links to specific, biologically interpretable proteins, we first examined matrix metalloproteinase-9 (MMP9) and peptidyl arginine deiminase 4 (PADI4), two signature enzymes supported by newly recovered cohort-wide peptides. For MMP9, an extracellular-matrix remodeling protease, UltraProt+ identified two doubly charged peptides absent from native search (Supplementary Fig. S22a,b). AMRTPR spanning residues 93–98 added six previously uncovered residues with matched *b*- and *y*-ions across all five backbone cleavages, while GDGRLWCATTSNFDSDKK spanning residues 367–384 bridged two adjacent tryptic segments. These identifications extended MMP9 sequence coverage from 63.8% to 64.6% and expanded tumor PSM support from 1,867 to 1,957 across 46 patients. At the two-region threshold, MMP9 was detected in 45 tumors versus 25 adjacent samples and showed higher tumor abundance in 19 of 24 quantifiable source-cohort pairs, an 8.22-fold median elevation. Independently of mass spectrometry, an 81-pair tissue ELISA cohort [47] confirmed a 2.74-fold higher MMP9 concentration in tumors, with mean *±* s.e.m. levels of 24.7 *±* 2.3 versus 9.0 *±* 0.9 ng mg^−1^ total protein at *P ≤* 0.001 (Fig. 5g). We observed a parallel trajectory for PADI4, a calcium-dependent enzyme mediating protein citrullination. UltraProt+ recovered two doubly charged peptides, EFPIKR at residues 378–383 with matched *y*-ions across all five backbone cleavages alongside *b*_2_–*b*_5_ ions and TLREHNSFVER at residues 534–544 extending local coverage across residues 534–536, increasing tumor PSM support from 588 to 626 across 41 patients (Supplementary Fig. S22c,d). At the two-region threshold, PADI4 occurred in 37 tumors versus 15 adjacent tissues and rose in 12 of 16 quantifiable source-cohort pairs with a 1.90-fold median increase. Consistently, in an independent 14-pair tissue Olink cohort [45], PADI4 was elevated in 11 of 14 tumors with a median ΔNPX of +0.37, corresponding to a 1.29-fold rise at *P* = 0.035 and *q* = 0.035 (Fig. 5g). Full fragment-ion assignments and peptide-level records are detailed in Supplementary Note 4.

We next examined orthogonal replication and low-abundance behavior across the remaining panel members, highlighted by S100A12 and CD177. The myeloid calcium-binding protein S100A12, annotated as EN-RAGE in Olink assays, was detected in 40 tumors versus 18 adjacent tissues and rose in 18 of 20 quantifiable source-cohort pairs with a 7.82-fold median elevation. This elevation replicated across two independent paired tissue Olink cohorts (Fig. 5g and Supplementary Table S14). In the 14-pair cohort [45], S100A12 increased in 12 of 14 tumors with a median ΔNPX of +0.83, a 1.78-fold rise at *P* = 0.0023 and *q* = 0.0046, and 10 of these 14 patients showed simultaneous elevation of both S100A12 and PADI4. In a larger cohort of 100 enrolled matched pairs [46], mean *±* s.d. tumor abundance rose to 6.4 *±* 0.8 versus 5.5 *±* 1.3 NPX at FDR = 6.75 *×* 10^−6^. Across the full seven-protein signature, six members exhibited median tumor-to-adjacent ratios above one in the source cohort (Fig. 5g), and concordant tumor enrichment generalized across two independent mass-spectrometry gastric cancer cohorts spanning 194 and 84 paired patients [48, 49], including a positive panel median in 169 of 194 pairs in Shi et al. (Supplementary Fig. S23 and Supplementary Table S14). By contrast, the neutrophil surface glycoprotein CD177 appeared in 25 tumors versus 6 adjacent tissues, with 22 tumor-only pairs, yet remained quantifiable across matched tissues in only one patient each in the source cohort and the 84-pair Ge et al. cohort, which showed 42 tumor-only detections (Supplementary Fig. S23d). This contrast illustrates how deep peptide-level detection captures asymmetric low-abundance differences missed by complete-pair ratio analysis alone. Overall, operating directly on complex clinical tissue spectra, UltraProt turns stronger recovery of weak, competing signals into residue-level peptide evidence and orthogonally validated biological signatures.

## 3 Discussion

Proteomic studies span diverse organisms, tissues and disease states, yet their measurements draw upon a shared physical mapping between peptide sequences and tandem mass spectra. Following the rise of foundation models across molecular biology, we developed UltraProt, a 266-million-parameter multimodal model pretrained on 136 million annotated peptide–spectrum matches, to place spectra and sequences in a unified representation space. Because peptide sequence serves as a common molecular reference across experiments, the pretrained backbone extends historical repositories beyond direct comparison with previously cataloged spectra. From a single architecture, UltraProt supports database search, mass-constrained *de novo* sequencing and unsupervised spectral clustering, while fine-tuning its peptide encoder predicts fragment-ion intensities, retention times and collision cross sections. Sequence–measurement relationships learned across heterogeneous studies thus provide a transferable empirical foundation for interpreting new samples and anticipating how candidate peptides behave experimentally.

Our evaluations across open benchmarks and complex biological cohorts show that unified spectral modeling matters both before and during sequence assignment. Much as learned spectral similarities capture structural relationships among small molecules in metabolomics [22, 50, 51], UltraProt embeddings group repeated observations of the same peptide and charge state at low error despite scan-to-scan intensity fluctuations. Once a recurring signal is recognized, however, resolving closely competing candidates governs practical sensitivity. In gastric tissue, nearly half of the spectrum matches supporting peptides unique to UltraProt+ already had a higher-scoring target competitor in native search, demonstrating that gains come from more accurate adjudication among plausible sequences. By pairing the frozen backbone with UltraProt+, which fits a run-specific rescoring classifier from consensus between native search and teacher-forced decoder scoring without target or decoy labels, candidate ranking adapts directly to acquisition- and sample-specific variation. In real-world cohorts, this improved adjudication reshapes biological interpretation beyond raising peptide counts. Across HAP1 antigen-processing knockouts with nearly identical total repertoire sizes, it uncovers extensive within-protein ligand remodeling beneath stable source-protein abundance, illustrated by sharp ratio shifts between two equal-length NDC80 peptides differentially recognized by a T-cell receptor-mimic antibody, with concordant shifts across ERAP1 loss in HAP1 cells and reconstituted ERAP1 allotypes in melanoma cells. In paired gastric cancer tissues, stronger recovery in the lowest signal quartile expands detection of asymmetric low-abundance signals such as CD177, which rarely reach complete-pair quantification, alongside signature proteins such as MMP9, PADI4 and S100A12 replicated across independent antibody and mass-spectrometry cohorts.

Looking forward, several directions will address current boundaries and extend the reach of large-scale spectral pretraining. Because our current model targets data-dependent acquisition and canonical reference proteomes with standard modifications, where leucine and isoleucine remain indistinguishable under routine fragmentation, expanding unified pretraining to larger, minimally annotated archives, data-independent acquisition, comprehensive post-translational modifications and non-canonical translation products represents a priority. Practically, pooling consensus across matched runs can stabilize UltraProt+ adaptation in ultra-low-input or single-cell acquisitions where individual runs carry sparse spectra, whereas batched inference and model distillation can bring full rescoring latency closer to rapid native search. Prospective experiments will also be needed to establish the functional consequences of NDC80 epitope rebalancing and the neutrophil-associated gastric signature. Finally, much like community archives in proteomics and natural-product research [5, 52], a peptide validated today motivates revisiting spectra acquired years earlier for unrelated questions. Accumulating repeated measurements of shared peptides across instruments and dissociation regimes and interfacing transferable spectral embeddings with protein-structure predictors and multimodal biological models will progressively turn public mass-spectrometry repositories into a cumulative engine for illuminating proteomic dark matter across living systems.

## Acknowledgments

This work was supported by the National Natural Science Foundation of China (grant nos. 62606430 and 623B2086), TeleAI of China Telecom, the CCF-GHFund (grant no. OF 2026005), the CIPS-SMP-Zhipu Large Model Fund, Ant Group and the Shanghai AI Laboratory. We also thank the proteomics community for maintaining the public spectral repositories used in this study.

## Author contributions

P.L., T.L., Yi.L., Z.W. and J.X. conceived the study. P.L., T.L., Yi.L. and Z.W. designed the methodology, assembled the pretraining corpus, implemented and pretrained UltraProt and developed the UltraProt+ rescoring workflow. P.L., T.L., Yi.L. and Z.W. designed and performed the cross-species, property-prediction, spectral-clustering, immunopeptidomics and clinical gastric proteomics analyses. C.X., Y.Z., J.Z., S.C., L.Z., Y.D., B.H., Z.Y. and Yu.L. contributed to data curation, computational evaluation, biological interpretation and figure preparation. P.L. and T.L. drafted the manuscript with revisions from Yi.L., Z.W., C.C. and J.X. F.H., S.Z.L., C.C. and J.X. supervised the project and acquired funding. All authors discussed the results and reviewed and approved the final manuscript.

## 4 Methods

### 4.1 Data resources and training supervision

The pretraining corpus contains 136,151,040 annotated PSMs from five collections comprising MassIVE-KB, the human liver proteome dataset IPX0000937001 and three ProteomeTools collections (PXD004732, PXD010595 and PXD021013) [5, 6, 23]. Together, these collections contain 2,134,713 distinct peptide backbones after removal of modification annotations (1,718,904 observed at least twice). Each PSM links a peptide sequence to measured fragment masses and intensities, precursor information and acquisition metadata. Spectrum–sequence correspondence, ordered residue sequences and peak annotations provide supervision for representation alignment, autoregressive reconstruction and peak-level fragment annotation, respectively. The archived peak annotations encode *b* and *y* ions at charges 1^+^–3^+^ and their water- and ammonia-loss channels. Cross-source spectral reproducibility (Fig. 1b, bottom) compares human liver tissue spectra against measured synthetic ProteomeTools spectra across 81,821 charge-matched precursors (69,785 distinct sequences) and matched different-peptide controls drawn from the same synthetic project and acquisition protocol with identical precursor charge and matched *m/z* and peptide length.

Fragment-intensity fine-tuning uses 112,409,885 records retained after quality filtering of the same five collections, with 106,784,302 assigned to training and 5,625,583 to the validation pool. Filtering removes non-HCD records, records with no nonzero valid target intensities after fragment matching and records with inconsistent precursor and peptide masses. Each retained example pairs a peptide sequence and acquisition metadata with measured intensities for *b* and *y* ions without neutral loss, indexed by cleavage position and fragment charge.

RT fine-tuning uses ProteomeTools PXD004732 and PXD010595, with measured elution times converted to indexed RT (iRT) following the Prosit procedure [16]. CCS fine-tuning uses trypsin- and Lys-C-derived HeLa peptides from the TIMS–PASEF dataset PXD019086, with a measured cross section for each peptide and precursor charge [18, 24]. Source composition, label preparation and filtering criteria are detailed in Supplementary Note 1.

### 4.2 Input representation and model architecture

UltraProt comprises a spectral encoder, a peptide encoder and an autoregressive peptide decoder (Fig. 1c). Each component has 12 transformer layers with a hidden width of 768, 12 attention heads and a feed-forward width of 3,072 [53]. The two encoders map spectra and peptide sequences into representations for database search, while the decoder generates peptide sequences conditioned on spectral representations. Spectral embeddings also support clustering, and the pretrained peptide encoder initializes the property-prediction models (Fig. 1d).

Spectrum preprocessing retains peaks between 50 and 2,500 *m/z*, removes peaks within 2 *m/z* units of the precursor *m/z* and excludes peaks below 1% of the maximum intensity. The highest-intensity eligible peaks are retained, up to 100 during training and 200 during inference. Retained peaks are sorted by *m/z*, and intensities are normalized to unit Euclidean norm. Each peak is represented by the sum of a sinusoidal *m/z* encoding and a linear intensity projection. A precursor token formed from precursor *m/z* and charge encodings precedes the peak tokens. The spectral encoder applies self-attention to these tokens, with padded positions masked.

Peptide sequences are represented by residue and modification tokens followed by an end-of-sequence token. Tokenization maps isoleucine to leucine. The peptide encoder prepends a classification token and applies bidirectional attention. The decoder applies causal self-attention and cross-attention to spectral representations. The peptide encoder and decoder share residue embeddings and the query, key and value projections of corresponding self-attention layers.

Separate projection networks map the spectral precursor representation and peptide classification representation to 512-dimensional embeddings. Each network consists of two linear layers separated by a rectified linear activation, followed by batch normalization and unit-norm scaling. The dot product of the resulting embeddings defines the native database search score. Component specifications are provided in Supplementary Note 2.

### 4.3 Joint pretraining

UltraProt is pretrained jointly through spectrum–sequence alignment, autoregressive sequence reconstruction and peak-level fragment annotation. The total objective is

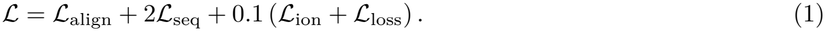

Here *L*_align_ and *L*_seq_ are the alignment and sequence-reconstruction losses, and *L*_ion_ and *L*_loss_ supervise ion annotations and neutral-loss classes.

Spectrum–sequence alignment uses a first-in-first-out queue of embeddings generated by an exponential-moving-average model [54]. The current batch enters the queue before the loss is computed. All queue entries with the same tokenized peptide sequence as a query are treated as positives. For a batch of *B* spectrum–peptide pairs, we use a bidirectional variant of the InfoNCE loss [55],

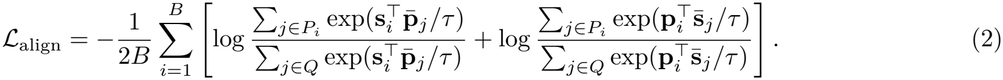

Here **s***_i_* and **p***_i_* are normalized spectrum and peptide embeddings, barred vectors are generated by the moving-average model, *Q* indexes the queue and *P_i_* contains its sequence-matched entries. The queue holds 131,072 entries, with temperature *τ* = 0.07 and moving-average decay 0.999.

Sequence reconstruction uses teacher forcing. Given the preceding peptide tokens and spectrum *S_i_*, the decoder predicts the next token with cross-entropy loss (label smoothing 0.01),

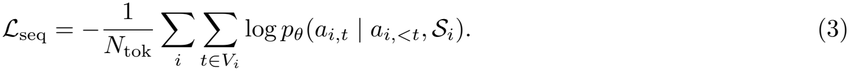

*V_i_* contains valid target-token positions, and *N*_tok_ is their total count. A decoder-start token precedes the sequence, and padding positions do not contribute to the loss.

During pretraining, two auxiliary heads predict fragment annotations from encoded peaks using the labels stored with each spectrum. For peak *k* in spectrum *i*, **h***_i,k_* denotes its representation and *u_i,k_* its signed ion-annotation index. Positive and negative indices identify annotated *b* and *y* ions, respectively, and zero denotes an unmatched peak. The ion-annotation head predicts *û_i,k_* = *f*_ion_(**h***_i,k_*) and minimizes

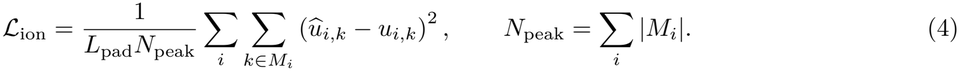

Here *M_i_* contains the valid, non-padding peak positions and *L*_pad_ is the padded peptide-token length. The neutral-loss head produces class probabilities *π_i,k,c_* = [softmax(*f*_loss_(**h***_i,k_*))]*_c_* and minimizes

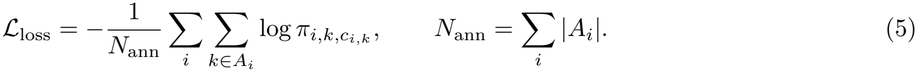

The set *A_i_* contains peak positions with available neutral-loss labels, and *c_i,k_* is the annotated class. Labels distinguish water loss, ammonia loss and a remaining class comprising matched ions without neutral loss and unmatched peaks. Padding and unavailable labels are excluded from the classification loss.

PSM records are split into training and validation sets at a 90%/10% ratio. Joint pretraining uses AdamW with linear warm-up, cosine learning-rate decay and gradient-norm clipping [56]. Training runs for five epochs on eight NVIDIA H100 GPUs with bfloat16 mixed precision and a per-device batch size of 512, yielding a global batch size of 4,096. The checkpoint with the lowest validation value of the joint objective is selected. Optimizer parameters and auxiliary-head specifications are given in Supplementary Note 2.

### 4.4 Run-specific peptide rescoring with UltraProt+

For each database candidate, UltraProt+ combines four model-derived quantities with five measures of spectrum–peptide agreement (Fig. 1e). The first four are the native search score, the mean log probability assigned to the supplied sequence by the decoder under teacher forcing (including the end-of-sequence token), the cosine similarity between predicted and measured fragment intensities and the absolute difference between predicted and measured RT after within-run calibration. The other five are fragment coverage, explained intensity, the number of matched ions, precursor mass error and fragment mass error. RT calibration uses a robust affine fit to candidates ranked uniquely first by both the search and sequence scores. Within each RAW file, the nine features are transformed and scaled across candidates and paired with nine missing-value indicators. The neural predictors remain fixed.

For a spectrum *s*, let *R_si_* and *T_si_* be the search and sequence scores for candidate *i*. Among candidates with finite values for both scores, a spectrum contributes training examples if the same candidate *i_s_*^∗^ ranks uniquely first by both criteria and at least one alternative ranks below it by both. The common winner receives a positive pseudo-label. Each candidate in

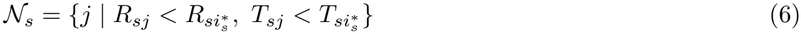

receives a negative pseudo-label. A CatBoost binary classifier is fitted independently within each RAW file to all such examples with equal weight, using 200 trees of depth 3, a learning rate of 0.05 and L2 leaf regularization of 3 [25]. After balanced candidate export, target and decoy identities are withheld until scoring finishes.

The fitted classifier assigns a raw margin *m_si_* to every candidate, including candidates from spectra that supplied no training examples. For the full candidate set *C_s_*, the final score is

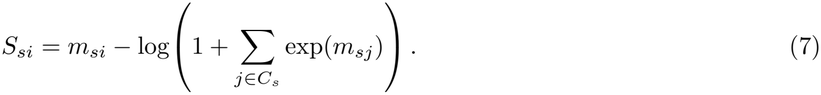

The constant represents a null alternative with logit zero. The log-normalizer is shared within a spectrum, preserving its margin-based candidate ordering. Across spectra, it adjusts the score according to the number and strength of competing candidates. The highest-scoring candidate per spectrum enters target–decoy competition for confidence estimation. Feature definitions, calibration details and the scoring algorithm are provided in Supplementary Note 3.

### 4.5 *De novo* peptide sequencing

The spectral encoder represents the input spectrum *S*, and the autoregressive decoder predicts each successive residue using the sequence prefix and the encoded spectrum. For a decoded sequence **a** = (*a*_1_*, …, a_L_*), the length-normalized score and sequence confidence are

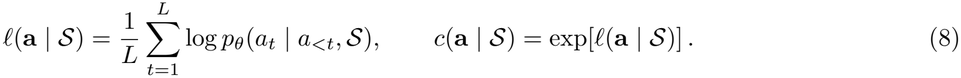

The end-of-sequence token contributes to *L* and the score when generated. The decoder-start and padding tokens are excluded. At each step, beam search retains the *K* unfinished prefixes with the highest cumulative log probabilities. Completed sequences are ranked by *ℓ*. Decoding is limited to 50 tokens including the start token. For mass-constrained decoding, a residue extension is masked if its cumulative residue mass would exceed *M* + 0.5 Da, where *M* = *zm − zm*_H⁺_ *− m*_H₂O_ for precursor *m/z* = *m* and charge *z*. The end-of-sequence token remains admissible at every step.

We evaluated peptide sequencing on the DeepNovo version of the nine-species benchmark and on the multi-enzyme IgG1 antibody dataset MSV000079801 [26, 27]. The nine-species top-five comparison included DeepNovo, Casanovo, InstaNovo, PrimeNovo, XuanjiNovo and UltraProt [11–14]. UltraProt and XuanjiNovo-130M were run with a beam width of five. The top-20 ranking analysis used separate candidate lists from Casanovo, PrimeNovo and UltraProt, with a beam width of 20 for UltraProt. IgG1 multi-enzyme sequencing used a beam width of five for UltraProt across the six proteolytic digests. For *N* reference spectra, top-*k* peptide recall is the fraction with a matching sequence among the first *k* reported candidates. Recall–coverage curves apply this definition to spectra retained by confidence. Reciprocal rank is 1*/r* for the first matching candidate at rank *r* and zero if no match is found. Mean reciprocal rank is calculated within each species and then averaged equally across species. Amino-acid recall is the number of matched residues divided by the reference peptide length. The confidence–length analysis summarizes this quantity for first-ranked predictions, and the IgG1 analysis compares sequence recovery across proteases. Residue-mass matching and enzyme-specific aggregation are described in Supplementary Note 4.

### 4.6 Database search

Candidate peptides are generated from the protein database according to the specified digestion rules. Their unit-normalized embeddings are precomputed and indexed by residue-sum mass. Each query spectrum is encoded once, and peptides within the precursor-mass tolerance are ranked by their embedding similarity

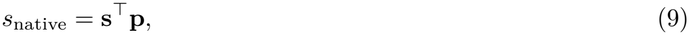

where **s** and **p** are the unit-normalized spectrum and peptide embeddings.

The four-species benchmark comprises 97 RAW files from human, *E. coli*, *C. elegans* and *A. thaliana*, following Yu and Li [9]. The search databases are UniProtKB release 2026_03 reference proteomes with isoforms, shared contaminants and reversed-sequence decoys [57]. We compared UltraProt and UltraProt+ with DeepSearch, MaxQuant/Andromeda, MSFragger, MS-GF+ and DDA-BERT rescoring of Sage candidates [7–10, 28–30].

Target–decoy competition retains the highest-scoring candidate per spectrum. Given *T* target and *D* decoy winners above a score threshold, the estimated FDR is min(1, (*D* + 1)*/T*) for *T >* 0 and one for *T* = 0. Reverse cumulative minima give PSM *q*-values. For the four-species benchmark, RAW files are pooled within each species. Peptide counts deduplicate accepted PSMs by unmodified sequence with I/L equivalence. Independent peptide-level *q*-values use the best spectrum-winning PSM for each peptide before PSM filtering.

Runtimes were measured on one human RAW file containing 49,273 eligible MS/MS spectra. UltraProt timing covers spectral encoding and search. UltraProt+ also includes evidence computation and within-RAW adaptation. The Sage and DDA-BERT workflow took 8.53 min in total across candidate search, input conversion and rescoring. Shared index construction and common RAW-to-MGF conversion are excluded. MaxQuant reads RAW directly and includes its native preprocessing and downstream analysis. Search parameters and stage timings are given in Supplementary Note 4.

### 4.7 Fragment-intensity prediction

The fragment-intensity model is initialized from the pretrained peptide encoder and fine-tuned with a task-specific prediction head. Its four metadata tokens encode precursor *m/z*, charge, activation type and normalized collision energy. Continuous metadata use sinusoidal encodings, and categorical metadata use learned embeddings. Attention pooling aggregates the encoded peptide positions, excluding metadata and padding. A residual head with a sigmoid output has 882 coordinates indexed by cleavage position, ion series, fragment charge and neutral-loss channel. Training supervises *b* and *y* ions without neutral loss, from charge 1^+^ up to the smaller of 3^+^ and the precursor charge.

For each example *i*, the same mask selects eligible ion coordinates from the predicted and measured intensities. Fragment-intensity training minimizes the normalized angular loss

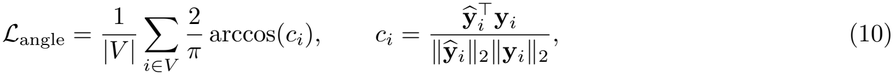

where **ŷ***_i_* and **y***_i_* contain the predicted and measured intensities on the selected coordinates. Eligible ions with no matched peak have measured intensity zero. *V* contains examples with a nonzero measured vector. A zero prediction for such a vector receives *c_i_* = 0.

The peptide encoder and prediction components are updated jointly using AdamW, with learning rates of 2 *×* 10^−5^ and 2 *×* 10^−4^, respectively. Fine-tuning uses bfloat16 mixed precision on two GPUs, with a per-device batch size of 2,048 and a global batch size of 4,096. Prediction-head architecture and optimization settings are provided in Supplementary Note 2.

Fragment-intensity prediction is evaluated against Prosit and AlphaPeptDeep on seven measured-spectrum collections comprising HeLa, yeast, *C. elegans*, plasma, mouse, human and human cerebrospinal fluid samples. All methods use the same peptide sequences, modifications, precursor charges and measured acquisition conditions. Predicted and observed intensities are compared on the complete set of eligible *b/y*-ion coordinates without neutral loss at fragment charges 1^+^ and 2^+^, with dataset-specific peak-matching tolerances. Performance is summarized by cosine similarity *c* and spectral-angle similarity, 1 *−* 2 arccos(*c*)*/π*, using identical evaluation records and ion masks across methods. Dataset composition, ion matching and cerebrospinal fluid example processing are described in Supplementary Note 4.

### 4.8 RT and CCS prediction

RT and CCS models are initialized from the pretrained peptide encoder and use task-specific attention pooling and scalar-regression heads. RT pooling aggregates sequence features, including the classification-token representation. CCS pooling additionally incorporates a learned precursor-charge embedding. The two models are fine-tuned separately against standardized experimental targets using mean squared error,

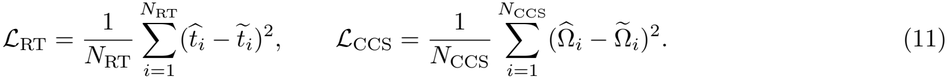

Here *t̃_i_* and Ω̃*_i_* denote standardized RT and CCS measurements, *t̂_i_* and Ω̂*_i_* are the corresponding predictions, and *N*_RT_ and *N*_CCS_ are the numbers of training examples contributing to each loss. Predictions are transformed back to the original target scales, with CCS expressed in Å^2^.

Both tasks update the encoder and prediction components jointly using AdamW, with learning rates of 2 *×* 10^−5^ and 2 *×* 10^−4^, respectively. Each task uses two GPUs with bfloat16 mixed precision, a per-device batch size of 512 and a global batch size of 1,024. Prediction-head architectures, target standardization and optimization schedules are specified in Supplementary Note 2.

RT is evaluated against Prosit and AlphaPeptDeep on the ProteomeTools Prosit holdout set (PXD004732 and PXD010595) and on PXD028248. Within each dataset, an affine transformation maps each method’s predictions onto the reference RT scale [16, 31]. All methods use the same calibration anchors, whose peptide sequences are excluded from evaluation. CCS is evaluated against AlphaPeptDeep and IM2Deep on ProteomeTools synthetic peptides from PXD019086 and on the TWIMS dataset PXD028735 [18, 19, 24]. CCS predictions are compared directly with measured values in Å^2^. For residuals *e_i_* = *ŷ_i_ − y_i_*, we report the MAE, RMSE and 90th percentile of absolute error,

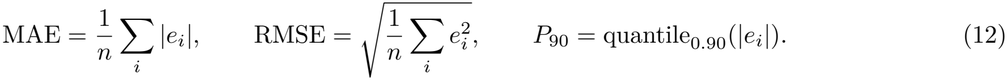

Prediction–measurement association is assessed by Pearson correlation.

### 4.9 Spectral clustering

We cluster spectra using the 512-dimensional, unit-normalized spectral embeddings used for database search. Average-linkage hierarchical clustering defines the distance between two clusters as the mean Euclidean distance between their members. Cutting the hierarchy at different distance thresholds yields a series of clustering solutions.

We evaluate UltraProt, GLEAMS, Falcon, MaRaCluster and Spectra-cluster on 410,366 annotated HeLa spectra from PXD006109 [15, 32–35]. Reference labels combine the peptide sequence (treating I/L as equivalent) with precursor charge. Coverage is the fraction of spectra entering a method’s clustering procedure that receive a non-noise assignment. To estimate error, we consider clusters of at least five spectra and count assignments that disagree with the majority reference label in their cluster. Completeness measures how consistently spectra with the same reference label are grouped together. At error ceilings of 1% and 5%, we select the observed solution with the highest coverage and report its completeness. Supplementary Note 4 gives the metric definitions, tie-breaking rule and treatment of noise.

### 4.10 HAP1 immunopeptidome analyses

We analyzed 61 DDA runs of HLA-I eluates from WT HAP1 cells and 11 single-gene knockouts affecting antigen processing and presentation in PXD056426 [36]. Technical injections were assigned to 44 biological replicates using the source study’s annotations. The four search workflows shown in Fig. 4b, UltraProt, UltraProt+, MSFragger with Mokapot [20] and Sage, used the same canonical Swiss-Prot database, unspecific digestion and a peptide-length range of 8–14 residues. We estimated PSM *q*-values independently within each RAW file and counted distinct human peptide sequences after merging I/L. For Fig. 4c, we compared the top prediction from UltraProt and immunopeptide-fine-tuned Casanovo against Sage and MSFragger separately, using spectra with both predictions and a reference assignment passing a within-run PSM *q* threshold of 1%, 3% or 5%. We counted I/L-equivalent agreements as PSMs and as distinct peptide sequences.

We characterized peptide identifications by predicted HLA binding and presentation, prior experimental observations and recurrence across biological replicates. MHCflurry 2.2.1 predicted affinity and presentation for HLA-A*02:01, HLA-B*40:01 and HLA-C*03:04 [38]. For method-exclusive comparisons, we took both percentile ranks from the allele with the highest predicted presentation score. External MS evidence required an exact sequence match to a human HLA-I elution record in the HLA Ligand Atlas [37]. We assessed recurrence after combining technical injections within each biological replicate. We defined the exclusive peptide sets for UltraProt and UltraProt+ separately against MSFragger and Sage and summarized support for peptides added, retained or lost relative to native UltraProt and for exclusive search-supported *de novo* predictions.

We modeled selected peptide–HLA complexes using PMGen with AlphaFold parameter sets [39, 40]. We evaluated model confidence with peptide pLDDT and agreement with peptide-backbone RMSD after alignment of the HLA chains. Representative complexes underwent AMBER relaxation and were rendered in PyMOL to display peptide placement and local peptide–HLA contacts [58].

For the repertoire overlap comparison between ERAP1- and SPPL3-knockout cells (Supplementary Fig. S15a), we pooled distinct human UltraProt+ DDA identifications passing within-run PSM *q ≤* 0.01 by condition, merging I/L. For whole-cell proteome measurements from the source study, we defined protein detection within a condition as a positive MaxLFQ label-free intensity in at least two biological replicates. We counted shared and condition-specific detections for HLA-I ligands and whole-cell proteins separately.

To compare relative ligand abundance (Fig. 4f), we used published DIA measurements from three biological replicates per knockout [36]. Each pair comprises two non-overlapping ligands that map uniquely to the same source protein. Each ligand passed peptide-level *q ≤* 0.01 and occurred in at least three DDA biological replicates. To benchmark DDA sequence-support depth across the 382 distinct ligands comprising the 450 complete pairs, we tabulated per-workflow accepted PSMs, per-ligand biological-replicate counts, pair retention at the three-replicate threshold and direct detection of both pair members in both ERAP1- and SPPL3-knockout DDA runs across all 61 files at within-run PSM *q ≤* 0.01 after stripping variable modifications and merging I/L (Supplementary Fig. S15b–d and Supplementary Table S9). DIA quantification used unmodified doubly charged precursors passing run-level and global *q ≤* 0.01, with positive raw and normalized signals for both ligands in a common technical run in each of the six biological replicates. Within each technical run, we designated the ligand earlier in the protein sequence as upstream and calculated the relative signal

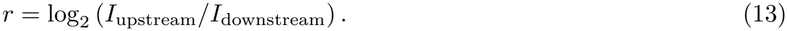

We took the median of the technical-run ratios within each biological replicate, then subtracted the SPPL3-knockout median from the ERAP1-knockout median. We summarized the absolute normalized changes for all 450 pairs, for pairs with the same predicted HLA allele and for pairs with both the same predicted allele and the same length. For the protein-level curves, we took the median absolute pairwise change within each of the 147 source proteins, separately for raw and normalized DIA quantities.

For the separate comparison of individual ligand and source-protein abundance, we summarized positive normalized DIA signal for each of the 382 distinct ligands across technical runs within each biological replicate on the log_2_ scale, then took the median across the three replicates in each condition. Whole-cell abundance used the log_2_ of the median positive MaxLFQ intensity within each condition for the 111 source proteins with at least two positive biological replicates in both conditions. DIA and whole-cell proteomics were summarized by condition from their respective samples.

For the NDC80 case study (Fig. 4g), we analyzed ALNEQIARL (residues 274–282) and GLNEEIARV (residues 330–338 of UniProt O14777), selected for their published differential recognition by a T-cell receptor-mimic antibody in peptide-pulsed T2 cells [41]. Normalized biological-replicate log_2_(ALNEQIARL*/*GLNEEIARV) ratios were evaluated across all 11 quantified HAP1 backgrounds relative to the WT median (4.19%, excluding B2M KO owing to non-detection), with primary focus on same-day ERAP1- and SPPL3-knockout acquisitions (2020-12-11). Marginal single-ligand DIA signals and whole-cell NDC80 MaxLFQ intensities were normalized to their respective SPPL3-knockout condition medians. Raw precursor and library-fragment ion chromatograms were extracted at 5 ppm and 10 ppm mass tolerances across all six biological replicates for peak-shape inspection. We also evaluated the identical NDC80 peptide pair in published A375 immunopeptidomics data comparing reconstituted ERAP1 allotypes 10 and 2, using within-run ratios summarized by biological unit without imputation [42]. Search parameters, support definitions and quantitative checks are detailed in Supplementary Note 4 and Supplementary Tables S8 and S9.

### 4.11 Regional and paired gastric proteome analyses

We used 1,066 RAW files from the gastric proteome dataset PXD011821 [43]. The regional comparison used 50 RAW files containing 3,035,606 MS/MS spectra from five patients across the cardia, fundus, lesser curvature and greater curvature. We compared UltraProt, UltraProt+, MSFragger with Mokapot, Sage and MaxQuant using harmonized search settings and within-run PSM *q ≤* 0.01. Regional summaries report median counts of accepted human PSMs and distinct peptides per RAW file. For the *de novo* comparison, we compared the top predictions from UltraProt and Casanovo on spectra with valid predictions from both models, using MSFragger, Sage and MaxQuant separately as references and counting I/L-equivalent agreements by patient.

We quantified MS1 precursor features with OpenMS (pyOpenMS 3.5.0) [44], using the accepted MS/MS identifications from the five workflows to guide feature extraction separately within each RAW file. A workflow received a peak area only when OpenMS linked a fitted feature with a positive, finite area to a PSM accepted by that workflow in the same file. We retained the largest eligible peak area per unmodified, I/L-equivalent sequence, workflow and RAW file. For the signal-dependent recovery curves, we ranked the union of quantifiable peptides from all five workflows separately in each RAW file, using the largest available area per sequence. We grouped these ranks into 20 bins of five percentile points. Within each region and bin, we divided the number of peptide–RAW observations quantified by each workflow, or by the union of MSFragger, Sage and MaxQuant, by the same five-workflow union count.

For the protein-abundance analysis, we ranked 8,763 reference gene products into deciles using published intensity-based fraction-of-total protein abundances (iFOT) from 14 non-overlapping donors in the same four regions [43]. We computed the median positive iFOT within each donor and then the median across donors, requiring positive values in at least two donors. In the pooled 50-RAW subset, a workflow quantified a reference gene product when at least one unambiguously assigned protein sequence group had at least two non-overlapping, uniquely localizing peptides with OpenMS peak areas. We calculated sequence coverage as the fraction of residues spanned by the union of mapped peptides, once with all accepted peptides and once with quantified peptides alone. The comparison of mean coverage used the same 5,573 protein sequence groups meeting the quantification criterion in all five workflows.

In the paired analysis of 49 gastric cancer patients, we pooled UltraProt+ identifications across technical fractions separately for each of the 98 tissues (586 mapped RAW files; 49 tumors and 49 matched adjacent non-tumor tissues). To examine global spectral organization across the same runs, we projected 599,789 sampled spectra using tissue-label-blind UltraProt embeddings (Supplementary Fig. S19). The remaining mapped files in PXD011821 comprised 421 regional normal mucosa runs (72 tissues, including the 50-RAW benchmark), whereas 59 public runs with unresolved sample annotations were excluded from both cohort analyses (Supplementary Table S10). We required at least two distinct peptides mapping uniquely to separate, non-overlapping regions of a protein for detection in a tissue and evaluated tumor and adjacent-tissue prevalence across all 11,415 proteins detected by UltraProt+ in at least one tissue (9,542 for native UltraProt). For the seven neutrophil-associated proteins, we recorded per-patient detection states across thresholds of one to three regions and across Lauren histological subtypes and gastric anatomical sites, calculated paired log_2_ tumor-to-adjacent iFOT ratios using positive measurements in both tissues from the source study [43] and compared the seven-protein panel against two independent mass-spectrometry gastric cancer cohorts [48, 49]. For orthogonal non-mass-spectrometry validation, we analyzed three independent paired gastric tissue antibody cohorts (Supplementary Table S14), comprising patient-level tissue Olink normalized protein expression (NPX) measurements for S100A12 and PADI4 across 14 pairs [45] (exact two-sided Wilcoxon signed-rank tests with two-test Benjamini–Hochberg adjustment), published group summaries for S100A12 (EN-RAGE) measured by tissue Olink across 100 enrolled matched pairs [46] (mean *±* s.d. and reported FDR) and published group summaries for MMP9 measured by tissue ELISA across 81 paired tumor and control mucosa samples [47] (mean *±* s.e.m. and reported *P* value). Search parameters and cohort details are provided in Supplementary Note 4.

### 4.12 Statistics and reproducibility

All analyses reanalyzed previously published, publicly available cohorts with no new human participants, clinical specimens or animal experiments; no statistical method was used to predetermine sample size, and analyses were not randomized or blinded. PSM and peptide-level *q*-values were estimated via target–decoy competition using min(1, (*D* + 1)*/T*) with reverse cumulative minima. Within-run UltraProt+ CatBoost fitting is deterministic (fixed random seed 17, two CPU threads and no early stopping). Paired quantitative ratios were evaluated on positive observations without imputation. Exact two-sided McNemar binomial tests with seven-protein Benjamini–Hochberg adjustment assessed discordant paired detection in gastric cancer, and exact two-sided Wilcoxon signed-rank tests with two-test Benjamini–Hochberg adjustment assessed paired ΔNPX in the 14-pair Olink cohort [45]. Pre-specified exclusions comprised 59 PXD011821 runs lacking resolvable sample annotations, 73 IgG1 heavy-chain spectra carrying N-terminal ammonia-loss annotations across the five shared proteases and the B2M-knockout background in NDC80 ratio comparisons owing to non-detection.

## Data availability

The pretraining resources are MassIVE-KB v.2, IPX0000937001 and ProteomeTools PXD004732, PXD010595 and PXD021013. RT fine-tuning uses PXD004732 and PXD010595, and CCS fine-tuning uses PXD019086. Fragment-intensity fine-tuning uses the five-source collection described in Supplementary Note 1.

The nine-species and IgG1 benchmarks are available as MSV000081382 and MSV000079801, respectively. The four-species datasets are PXD000498, PXD001364, PXD001468 and PXD012708, corresponding to *E. coli*, *C. elegans*, human and *A. thaliana*, respectively. Additional resources are PXD028248 for RT evaluation, PXD028735 for TWIMS CCS evaluation and PXD006109 for HeLa spectral clustering. The measured-spectrum prediction comparison includes HeLa and plasma (PXD006109), yeast (PXD003868 via MSV000090982), *C. elegans* (PXD013233), mouse (PXD039667), human (PXD040913) and human cerebrospinal fluid (PXD030728).

Biological applications use PXD056426 (HAP1 immunopeptidomes) and PXD011821 (gastric proteomes), alongside reference protein sequences from UniProtKB proteomes UP000000625 (*E. coli*), UP000001940 (*C. elegans*), UP000005640 (human) and UP000006548 (*A. thaliana*). External immunopeptidomics resources comprise the HLA Ligand Atlas [37], IEDB [59] and the A375 ERAP1-allotype dataset [42]. External gastric validation datasets comprise paired mass-spectrometry matrices from Shi et al. [48] and Ge et al. [49], patient-level paired tissue Olink profiles from Li et al. [45] and published antibody summary statistics from Shen et al. [46] and Kubben et al. [47]. Supplementary Notes 1 and 4 describe the datasets and their sources.

## Code availability

Source code and scripts are available at https://github.com/AIMS-Lab-HKUSTGZ/UltraProt, and pretrained and fine-tuned model weights are available at https://huggingface.co/PanLiu/UltraProt.

## Appendix

### Supplementary Note 1 | Training-data composition and sequence coverage

#### Composition of the five-source corpus

The annotated corpus combines five experimental collections, namely MassIVE-KB, the human liver proteome dataset IPX0000937001 and three ProteomeTools accessions (PXD004732, PXD010595 and PXD021013) [5, 6, 23]. In Fig. 1b, PXD004732 and PXD010595 are grouped as ProteomeTools I–II, and PXD021013 is denoted ProteomeTools III. Together, these collections contain 136,151,040 peptide–spectrum records (Supplementary Table S1). MassIVE-KB contributes 25.90% of all records, the liver dataset contributes 14.61%, and the three ProteomeTools datasets collectively contribute 59.49% (80,990,208 records). This organization combines a public spectral library, tissue-derived measurements and synthetic-peptide measurements while retaining the identity of each contributing collection.

Corpus size and sequence coverage are quantified separately. Each row contributes one peptide–spectrum observation, and repeated measurements of a peptide remain separate observations. A peptide backbone is defined by its amino-acid sequence after removing modification annotations, whereas a modification-resolved sequence retains the stored annotations. Precursor-specific diversity is additionally measured by sequence–charge combinations.

#### Sequence diversity and complementarity between sources

Removing modification annotations and combining the five sources yields 2,134,713 distinct peptide backbones, of which 1,718,904 (80.52%) are observed in at least two spectra (Fig. 1b, top left). The main inventory preserves the distinction between isoleucine and leucine; collapsing these residues yields 2,131,837 sequences. Within individual collections, the number of distinct backbones ranges from 183,401 in the liver dataset to 1,115,026 in MassIVE-KB (Supplementary Table S1). The combined corpus contains a mean of 63.78 observations per backbone and a median of seven.

The five sources provide both shared and complementary sequence coverage. In the merged union, 400,257 backbones (18.75%) occur in at least two sources, whereas 1,734,456 (81.25%) occur in only one source. MassIVE-KB contributes 752,411 source-exclusive backbones and PXD021013 contributes 756,673. The human liver dataset, PXD004732 and PXD010595 contribute 16,173, 81,882 and 127,317 source-exclusive backbones, respectively. Across the four grouped resources displayed in Fig. 1b (top right), 8,196 peptide backbones are present in all four groups, while MassIVE-KB and human liver share 161,967 backbones, human liver and at least one ProteomeTools collection share 91,856 backbones, and PXD010595 and PXD021013 share 8,694. Expected accumulation curves in Fig. 1b (top left) compute expected distinct backbones observed at least once or at least twice under sampling without replacement from all 136,151,040 PSMs.

**Supplementary Table S1.** Composition and sequence coverage of the annotated five-source pretraining corpus.

| Resource (accession) | Records | Share (%) | Backbones | Annotated forms | Backbone–charge | Source-exclusive |
|---|---|---|---|---|---|---|
| MassIVE-KB (v.2) | 35,266,560 | 25.90 | 1,115,026 | 1,607,096 | 1,593,236 | 752,411 |
| Human liver (IPX0000937001) | 19,894,272 | 14.61 | 183,401 | 197,147 | 239,362 | 16,173 |
| ProteomeTools I (PXD004732) | 27,561,984 | 20.24 | 325,274 | 376,587 | 461,346 | 81,882 |
| ProteomeTools II (PXD010595) | 20,660,224 | 15.17 | 208,335 | 246,946 | 284,163 | 127,317 |
| ProteomeTools III (PXD021013) | 32,768,000 | 24.07 | 844,780 | 908,572 | 1,078,139 | 756,673 |
| Total / union | 136,151,040 | 100.00 | 2,134,713 | – | – | 1,734,456 |

Percentages use the combined 136,151,040 peptide–spectrum records as the denominator (shares sum to 99.99% due to independent rounding). Backbones strip modification annotations while preserving I/L identity (2,131,837 after merging I/L). Annotated forms retain stored modification notation; backbone–charge counts additionally distinguish precursor charge. Source-exclusive backbones appear in only one of the five collections (1,734,456 unique plus 400,257 shared across at least two collections equals 2,134,713 union backbones).

#### Cross-source spectral similarity between tissue and synthetic libraries

To evaluate whether fragmentation signatures persist across biological tissue and synthetic peptide acquisitions (Fig. 1b, bottom), each human liver precursor was indexed once by unmodified peptide backbone sequence and precursor charge. Starting from the 91,856 peptide backbones shared between human liver and at least one ProteomeTools collection, applying exact charge pairing, spectral peak quality control and matched-control availability yielded 81,821 evaluable precursors representing 69,785 distinct sequences. Each liver spectrum was paired both with a measured synthetic spectrum of the identical sequence and charge and with a control synthetic spectrum of a different sequence selected from the same ProteomeTools project and acquisition protocol with identical charge and matched precursor *m/z* and peptide length. Across all 81,821 precursors, the median spectral cosine similarity was 0.502 for same-peptide pairs compared with 0.122 for matched controls (4.1-fold higher). The mirror spectrum in Fig. 1b (bottom right) displays the pair located at the exact median of the same-peptide distribution, ASLVALPEQTASEEETPPPLLTK^2+^ (cosine 0.50).

#### Peptide length, precursor charge and dissociation modes

Stored peptide backbones span 6–51 residues, with a record-weighted median length of 12 and an interquartile range of 10–16. Median lengths are 14 residues for MassIVE-KB, 13 for human liver, and 12, 11 and 11 for PXD004732, PXD010595 and PXD021013, respectively (Supplementary Table S2). Precursor charges range from 1^+^ to 8^+^, with 2^+^–4^+^ accounting for 96.75% of all records.

Dissociation-mode composition across all 136,151,040 PSMs is summarized in Fig. 1a. HCD accounts for 84.3% of records and CID for 10.3%, with EThcD, ETciD and ETD combined representing 5.5% (percentages rounded independently to one decimal place). MassIVE-KB and human liver contain only HCD-labeled records, whereas each of the three ProteomeTools collections includes all five dissociation labels. Explicit oxidation annotations occur in 14,020,542 records (10.30%), and deamidation annotations occur in 2,298,075 (1.69%). Modification types may co-occur within a record.

**Supplementary Table S2.**
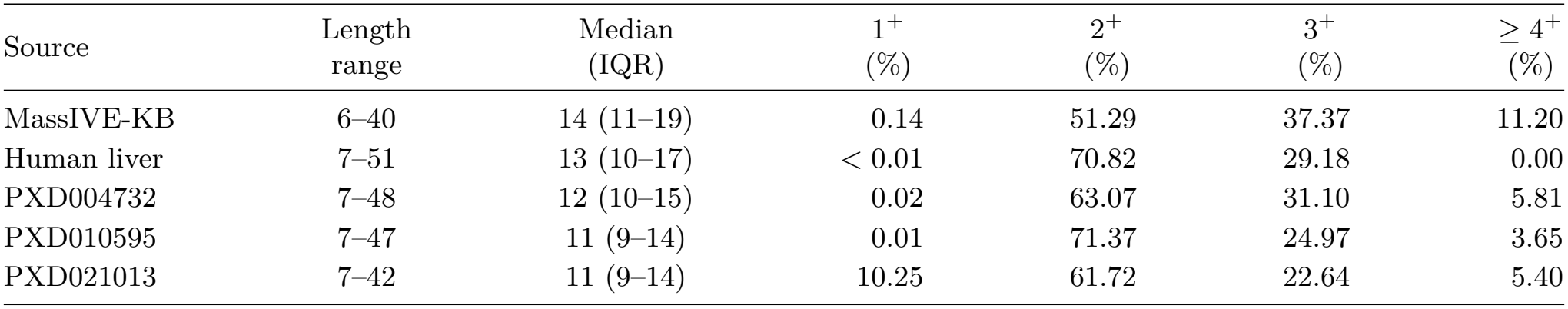
Record-weighted length and precursor-charge distributions. Length is measured after removing modification annotations. IQR denotes the interquartile range. Charge percentages are calculated within each source.

#### Record structure, partitions and linked supervision

Each annotated record stores observed fragment *m/z* and intensity arrays, precursor *m/z* and charge, the assigned peptide sequence and an experiment identifier, accompanied by dissociation-mode, instrument and RT fields. Observed peak arrays are paired with peak-type and neutral-loss annotations; the three ProteomeTools collections additionally contain a peak-charge field. Pretraining reads stored peak-type and neutral-loss labels at the positions retained during spectral preprocessing. Training and validation partitions use a 90%/10% split for pretraining (PSM-record level) and for RT and CCS fine-tuning (CCS averaged per modified sequence and charge), and a 95%/5% PSM-record split for fragment-intensity fine-tuning (summarized alongside training hyperparameters in Supplementary Table S3; benchmark evaluations are detailed in Supplementary Note 4).

Corpus sequence statistics use stored peptide identities before model tokenization. For model input, isoleucine is mapped to leucine, and cysteine uses the configured carbamidomethyl-cysteine token. Peak filtering, intensity normalization and padding are applied when constructing model inputs, with separate masks for valid spectral peaks and sequence positions. At most 100 peaks are retained during training and 200 during inference; when eligible peaks exceed this cap, peaks are selected by decreasing intensity and ordered by *m/z*.

#### Fine-tuning data for fragment intensity, RT and CCS

Fragment-intensity fine-tuning begins from the 136,151,040 input records summarized in Supplementary Table S1. Quality filtering retains 112,409,885 records, comprising 106,784,302 training and 5,625,583 validation examples assigned via a deterministic hash of the record identifier (approximately 1 in 20 assigned to validation). Retained contributions total 35,221,691 from MassIVE-KB, 19,893,686 from human liver, 19,181,478 from PXD004732, 14,484,046 from PXD010595 and 23,628,984 from PXD021013. The 23,741,155 excluded records comprise non-HCD measurements, records with zero valid target intensity after ion matching and records with inconsistent precursor and sequence masses. For each retained HCD spectrum, experimental peaks are matched to theoretical *b* and *y* ions without neutral loss, while water- and ammonia-loss channels are masked. An eligible ion with no matched peak receives zero target intensity. Missing normalized collision energies are assigned an effective value of 25 (0.25 on the model input scale), with the missing-energy flag retained.

RT fine-tuning uses the ProteomeTools synthetic-peptide RT resource underlying Prosit (PXD004732 and PXD010595) [16]. Measured elution times are transformed to indexed RT (iRT) via run-specific linear calibration anchored at ISLGEHEGGGK (0) and GFVIDDGLITK (100), retaining identifications with MaxQuant score at least 70 and inter-run iRT variance below 1. Precursor charge is omitted from the RT regression input. Although these accessions also contribute spectra to pretraining, RT fine-tuning supervises chromatographic elution rather than fragmentation.

CCS fine-tuning uses experimental measurements from PXD019086 acquired by trapped ion mobility spectrometry coupled to parallel accumulation–serial fragmentation (TIMS–PASEF) [24]. The collection comprises trypsin- and Lys-C-derived HeLa peptides (including methionine oxidation, cysteine carbamidomethylation and protein N-terminal acetylation) identified with MaxQuant/Andromeda at 1% PSM and protein FDR. Each regression example pairs a peptide sequence and precursor charge with a measured physical cross section in Å^2^, and downstream evaluations test synthetic peptides from the same accession alongside an independent TWIMS dataset (PXD028735).

### Supplementary Note 2 | Model specifications and training configurations

#### Component interfaces and parameter sharing

The shared 266-million-parameter transformer comprises a spectral encoder, a peptide encoder and an autoregressive peptide decoder, each with 12 layers, hidden width 768, 12 attention heads and feed-forward width 3,072 (Fig. 1c). Peak tokens combine sinusoidal *m/z* encoding with a linear intensity projection, preceded by one precursor token combining sinusoidal *m/z* encoding and a learned charge embedding. The peptide encoder uses bidirectional self-attention over a classification token and residue tokens, whereas the peptide decoder applies causal self-attention and cross-attention to spectral representations. The peptide encoder and decoder share the residue-token embedding matrix and self-attention query, key and value projections; their attention-output projections, feed-forward blocks and layer-normalization parameters remain separate, and decoder cross-attention is unshared. Separate linear–ReLU–linear–batch-normalization search projections map spectral and peptide representations to unit-normalized 512-dimensional embeddings. Peak-level auxiliary heads use a hidden width of 384 with ReLU activation and an output projection for scalar ion annotation and categorical neutral-loss prediction.

#### Configuration I, joint pretraining and auxiliary encoding

Supplementary Table S3 summarizes optimization and supervision settings across joint pretraining (Configuration I) and all three fine-tuned property models (Configurations II–IV). During pretraining (implemented in PyTorch 2.8.0 and PyTorch Lightning 2.5.5), the online model is optimized with AdamW while an exponential-moving-average (EMA) copy (decay 0.999) populates a first-in-first-out embedding queue of size 131,072 at temperature 0.07. Embeddings from the current distributed batch are gathered and enqueued before alignment-loss evaluation, retaining peptide-token identities to mark positive entries for each query. Alignment loss averages both spectrum-to-peptide and peptide-to-spectrum search directions (weight 1), sequence loss averages next-token cross-entropy over valid targets (weight 2), ion-annotation loss uses squared error normalized by valid-peak count and padded peptide-token length (weight 0.1) and neutral-loss classification ignores unavailable labels (weight 0.1). All loss weights remain fixed across training and validation. Five epochs are completed, selecting the checkpoint that minimizes weighted validation loss on the 90%/10% PSM-record split.

The pretraining data loader reads stored peak-type and neutral-loss labels alongside observed peaks. The ion-annotation target uses signed one-based positions in stored *b*- and *y*-ion arrays (positive for *b* ions, negative for *y* ions, zero for unmatched peaks). Neutral-loss labels distinguish none (including unmatched peaks and matched ions without neutral loss), water loss and ammonia loss. Padding and unavailable labels use an ignored index.

#### Decoding and zero-shot task interfaces

Database search and spectral clustering operate directly on the unit-normalized 512-dimensional embeddings (Fig. 1d). Database search selects the precursor-compatible interval from a mass-sorted array of peptide embeddings and ranks eligible candidates by inner product with the spectrum embedding; clustering applies average-linkage hierarchical clustering over Euclidean distances between spectral embeddings.

For *de novo* peptide sequencing, beam search uses width 5 (returning five candidates for top-5 analyses) or width 20 (returning twenty candidates for top-20 analyses), length penalty 1.0, maximum length 50 tokens including the decoder-start token and early stopping enabled. Completed hypotheses are stored separately from active prefixes and ranked by length-normalized token log-likelihood, with sequence confidence defined as the exponential of that normalized log score. Returned hypotheses retain score order, including repeated sequences and hypotheses finalized at maximum length. Precursor-mass masking limits residue extensions to the precursor-derived residue-sum mass plus 0.5 Da while leaving the end-of-sequence (EOS) token available to terminate any prefix.

#### Configurations II–IV, fragment-intensity, RT and CCS fine-tuning

Property-prediction models initialize from the pretrained peptide encoder and update both the backbone and task-specific heads jointly (Supplementary Table S3).

For fragment-intensity prediction (Configuration II), four metadata tokens ordered as precursor *m/z*, charge, activation type and normalized collision energy (NCE) are prepended to the sequence, using sinusoidal encodings for continuous values and learned embeddings for charge and activation type. A linear–tanh–linear attention network pools encoded peptide positions (excluding metadata and masked tokens) into a 768-dimensional vector feeding a residual head of hidden width 384 (two blocks of layer normalization, linear projection, GELU and dropout with separately projected residual connections, followed by a linear layer and sigmoid output). The 882 output coordinates (3 *×* 3 *×* 2 *×* 49) are ordered from outer to inner by fragment charge (1^+^, 2^+^, 3^+^), neutral-loss channel (none, water loss, ammonia loss) and ion series (49 stored *b*-ion positions followed by 49 stored *y*-ion positions). Matching per-example masks select eligible *b*_1_–*b*_min(_*_L_*_−1,49)_ and *y*_1_–*y*_min(_*_L_*_−1,49)_ coordinates without neutral loss up to charge min(3*, z*) for peptide length *L* and precursor charge *z*, masking padding, unsupported positions and water- or ammonia-loss channels. Examples with nonzero measured signal contribute to the mean normalized angular loss (zero predictions receive cosine zero). Norms are floored at 10^−8^ and cosines clipped to [*−*1 + 10^−6^, 1 *−* 10^−6^]; forward passes run in bfloat16 mixed precision while masked dot products, norms and inverse cosine run in float32.

For RT regression (Configuration III), attention weights computed via layer normalization, a hidden linear layer, GELU, dropout and a scalar projection pool all valid sequence features including the classification token (masked positions receive zero weight), followed by a regression head with layer normalization, a 768-dimensional hidden layer, GELU, dropout and a scalar output. RT targets are standardized on the iRT scale as *t̃* = (*t − µ_RT_*)*/σ_RT_* with *µ_RT_* = 55.939142 and *σ_RT_* = 43.670212, and transformed back via *t̂_iRT_* = *σ_RT_t̂ + µ_RT_*. On downstream RT benchmarks, a deterministic hash of each unmodified sequence partitions peptides into calibration and evaluation sets so repeated occurrences remain together; ordinary-least-squares affine mappings to the reference RT coordinate are fitted on shared calibration anchors and applied to held-out sequences with neural weights fixed.

For CCS regression (Configuration IV), a learned precursor-charge embedding is prepended to the encoded peptide features prior to the same attention-pooling and 768-dimensional scalar-regression head used in Configuration III. Targets are standardized as Ω̃ = (Ω *− µ*_CCS_)*/σ*_CCS_ with *µ*_CCS_ = 475.545205 and *σ*_CCS_ = 109.083740, and converted back to physical units (Å^2^) via Ω̂_physical_ = *σ*_CCS_Ω̂+ *µ*_CCS_.

**Supplementary Table S3.** Unified training, data-partition and optimization settings across Configurations I–IV.

| Setting | I \| Joint pretraining | II \| MS/MS intensity | III \| RT regression | IV \| CCS regression |
|---|---|---|---|---|
| Initialization | Random | Pretrained peptide encoder | Pretrained peptide encoder | Pretrained peptide encoder |
| Training source | Five-source corpus (136.2M PSMs) | Filtered HCD five-source (112.4M) | ProteomeTools PXD004732, PXD010595 | TIMS–PASEF PXD019086 |
| Source-label filter | Corpus annotations | HCD, nonzero target, mass match | MaxQuant ≥ 70; iRT var < 1 | 1% PSM and protein FDR |
| Train / val split | 90% / 10% PSM-level | 95% / 5% PSM-level | 90% / 10% | 90% / 10% seq.–charge |
| Updated modules | Encoders, decoder, projections, aux heads | Peptide encoder, metadata, pooling, head | Peptide encoder, pooling, head | Peptide encoder, charge emb., pooling, head |
| Model inputs | Spectrum, sequence, precursor metadata | Sequence, *m/z*, *z*, activation, NCE | Peptide sequence | Peptide sequence and precursor charge |
| Head hidden dim | 384 (aux); 512 (proj.) | 768 pooled / 384 head | 768 | 768 |
| Output target | Align., tokens, peak ion and loss | 882 sigmoid *b/y* intensities | Scalar iRT | Scalar CCS (Å<sup>2</sup>) |
| Loss objective | Weighted contrast., CE, MSE, CE | Mean normalized angular loss | MSE on standardized iRT | MSE on standardized CCS |
| Loss weights / queue | 1 / 2 / 0.1 / 0.1; *Q* = 131,072, *τ* = 0.07 | Single objective | Single objective | Single objective |
| Hardware / precision | 8 H100 GPUs / bfloat16 | 2 GPUs / bfloat16 (loss fp32) | 2 GPUs / bfloat16 | 2 GPUs / bfloat16 |
| Batch (per-GPU / glob.) | 512 / 4,096 | 2,048 / 4,096 | 512 / 1,024 | 512 / 1,024 |
| Optimizer / grad accum | AdamW / 1 | AdamW / 1 | AdamW / 1 | AdamW / 1 |
| LR (backbone / new) | 3 × 10<sup>−4</sup> / 3 × 10<sup>−3</sup> | 2 × 10<sup>−5</sup> / 2 × 10<sup>−4</sup> | 2 × 10<sup>−5</sup> / 2 × 10<sup>−4</sup> | 2 × 10<sup>−5</sup> / 2 × 10<sup>−4</sup> |
| Weight decay | 0.01 | 10<sup>−4</sup> (excl. bias, norm) | 10<sup>−4</sup> (excl. bias, norm) | 10<sup>−4</sup> (excl. bias, norm) |
| Schedule / warm-up | Cosine / 2,000 steps | Cosine / 1,000 steps | Cosine / 2,000 steps | Cosine / 2,000 steps |
| Grad-norm clipping | 1.0 | 1.0 | 1.0 | 1.0 |
| Duration | 5 epochs | 200,000 steps (sel. 145,000) | 270,000 updates | 140,700 updates |
| Validation / selection | Min. weighted val. loss | Max. 5-source val. cosine | Once per epoch | Once per epoch |
| Downstream evaluation | Shared init. for all 6 tasks | 7 measured-spectrum collections | Prosit holdout, PXD028248 | Synthetic PXD019086, TWIMS PXD028735 |

Align., bidirectional contrastive alignment; aux, auxiliary; CE, cross-entropy; emb., embedding; excl., excluding; fp32, float32; glob., global; LR, learning rate; MSE, mean squared error; norm, normalization; proj., projection; *Q*, EMA momentum queue size (EMA decay 0.999); sel., selected checkpoint; seq., sequence; *τ*, contrastive temperature; val., validation; var, inter-run variance.

### Supplementary Note 3 | UltraProt+ evidence and candidate scoring

#### Shared evidence inputs

UltraProt+ integrates candidate-level evidence while holding all neural predictors fixed. Predictions are joined by source RAW file, spectrum identity and candidate identity. Across the four-species, HAP1 and gastric analyses, each candidate is described by nine numerical features paired with nine binary missingness indicators (18 model inputs total), comprising four model-derived signals and five spectrum–peptide match statistics. The model-derived signals are the native spectrum–peptide database search score, mean teacher-forced token log probability (including the end-of-sequence token but excluding decoder-start and padding tokens), cosine similarity between predicted and observed fragment intensities and absolute RT residual in seconds after within-RAW robust affine calibration. The match statistics are fragment coverage (fraction of peptide cleavage positions supported by matched fragments), explained intensity (matched peak intensity divided by total positive observed intensity), number of matched theoretical fragment ions, absolute precursor mass error in ppm under fixed isotope correction and median absolute *m/z* error of matched fragments.

Teacher forcing evaluates a supplied candidate conditioned on its spectrum and averages token log-likelihoods over the sequence. RT calibration uses within-RAW top-1 consensus anchors ranked uniquely first by both native search and teacher-forced scoring. An affine mapping from predicted RT to measured RT in seconds is initialized by ordinary least squares and refined by 12 iterations of Huber iteratively reweighted least squares. At each iteration, the residual scale is estimated as 1.4826 times its median absolute deviation (MAD), floored at 1 s, with Huber cutoff 1.345 times this scale. Calibration requires at least eight finite anchors, nonconstant predicted RT and a finite positive fitted slope; otherwise the RT feature is marked missing.

Precursor mass error is defined as the minimum absolute ppm error over isotope offsets *k ∈ {*0, 1, 2*}*,

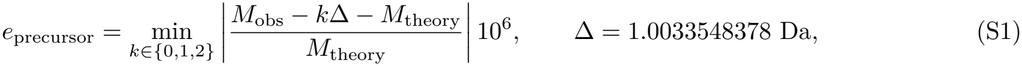

where *M*_obs_ is the observed neutral precursor mass and *M*_theory_ is the candidate’s theoretical neutral mass including modifications.

The three error inputs are negated, and matched-ion count is transformed via log(1 + *x*). Within each RAW file, finite candidate values are median-centered, scaled by 1.4826 MAD (falling back to standard deviation and then unit scale if MAD vanishes) and clipped to [*−*6, 6]. Missing normalized values are set to zero alongside their binary missingness indicators.

#### Identity-blind pseudo-supervision and adaptation

Let *R_si_* and *T_si_* denote the native search and teacher-forcing scores of candidate *i* for spectrum *s*. Pseudo-label construction examines candidates for which both scores are finite. A spectrum supplies training rows when *R* and *T* attain a unique maximum at the same candidate *i*^∗^ and at least one competing candidate *j* satisfies *R_sj_ < R_si∗_* and *T_sj_ < T_si∗_*. The consensus winner receives pseudo-label one, and all strictly double-dominated alternatives receive pseudo-label zero without further truncation of the exported candidate pool. All candidates are subsequently scored, including discordant spectra that contribute no pseudo-labels.

Normalization, pseudo-label construction and classifier fitting run separately within each RAW file across all candidate-bearing spectra using identical hyperparameters, with all neural predictors held fixed. For pseudo-labeled candidate set *D*, raw classifier margin *F* (**x***_si_*) and *p_si_* = *σ*(*F* (**x***_si_*)), binary classification minimizes Logloss,

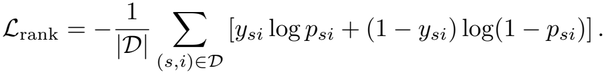

Each labeled candidate receives unit weight. CatBoost 1.2.10 fits an additive ensemble of 200 depth-3 trees with learning rate 0.05, L2 leaf regularization 3, random seed 17, two CPU threads and no early stopping [25]. Final candidate scoring operates on raw classifier margins across the complete candidate pool through the transformation below.

#### Candidate-pool softmax null competition

For classifier margin *m_si_*, the final UltraProt+ score is

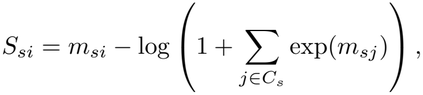

where *C_s_* denotes the complete candidate set for spectrum *s*. The added one represents fixed null odds of one at temperature one. Within each spectrum, the classifier margin *m_si_* can elevate stronger alternatives above the native search winner, while the subtracted log-normalizer preserves that ordering and adjusts cross-spectrum ranking according to the number and strength of competing candidates before target–decoy confidence estimation.

#### Candidate competition and output sets

**Algorithm S1 | UltraProt+ scoring and identification**

1. Join the nine evidence values to every original candidate while keeping target and decoy identity metadata separate.
2. Within each RAW file, transform and normalize finite evidence, append missingness indicators, construct search and teacher-forcing consensus pseudo-labels and fit the CatBoost classifier.
3. Score all candidates and compute the candidate-pool null-competition score, including spectra without pseudo-labels.
4. Attach target and decoy annotations after scoring for confidence estimation.
5. Retain the highest-scoring candidate per spectrum for each scoring method independently; exact target–decoy ties favor the decoy.
6. Estimate PSM *q*-values within each species for the four-species benchmark (pooling its RAW files) and independently within each RAW file for the HAP1 and gastric analyses. Sort winners by decreasing score, evaluate complete equal-score blocks and compute min(1, (*D* + 1)*/T*) for cumulative targets *T* and decoys *D* (set to 1 when *T* = 0), followed by reverse cumulative minimization.
7. Retain target winners at the specified PSM *q*-value threshold and deduplicate sequences within the target cohort or biological replicate.
8. For independent peptide-level *q*-values, retain each peptide’s best spectrum-winning PSM prior to PSM filtering and repeat peptide-level target–decoy competition.

Human-mapped accepted sequences are pooled within the specified cohort or replicate after removing variable modifications and merging I/L to obtain distinct-peptide counts, whereas peptidoform summaries preserve modification and I/L distinctions. For native set *N* and rescored set *C*, added, retained and lost sequences are defined as *C \ N*, *C ∩ N* and *N \ C*, respectively.

### Supplementary Note 4 | Evaluation protocols and cohort analyses

#### Benchmark index

The cross-species sequencing experiments use the complete test set of the DeepNovo version of the nine-species benchmark (MSV000081382) [26]. All antibody cleavage-condition analyses use the multi-enzyme human IgG1 collection (MSV000079801) [27]. The four-species database search benchmark comprises 97 RAW files spanning 2,597,991 eligible MS/MS spectra across PXD000498, PXD001364, PXD001468 and PXD012708 [9].

#### Sequence parsing and candidate-list evaluation

Identification yields count distinct unmodified peptide sequences after PSM *q*-value filtering. Four-species search summaries treat I/L as equivalent. Peptidoforms retain modification identities, with precursor charge collapsed. Independent peptide-level *q*-values are estimated separately by peptide-level target–decoy competition. Sequencing-benchmark agreement uses the residue-mass criteria below, whereas exact sequence agreement refers to character matching with I/L equivalence only where specified.

On the nine-species benchmark, peptide recall was evaluated using the top five candidate sequences from each method (beam width five for UltraProt and XuanjiNovo-130M; InstaNovo 1.1.4) [12, 14]. The candidate-ranking analysis used up to 20 candidates per spectrum from Casanovo, PrimeNovo and UltraProt [11, 13].

Method-specific residue and modification notation is parsed before comparison. Fixed cysteine carbamidomethylation annotations are removed for the sequencing comparison. Parsed candidates must have the same length as the reference, total residue-mass agreement within 0.1 Da and per-residue mass agreement within 0.1 Da together with prefix- or suffix-mass consistency within 0.5 Da. Isoleucine and leucine can match through their equal masses.

Candidate ranks follow the emitted order. Top-*k* recovery requires a matching sequence among the first *k* candidates, and reciprocal rank uses the position of the first match, with zero assigned when no match is returned.

Mean reciprocal rank is computed within species and then averaged equally across species. Rank-composition bins pool records across species.

Confidence–length maps use the first prediction and average amino-acid recall within native-confidence and reference-length bins. The displayed ranges are confidence 0.5–1 and length 5–30, with a common color scale. In the IgG1 radar plot (Fig. 2e), each enzyme axis shows top-5 peptide recall normalized by the highest recall among compared methods for that enzyme, while numeric labels report raw UltraProt percentages. The six enzyme groups are Asp-N, chymotrypsin, Glu-C, Lys-C, light-chain proteinase K and trypsin. The grouped top-1 summaries in Fig. 2e and Supplementary Fig. S3 use the five heavy-chain digestion conditions shared by DeepNovo, Casanovo, InstaNovo, PrimeNovo and UltraProt, with trypsin shown separately and the four other conditions pooled as non-tryptic enzymes.

For IgG1 inference (beam width five, fixed cysteine carbamidomethylation, variable methionine oxidation and asparagine or glutamine deamidation), UltraProt evaluated 8,719 of 8,792 heavy-chain spectra across the five shared proteases (excluding 73 spectra with unsupported N-terminal ammonia-loss annotations, namely 3 Asp-N, 4 chymotrypsin, 11 Glu-C, 8 Lys-C and 47 trypsin), comprising 1,207 Asp-N, 2,032 chymotrypsin, 1,235 Glu-C, 1,589 Lys-C (6,063 pooled non-tryptic) and 2,656 trypsin spectra, alongside 168 light-chain proteinase K spectra (83.93% top-1 and 86.90% top-5 full-peptide recall). On heavy-chain proteinase K (outside the shared five-method aggregate because PrimeNovo provides no output for this digest), UltraProt evaluated 5,292 of 5,295 spectra, achieving 20.62% top-1 (1,091 matches) and 25.11% top-5 (1,329 matches) full-peptide recall, compared with top-1 recall of 9.42% for InstaNovo (499 of 5,295) and 8.59% for Casanovo (335 of 3,901).

#### Search-space and software configuration

The four-species benchmark uses UniProtKB release 2026_03 reference proteomes with isoforms, supplemented with shared contaminants [57]. Proteome identifiers are UP000000625 for *E. coli*, UP000001940 for *C. elegans*, UP000005640 for human and UP000006548 for *A. thaliana*. Reversed protein sequences supply decoys. Supplementary Table S4 lists the search-space configuration following Yu and Li [9].

**Supplementary Table S4.** Four-species search-space and software settings.

| Item | Setting |
|---|---|
| Digestion | Lys-C for *C. elegans*; fully tryptic for other species |
| Missed cleavages | At most two |
| Peptide length / neutral mass / charge | 7–32 residues / 500–5,000 Da / 2<sup>+</sup>–4<sup>+</sup> |
| Precursor tolerance / isotope offset | ±10 ppm / 0 |
| Fixed modification | Cysteine carbamidomethylation |
| Variable modifications | None in the primary 97-RAW benchmark |
| MSFragger | Version 4.0; fragment tolerance 20 ppm; calibrate_mass=2 [7] |
| MS-GF+ | Version 2023.01.12; high-resolution HCD settings; expected-value score ordering [30] |
| MaxQuant | Version 2.8.1.0; first and main searches 10 ppm; second-peptide identification and match-between-runs disabled [28, 29] |
| Sage with DDA-BERT | Sage 0.14.6, RT prediction enabled, up to ten candidates ranked by hyperscore per spectrum; official pretrained DDA-BERT with a 300-peak input limit [8, 10] |
| Confidence estimation | Competition between target and decoy candidates using the workflow score |

The four-species benchmark contains 30 RAW files from *A. thaliana*, 24 from human, 40 from *C. elegans* and three from *E. coli*. Sage used the common MGF files and predigested target–decoy database, with the supplied decoy labels, precursor and fragment tolerances of *±*10 and *±*20 ppm, respectively, RT prediction enabled and at least four matched fragments. Up to ten candidates per spectrum were exported by hyperscore before FDR filtering. Pretrained DDA-BERT was applied to these candidates in bfloat16 precision using at most 300 peaks per spectrum.

One assignment is retained per species, source file and scan according to each workflow’s score ordering. Target–decoy score ties favor the decoy. Complete equal-score blocks are evaluated together using min(1, (*D* + 1)*/T*), with a value of one for *T* = 0, followed by reverse cumulative minimization. PSM *q*-values are estimated after pooling RAW files within each species. Species-resolved yields count sequences within each species. Four-species intersections count each I/L-equivalent sequence once across the combined collection.

Distinct-peptide counts after PSM filtering and independent peptide-level *q*-value counts are separate endpoints. Peptidoform identities retain modifications and distinguish I/L; I/L-equivalent unmodified-sequence identities remove modification annotations and merge I/L. Precursor charge is collapsed for peptide-level summaries. Independent peptide-level confidence uses the best-scoring winning PSM for each peptide from the full winning-PSM population, without prior PSM-*q* filtering. Candidate-level records retain modification and charge identities. Set intersections count each sequence once within the displayed collection; pooled intersections across species and sums of species-specific yields are distinct summaries. Threshold curves are constructed from threshold-resolved score records.

#### Single-RAW runtime comparison

Each method is timed once on the human acquisition b1929_293T_proteinID_09A_QE3_122212. Its common MGF input contains 49,273 eligible MS/MS spectra. CPU computations use Intel Xeon Platinum 8358P processors; GPU computations use an NVIDIA A800-SXM4-80GB. Configured CPU thread counts are eight for MSFragger, MS-GF+ and MaxQuant, two for UltraProt and four for DeepSearch. UltraProt+ combines the measured UltraProt search stage, fresh evidence computation with four CPU threads and adaptation with two CPU threads.

The measured workflow times were 131.830 s for MSFragger (2.20 min), 188.439 s for UltraProt (3.14 min), 511.969 s for Sage with DDA-BERT (8.53 min), 562.703 s for MS-GF+ (9.38 min), 691.310 s for DeepSearch (11.52 min), 1,480.958 s for UltraProt+ (24.68 min) and 2,512.741 s for MaxQuant (41.88 min). The 8.53-min Sage and DDA-BERT result sums the measured Sage search (58.710 s), candidate-format conversion (3.217 s) and DDA-BERT scoring of 181,952 candidates (450.043 s). UltraProt+ time sums its separately measured search, evidence and adaptation stages. Common RAW-to-MGF conversion takes 375.415 s and is reported separately from the MGF-input workflows. MaxQuant reads RAW directly and includes native feature detection, calibration, search, confidence estimation and protein assembly. MSFragger, MS-GF+ and DeepSearch are timed through native search-output writing. Shared prebuilt index construction, external evaluation and unmeasured input-staging costs are excluded. Timings represent a single acquisition per workflow.

#### Measured-spectrum datasets

The evaluation comprises HeLa and plasma (PXD006109), yeast (PXD003868), *C. elegans* (PXD013233), mouse (PXD039667), human (PXD040913) and human cerebrospinal fluid (PXD030728). HeLa, plasma and *C. elegans* spectra use GraphNovo processed data [60]. The yeast spectra originate from PXD003868 and were obtained from the nine-species collection distributed as MSV000090982.

UltraProt, Prosit 1.0 and AlphaPeptDeep 1.5.0 with v3 MS2 parameters receive the same peptide sequences, modification states, precursor charges and measured collision energies [16, 18]. AlphaPeptDeep uses the QE instrument setting. Eligible peptides contain 7–30 residues, have precursor charges of 1^+^–6^+^ in the HeLa, yeast, *C. elegans* and plasma datasets and 2^+^–4^+^ in the mouse, human and human cerebrospinal fluid datasets and use carbamidomethylated cysteine and oxidized methionine annotations. Sequence-derived and measured precursor masses agree within 20 ppm.

#### Ion matching and similarity evaluation

Prediction similarity is evaluated on the complete set of eligible *b/y*-ion coordinates at fragment charges 1^+^ and 2^+^. Theoretical ions are calculated according to peptide length and precursor charge, and observed intensities are obtained from measured peak arrays. Peaks are matched within 20 ppm (with a minimum tolerance of 0.01 Da for mouse, human and human cerebrospinal fluid), assigning each peak to at most one ion by the smallest mass difference. Exactly isobaric coordinates are masked consistently across methods. All methods are evaluated using the same spectra and ion masks.

For predicted vector **ŷ** and measured vector **y**, cosine similarity is 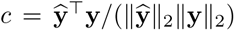 and spectral-angle 1 − 2 arccôs(*c*)*/π*. Spectra with zero measured-vector norm are excluded jointly from score summaries; similarity is 1 zero predictions against nonzero measurements receive zero similarity. Supplementary Table S6 reports the means and standard deviations for each collection and method.

The human cerebrospinal fluid examples in Fig. 3c,d are drawn from PXD030728. For each peptide, UltraProt and Prosit predictions are compared with the same reference obtained by taking the median measured intensity of each fragment across replicate scans.

#### Clustering distances, label preparation and threshold selection

The clustering benchmark comprises 410,366 annotated HeLa spectra from PXD006109, following the benchmark setup and baseline comparisons of GLEAMS [15].

Clustering uses the same 512-dimensional, unit-normalized spectral embeddings as database search, with Euclidean distance and average linkage. For normalized embeddings **s***_i_* and **s***_j_*, Euclidean distance is *d_ij_* = ‖**s***_i_ −* **s***_j_*‖_2_. The distance between two clusters is the mean of *d_ij_* over all pairs of embeddings belonging to different clusters. Cluster assignments are obtained by cutting the hierarchy at the evaluated distance thresholds.

For non-noise evaluation clusters, the incorrectly clustered fraction is 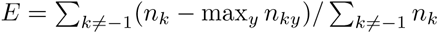, where *n_k_* is the number of labeled spectra in cluster *k* and *n_ky_* is the number with reference label *y*. Completeness is 1 *− H*(*C | Y*)*/H*(*C*) for cluster labels *C* and reference labels *Y*, with value one when *H*(*C*) = 0.

Reference labels concatenate peptide sequence, normalized by I/L equivalence and removal of nonalphabetic characters, with precursor charge. Evaluation operates on a copy of cluster assignments. Original noise spectra first receive individual singleton labels; clusters smaller than five are then assigned the common evaluation-noise label *−*1. Incorrectly clustered fractions use labeled spectra in the remaining non-noise evaluation clusters. Completeness uses all labeled spectra, including evaluation noise, through sklearn.metrics.completeness_score. Coverage is the fraction of spectra entering clustering for each method that receive an original non-noise assignment, including assignments to clusters smaller than five. UltraProt used all 410,366 input spectra, and 410,344 spectra passed GLEAMS preprocessing.

The measured operating-point counts are 72 for UltraProt, 56 for GLEAMS, 32 for MaRaCluster, 13 for Spectra-cluster and 9 for Falcon. At each error ceiling, selection maximizes coverage among eligible measured points, breaks ties by lower error and takes completeness from the same point. Interpolation is used only to connect plotted observations.

#### HAP1 immunopeptidome identification and candidate support

HAP1 sample annotations associate the 61 DDA runs with WT or B2M, CALR, CANX, ERAP1, GANAB, IRF2, PDIA3, SPPL3, TAP1, TAP2 and TAPBP knockout conditions and with 44 biological replicates [36]. The HAP1 search database is the source study’s canonical human Swiss-Prot FASTA dated 24 February 2024 without isoforms (20,433 human proteins, 48 contaminants and one iRT sequence, 20,482 target entries total). Technical injections are aggregated within each biological replicate. The four search workflows in Fig. 4b use unspecific digestion, 8–14 residue length range, *±*20 ppm precursor and fragment tolerances, fixed cysteine carbamidomethylation, variable methionine oxidation and peptide-N-terminal acetylation (at most one variable modification per peptide), precursor charges 1^+^–4^+^, isotope offsets 0, 1 and 2, no match-between-runs and independent per-RAW 1% PSM *q*-value filtering (Supplementary Table S8). Native UltraProt search reports up to ten target and ten decoy candidates per spectrum before confidence estimation. MSFragger 4.2 is rescored with Mokapot 0.9.1 using native PIN features and three-fold spectrum-grouped cross-validation [20]. The *de novo* comparator is the immunopeptide-fine-tuned Casanovo model (v4.0.0 release).

In Fig. 4c, valid UltraProt and Casanovo top-1 predictions on shared spectra are compared separately with Sage and MSFragger assignments passing within-run PSM *q* thresholds of 1%, 3% and 5%. Supported PSMs require I/L-equivalent agreement between the predicted and reference sequences, and distinct supported peptides are counted after merging I/L. Condition-level summaries pool the corresponding RAW files (Supplementary Fig. S9). The search-supported *de novo* repertoires in Fig. 4d contain proteome-mapped predictions that agree, with I/L equivalence, with an assignment to the same spectrum from at least one of Sage, MSFragger or UltraProt+, accepted at within-run PSM *q ≤* 0.01. These supported predictions are aggregated within the corresponding biological replicates and conditions.

Binding affinity and presentation are predicted with MHCflurry 2.2.1 [38] for three HAP1 alleles, namely HLA-A*02:01, HLA-B*40:01 and HLA-C*03:04. Presentation prediction uses peptide sequences without source-protein flanks. In repertoire and spectral-embedding summaries (Supplementary Fig. S12), the allele with the lowest affinity percentile rank supplies the predicted HLA assignment (threshold *≤* 2). For the method-exclusive comparisons and candidate-support summaries in Fig. 4d and Supplementary Figs. S10 and S11, the allele with the highest predicted presentation score is selected, and both percentile ranks are taken from that allele. Dual-prediction support requires both affinity and presentation percentile ranks to be at most 2.

The exclusive-set support analysis in Fig. 4d compares UltraProt and UltraProt+ separately against MSFragger and Sage. Within this database-search family, added, retained and lost sets are defined relative to native UltraProt after excluding sequences accepted by either comparator. *De novo* exclusivity compares the two search-supported, proteome-mapped prediction sets. The three support categories are exact HLA Ligand Atlas MS records, recurrence in at least two biological replicates and dual-prediction support [37]. Across the 7,440 peptides added uniquely by UltraProt+ evaluated in Fig. 4d, 4,973 (66.8%) met at least one support criterion and 2,221 (29.9%) met at least two. External MS evidence in candidate curation required exact unmodified-sequence matches to positive human HLA-I elution records in IEDB (pre-2025 publications excluding the HAP1 source study) and the HLA Ligand Atlas [37, 59].

#### Peptide–HLA structural modeling

Twelve nine-residue peptide–HLA complexes are presented in Supplementary Fig. S13. Five candidate ligands are MCM2 FLPEAPAEL, POMGNT2 KLNVSHTGV, CEP68 EEFPQTLSL, TIMELESS VLSETLYEL and SLC7A3 AELNDTYSL. PMGen initial-guess inference uses the classic AlphaFold model_1_ptm, model_2_ptm and model_3_ptm parameters with three recycles and four templates, generating three models per candidate [39, 40]. Complexes contain the HLA heavy chain and peptide, without beta-2-microglobulin or a T-cell receptor. Model-matched pLDDT arrays describe confidence, and peptide-backbone RMSD after HLA alignment measures agreement among models. For CEP68 EEFPQTLSL in Fig. 4e, the cited human thymus HLA-I elution record in the HLA Ligand Atlas carries an inferred HLA-B*44:03 annotation in IEDB, and structural modeling placed the sequence in the HAP1-expressed HLA-B*40:01 groove; both alleles belong to the HLA-B44 supertype and share an acidic position-2 (Glu) anchor motif.

Seven additional candidate ligands are HERC1 AQFPESFTV, TARDBP SEDDGTVLL, HUWE1 AQVALVNEV, NCBP1 AMFENFVSV, TMEM223 KLFDNTVGA, LONP2 AAFDGGFTV and AKAP8L RMWEDPMGA. Selection required exact HLA Ligand Atlas MS support, detection in at least two biological replicates, dual-prediction percentiles at most 2 and unique source-gene mapping. Candidates were restricted to unmodified nine-residue peptides assigned to HLA-A*02:01 or HLA-B*40:01 and ranked within the added and *de novo*-exclusive groups by recurrence, then affinity. Two models were generated per additional candidate using model_1_ptm and model_2_ptm. The displayed model had the highest mean peptide pLDDT among models with mean peptide pLDDT at least 70 and no interchain heavy-atom distance below 1.8 Å. Observed tandem mass spectra for the first five candidate ligands are shown in matching order in Supplementary Fig. S14.

For MCM2, POMGNT2 and CEP68, model-1 and model-2 structures undergo multichain AMBER relaxation with Amber99SB and OpenMM 8.2. The representative is selected by highest mean peptide C-alpha pLDDT, with model-path order breaking ties. PyMOL renders the relaxed HLA groove, bound peptide and anchor pockets [58]. Dashed contacts denote selected N/O distances of 2.4–3.5 Å and visualize predicted binding geometry.

#### Within-protein ligand composition and DDA support depth

For Supplementary Fig. S15a, we pooled human I/L-merged UltraProt+ DDA identifications passing within-run PSM *q ≤* 0.01 within ERAP1-knockout (14,107 peptides) and SPPL3-knockout (14,092 peptides) backgrounds (8,697 shared, 5,410 ERAP1-only and 5,395 SPPL3-only). Whole-cell proteome detection required a positive published MaxLFQ intensity in at least two biological replicates per condition (5,084 total proteins, comprising 4,264 shared, 547 ERAP1-only and 273 SPPL3-only) [36].

The ligand-composition panel comprises 450 non-overlapping peptide pairs from 147 proteins (382 distinct ligands). Peptides pass peptide-level *q ≤* 0.01, occur in at least three DDA biological replicates and map to one gene and one protein coordinate under I/L equivalence. Across these 382 ligands, per-workflow DDA support was tabulated from the accepted PSM tables across all 61 HAP1 DDA runs (44 biological replicates, within-run PSM *q ≤* 0.01, stripping variable modifications and merging I/L; Supplementary Fig. S15b–d and Supplementary Table S9). Restricting strictly to unmodified PSMs yielded identical ligand and pair counts at both the one- and three-replicate thresholds. Across all 61 runs, six of the 382 ligands (spanning 17 pairs across six distinct source proteins, namely SNRPD1 HETVTIEL, KIF11 SALDTITTV, EEF2 GLKEGIPAL, CENPF RENLSVEI, ATM SEITNSETL and DDB1 VVAVGRAL) occurred in fewer than three biological replicates in the combined Sage and MSFragger with Mokapot union, although all 382 had at least one observation in that union.

Quantification uses the HAP1 study’s DIA report, retaining unmodified doubly charged precursors with run-level and global *q ≤* 0.01 and positive raw and normalized quantities across three biological replicates per condition. For a technical run measuring both peptides, their relative signal is

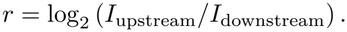

Each biological replicate is summarized by the median of its technical-run ratios. The condition effect is the ERAP1 median minus the SPPL3 median, calculated separately from raw and normalized quantities. Complete comparisons require both peptides to be quantified in all six biological replicates without zero imputation. Because pair counts vary by gene (for example, CENPF contributes 125 pairs, DYNC1H1 20, HERC1 14, MDN1 14 and PRPF8 13), condition shifts are also summarized as per-protein medians across all 147 proteins (Fig. 4f, inset; 106 of 147 *≥* twofold).

For the single-ligand abundance comparison in Fig. 4f (right), each of the 382 unique sequences had a median log_2_ normalized DIA signal computed over eligible technical runs of each biological replicate and summarized by the median of the three replicate values. For the 111 source proteins with at least two positive MaxLFQ measurements in both conditions, we took the log_2_ of the median positive MaxLFQ intensity in each condition. These proteomics and immunopeptidomics measurements have separate biological-replicate annotations and are compared at the condition level.

#### NDC80 cohort metadata, chromatogram QC and sensitivity checks

The highlighted NDC80 pair comprises ALNEQIARL (residues 274–282; 36 PSMs across 26 biological replicates in UltraProt+, 35 across 27 in MSFragger with Mokapot and 33 across 24 in Sage) and GLNEEIARV (residues 330–338; 104 across 38 in UltraProt+, 87 across 35 in MSFragger with Mokapot and 101 across 39 in Sage) from UniProt O14777. Acquisition dates in the HAP1 DIA cohort were matched on 2020-12-11 for ERAP1 KO and SPPL3 KO, and spanned 2020-11-27 (WT, TAP1, TAP2) through 2020-12-14 (IRF2) across the remaining backgrounds. Paired within-run ratios and single-ligand condition medians reflect distinct biological replicates (ERAP1_BR3 and SPPL3_BR2 for the paired medians; BR1 for ALNEQIARL and BR3 for GLNEEIARV), so the ratio of marginal single-ligand medians (computed from unrounded condition medians, 1.30263*/*0.13793 = 9.44, or 9.4-fold, Δ log_2_ = +3.24) differs from the paired median ratio shift (15.6-fold, Δ log_2_ = +3.960). MHCflurry 2.2.1 predicted affinities are 31.3 nM (ALNEQIARL) and 25.2 nM (GLNEEIARV) for HLA-A*02:01, and 239 nM versus 7,740 nM for HLA-C*03:04.

HAP1 DIA precursor and library-fragment ion traces were extracted from raw isolation windows at 5 ppm and 10 ppm tolerances and individually scaled for peak-shape inspection (5 ppm shown in Supplementary Fig. S18; 10 ppm extraction reproduced identical peak profiles, including absence of GLNEEIARV in SPPL3_BR3 R03). In technical injection SPPL3_BR3 R03, raw precursor and library-fragment traces showed no peak within the reported GLNEEIARV retention-time window, whereas technical injection R04 from the same biological replicate showed a matched precursor isotope envelope and 13 of 15 library fragments (cosine 0.994, normalized log_2_ ratio *−*4.674, raw *−*4.649). Quantitative summaries retain the published integrated values across all six biological replicates (Supplementary Fig. S17a,d). Using R04 alone for SPPL3_BR3 leaves the SPPL3 condition median at *−*4.316 (Δ log_2_ = +3.960, 15.6-fold), and omitting SPPL3_BR3 (*n* = 2, median *−*3.986) yields Δ log_2_ = +3.630 (12.4-fold).

In the independent published A375 ERAP1-allotype cohort [42], unit 3 of allotype 2 lacked an observed ALNEQIARL signal, leaving two evaluable biological units for allotype 2 (3.71% and 2.35%, log_2_ ratios *−*4.751 and *−*5.413, back-transformed log_2_ median 2.95%) and three for allotype 10 (10.88%, 11.86% and 10.89%, log_2_ ratios *−*3.201, *−*3.076 and *−*3.198, back-transformed log_2_ median 10.89%; difference +1.884 log_2_ units, 3.7-fold).

#### Cohort composition and search settings

Of the 1,066 RAW files in PXD011821 [43] (Supplementary Table S10), 1,007 map to 170 tissue samples, comprising 586 files from 49 matched gastric tumor and adjacent non-tumor pairs (98 tissues) and 421 files from normal regional mucosa (72 tissues, including the 50-RAW benchmark). The remaining 59 files lack sample annotations in the deposited metadata and are listed in Supplementary Table S10 but excluded from both cohort analyses.

The gastric search database contains 20,431 canonical human proteins and 48 shared contaminants (20,479 target entries). The 50-RAW regional comparison evaluates UltraProt, UltraProt+, MSFragger 4.2 with Mokapot 0.9.1, Sage 0.14.6 and MaxQuant 2.8.1.0 using fully tryptic digestion (cleavage after K or R except before P), at most two missed cleavages, 6–50 residues, 500–6,000 Da neutral peptide mass, *±*20 ppm precursor tolerance, *±*0.5 Da fragment tolerance (matching the Fusion ITMS fragment spectra in the 50-RAW regional subset), fixed cysteine carbamidomethylation (57.021464 Da), variable methionine oxidation (15.994915 Da) and protein-N-terminal acetylation (42.010565 Da, at most one variable modification per peptide), precursor charges 1^+^–4^+^, isotope offsets 0, 1 and 2, no match-between-runs, disabled MSFragger mass calibration and independent per-RAW 1% PSM *q*-value filtering (human sequence mapping applied after confidence filtering). Full-collection neural gastric searches apply the same 20-ppm precursor tolerance across all 1,066 RAW files. In both the gastric and HAP1 comparisons, MSFragger outputs are rescored with Mokapot 0.9.1 using native PIN features and a Percolator model in three-fold spectrum-grouped cross-validation (pooled within each cohort, training FDR 0.05, at most ten iterations and native fold calibration) [20], while MaxQuant PEP values are negated for score ordering.

#### Regional gastric MS1 quantification and protein coverage

We imported centroided MS1 spectra and acquisition times for the corresponding MS/MS scans with Thermo RawFileReader. The FeatureFinderIdentification algorithm in pyOpenMS 3.5.0 [44] used the pooled accepted PSMs of the five workflows separately for each RAW file. Identical scan, modified sequence and charge assignments were entered once and linked back to their supporting workflows. We preserved modification positions, applied fixed cysteine carbamidomethylation and checked the sequence-derived precursor *m/z* against the recorded PSM precursor within 5 ppm. Extraction windows were 20 ppm in *m/z* and 90 s in retention time (RT), with an expected peak width of 20 s, two isotopes and a symmetric elution model; model intensity imputation was disabled. We retained fitted features with positive, finite areas linked directly to an original MS/MS identification in the same RAW file.

For each combination of workflow, RAW file and unmodified I/L-equivalent peptide sequence, we kept the largest eligible area. Within each file, the largest area across the five workflows defined the reference rank, assigned to 20 five-percentile bins per RAW and pooled within region and bin. For each bin, the common denominator was the five-workflow union of quantifiable peptide–RAW observations. Human FASTA entries with identical I/L-merged sequences were grouped, retaining peptides localizing to one group and coordinate. Identified and quantified sequence coverages used the union of covered residues divided by protein length across the 5,573 shared protein groups supported by at least two non-overlapping quantified peptides in all five workflows. Abundance deciles ranked 8,763 reference gene products by the across-donor median of per-donor median positive iFOT across 35 normal mucosa samples from 14 non-overlapping donors (measured in at least two donors) [43].

#### Spectral embedding, paired detection and subgroup stratification

For Supplementary Fig. S19, 599,789 sampled spectra from the 586 paired cancer runs were embedded with the tissue-label-blind UltraProt encoder and projected with UMAP. For Fig. 5g (left), accepted UltraProt+ peptides (within-run PSM *q ≤* 0.01) were pooled across technical fractions per tissue sample after merging I/L and restricting to sequences localizing to a single human accession and coordinate. Tissue detection required at least two non-overlapping unique peptide regions (the full 7 *×* 49 patient matrix and sensitivity across one to three regions appear in Supplementary Fig. S21). Across 11,415 detected proteins (9,542 for native UltraProt), the median tumor-minus-adjacent prevalence difference was 0.0 percentage points (4,968 tumor-higher, 4,419 adjacent-higher, 2,028 tied). The seven neutrophil-associated proteins showed a median gain of +42.9 percentage points, placing them at the 99.86th percentile proteome-wide and the 99.44th percentile among prevalence-matched non-marker proteins (within four combined detections across tissues). Across the 46 curated candidate proteins (Supplementary Fig. S20 and Supplementary Table S13), 16 flagged proteins had at least two cohort-wide added sequences relative to native UltraProt with at least one recurring in two or more patients. For the seven proteins in Supplementary Table S13, we stratified the analysis by Lauren subtype (diffuse *n* = 15, mixed *n* = 19, intestinal *n* = 10, unrecorded *n* = 5) and gastric anatomical site (antrum *n* = 9, greater curvature *n* = 11, lesser curvature *n* = 9, fundus *n* = 6, cardia *n* = 8, angular incisure *n* = 5, pylorus *n* = 1). Within each subgroup, we calculated exact two-sided McNemar *P* values and applied the Benjamini–Hochberg procedure across the seven proteins to obtain *q*-values.

#### Peptide-level inspection of MMP9 and PADI4

Representative tandem spectra for all cohort-wide added sequences of MMP9 and PADI4 appear in Supplementary Fig. S22. For MMP9 (UniProt P14780, 707 residues), AMRTPR (2+, residues 93–98, theoretical monoisotopic [M + 2H]^2+^ *m/z* 366.2027) introduces six new residues with matched 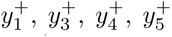 and 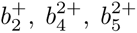 ions (plus a nominal 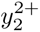 match at *±*0.5 Da). GDGRLWCATTSNFDSDKK (2+, residues 367–384, theoretical [M + 2H]^2+^ *m/z* 1,029.4709 with fixed cysteine carbamidomethylation) spans EYSTCTSEGRGDGR (357–370) and LWCATTSNFDSDKK (371–384), matching 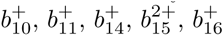 and 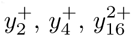. Union coverage increased from 63.8% to 64.6% (45 to 46 cohort sequences; one 46-residue peptide at 222–267 remained spanned by three retained tryptic peptides), and supporting PSMs increased from 1,867 to 1,957 in tumors (46 patients, median cosine 0.814) and from 471 to 495 in adjacent tissues. For PADI4 (UniProt Q9UM07, 663 residues), EFPIKR (2+, residues 378–383, theoretical [M + 2H]^2+^ *m/z* 395.2345, overlapping GLKEFPIKR at 375–383) matched *y*_1_–*y*_5_ across all five backbone cleavages together with *b*_2_–*b*_5_ (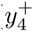 base peak; a nominal peak near theoretical 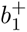 is also displayed at *±*0.5 Da in Supplementary Fig. S22c), while TLREHNSFVER (2+, residues 534–544, theoretical [M + 2H]^2+^ *m/z* 694.3575) extended EHNSFVER (537–544) across residues 534–536 with 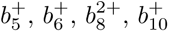 and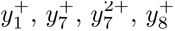 ions. Supporting PSMs rose from 588 to 626 in tumors (41 patients, median cosine 0.755) and from 110 to 118 in adjacent tissues; union coverage was 52.9% for UltraProt+ versus 54.3% for native UltraProt because one 41-residue peptide (332–372) fell outside the accepted set.

#### External quantitative validation

In the source study [43] (Supplementary Data 6), paired log_2_(tumor*/*adjacent) iFOT ratios used pairs with positive measurements in both tissues, with linear fold changes in the main text computed as 2^median^ from unrounded values (CAMP 11/15, median 1.89; PADI4 12/16 with one tie in GCA_038, median 0.93, 1.90-fold; CD177 0/1, *−*0.55; S100A12 18/20, median 2.97, 7.82-fold; PGLYRP1 12/18, median 1.58; RETN 9/9, median 1.53; MMP9 19/24, median 3.04, 8.22-fold). External mass-spectrometry validation used Shi et al. [48] (194 pairs) and Ge et al. [49] (84 pairs; Supplementary Fig. S23 and Supplementary Table S14). In Shi et al., positive pairs totaled 148/194 for MMP9 (median log_2_ 1.61), 130/194 for PADI4, 141/194 for S100A12, 151/194 for CAMP, 151/194 for PGLYRP1, 145/194 for RETN and 158/194 for CD177; restricting the panel median to pairs with all seven proteins above the deposited 10^−6^ value yielded 59/76 positive pairs (median 0.95). In Ge et al., complete-pair increases were 47/56 for MMP9 (23 tumor-only), 21/28 for PADI4 (44 tumor-only), 14/16 for S100A12 (35 tumor-only), 45/52 for CAMP (25 tumor-only), 15/19 for PGLYRP1 (45 tumor-only), 5/7 for RETN (34 tumor-only) and 1/1 for CD177 (42 tumor-only). Independent tissue antibody validation comprised three paired gastric cohorts (Fig. 5g, right and Supplementary Table S14). In Li et al. [45] (14 pairs, Olink), exact two-sided Wilcoxon tests on paired ΔNPX yielded *W* ^+^ = 98 (*P* = 0.0023, two-test BH *q* = 0.0046) for S100A12 (12/14 positive, median +0.83, 1.78-fold) and *W* ^+^ = 86 (*P* = 0.035, *q* = 0.035) for PADI4 (11/14 positive, median +0.37, 1.29-fold), with 10 patients elevated in both, 2 in S100A12 only, 1 in PADI4 only and 1 in neither. Published group means were taken from Shen et al. [46] (100 enrolled pairs, Olink EN-RAGE/S100A12, adjacent 5.5 *±* 1.3 versus tumor 6.4 *±* 0.8 NPX, mean *±* s.d., *P* = 3.88 *×* 10^−6^, FDR = 6.75 *×* 10^−6^) and Kubben et al. [47] (81 pairs, ELISA MMP9, mucosa 9.0 *±* 0.9 versus tumor 24.7 *±* 2.3 ng mg^−1^ total protein, mean *±* s.e.m., 2.74-fold, *P ≤* 0.001).

## Supplementary Tables

**Supplementary Table S5.** RT and CCS prediction errors. Lower values indicate smaller errors.

| Method | MAE ↓ | RMSE ↓ | P90 error ↓ |
|---|---|---|---|
| *RT \| ProteomeTools Prosit holdout (PXD004732, PXD010595); 106,287 evaluation records; 25,323 anchors* |  |  |  |
| UltraProt | **1.10** | **1.86** | **2.23** |
| Prosit | 1.82 | 2.37 | 3.82 |
| AlphaPeptDeep | 2.41 | 3.60 | 5.28 |
| *RT \| PXD028248; 38,935 evaluation records; 9,832 anchors* |  |  |  |
| UltraProt | **8.65** | **11.23** | **18.24** |
| Prosit | 8.66 | 11.26 | 18.43 |
| AlphaPeptDeep | 10.45 | 13.21 | 22.02 |
| *CCS \| ProteomeTools synthetic peptides (PXD019086); 185,248 evaluation records* |  |  |  |
| UltraProt | **9.25** | **14.36** | **20.42** |
| IM2Deep | 10.05 | 14.62 | 21.02 |
| AlphaPeptDeep | 14.98 | 19.21 | 28.18 |
| *CCS \| TWIMS (PXD028735); 5,241 evaluation records* |  |  |  |
| UltraProt | **18.16** | **23.44** | **34.26** |
| IM2Deep | 18.60 | 25.88 | 39.23 |
| AlphaPeptDeep | 21.01 | 27.64 | 44.27 |

Bold denotes the lowest error for each dataset and metric, matching the three evaluation metrics defined in Methods and Fig. 3a. RT errors use the reference RT coordinate in RT units; CCS errors are in Å<sup>2</sup>. RT calibration anchors are excluded from evaluation and do not share peptide sequences with the evaluation set. CCS uses no fitted calibration anchors. Methods within each dataset are evaluated on the same finite-prediction records and ordered to match Fig. 3a. Full empirical cumulative error distributions and stratified results are shown in Supplementary Fig. S6.

**Supplementary Table S6.** Fragment-intensity prediction performance across seven measured-spectrum collections.

| Collection | Model | Cosine similarity | Spectral-angle similarity |
|---|---|---|---|
| HeLa | UltraProt | **0.9768** ± 0.0442 | **0.8836** ± 0.0753 |
| HeLa | Prosit | 0.9352 ± 0.0778 | 0.7962 ± 0.1118 |
| HeLa | AlphaPeptDeep | 0.9469 ± 0.0566 | 0.8117 ± 0.0919 |
| Yeast | UltraProt | **0.9649** ± 0.0485 | **0.8469** ± 0.0747 |
| Yeast | Prosit | 0.8778 ± 0.1148 | 0.7079 ± 0.1341 |
| Yeast | AlphaPeptDeep | 0.9429 ± 0.0835 | 0.8170 ± 0.1199 |
| *C. elegans* | UltraProt | **0.9632** ± 0.0616 | **0.8533** ± 0.0955 |
| *C. elegans* | Prosit | 0.8865 ± 0.1101 | 0.7219 ± 0.1358 |
| *C. elegans* | AlphaPeptDeep | 0.9088 ± 0.1240 | 0.7778 ± 0.1676 |
| Plasma | UltraProt | **0.9748** ± 0.0485 | **0.8798** ± 0.0803 |
| Plasma | Prosit | 0.9359 ± 0.0788 | 0.7986 ± 0.1137 |
| Plasma | AlphaPeptDeep | 0.9371 ± 0.0672 | 0.7960 ± 0.1030 |
| Mouse | UltraProt | **0.9493** ± 0.0757 | **0.8233** ± 0.1055 |
| Mouse | Prosit | 0.8852 ± 0.1182 | 0.7227 ± 0.1425 |
| Mouse | AlphaPeptDeep | 0.8848 ± 0.1394 | 0.7378 ± 0.1720 |
| Human | UltraProt | **0.9616** ± 0.0652 | **0.8493** ± 0.0961 |
| Human | Prosit | 0.9016 ± 0.1046 | 0.7436 ± 0.1307 |
| Human | AlphaPeptDeep | 0.9269 ± 0.1103 | 0.7998 ± 0.1478 |
| Human CSF | UltraProt | **0.9428** ± 0.0806 | **0.8102** ± 0.1089 |
| Human CSF | Prosit | 0.8998 ± 0.1088 | 0.7404 ± 0.1310 |
| Human CSF | AlphaPeptDeep | 0.9034 ± 0.1250 | 0.7577 ± 0.1530 |

Values are means ± standard deviations, reported to four decimal places, and correspond to Fig. 3b. Bold indicates the highest mean within each collection and metric. Spectral-angle similarity is 1 − 2 arccos(*c*)/*π*, where *c* is cosine similarity.

**Supplementary Table S7.** Spectral clustering at two error ceilings. All values are percentages.

|  | Error ceiling ≤ 1% |  |  | Error ceiling ≤ 5% |  |  |
| Method | Error | Coverage | Completeness | Error | Coverage | Completeness |
|---|---|---|---|---|---|---|
| UltraProt | 0.96 | 85.85 | 99.8 | 4.46 | 87.05 | 99.8 |
| GLEAMS | 0.97 | 77.41 | 97.9 | 4.80 | 85.53 | 99.4 |
| Falcon | 0.97 | 47.73 | 91.3 | 2.60 | 57.87 | 93.6 |
| MaRaCluster | 0.94 | 58.85 | 94.0 | 2.31 | 61.19 | 94.4 |
| Spectra-cluster | 0.47 | 52.00 | 94.1 | 4.48 | 61.28 | 95.6 |

For each method, the measured operating point with the greatest coverage at or below the error ceiling is reported; ties are resolved by lower error. Completeness is taken from the same point. No interpolation is used to select these values. Higher coverage and completeness indicate better performance.

**Supplementary Table S8.** Cohort-wide identification yields and scoring workflows for the HAP1 HLA-I benchmark (61 RAW files).

| Figure label | Scoring workflow | Human PSMs | Distinct peptides |
|---|---|---|---|
| UltraProt+ | Run-specific rescoring | 562,694 | 33,201 |
| UltraProt | Native search | 342,648 | 24,450 |
| MSFragger | Mokapot rescoring | 269,588 | 20,802 |
| Sage | Native top-1 scoring | 270,301 | 21,086 |

Human-mapped target PSMs pass *q* ≤ 0.01 independently within each RAW file. Distinct peptide counts are cohort unions after stripping variable modifications and merging I/L. Method labels correspond to Fig. 4b.

**Supplementary Table S9.**
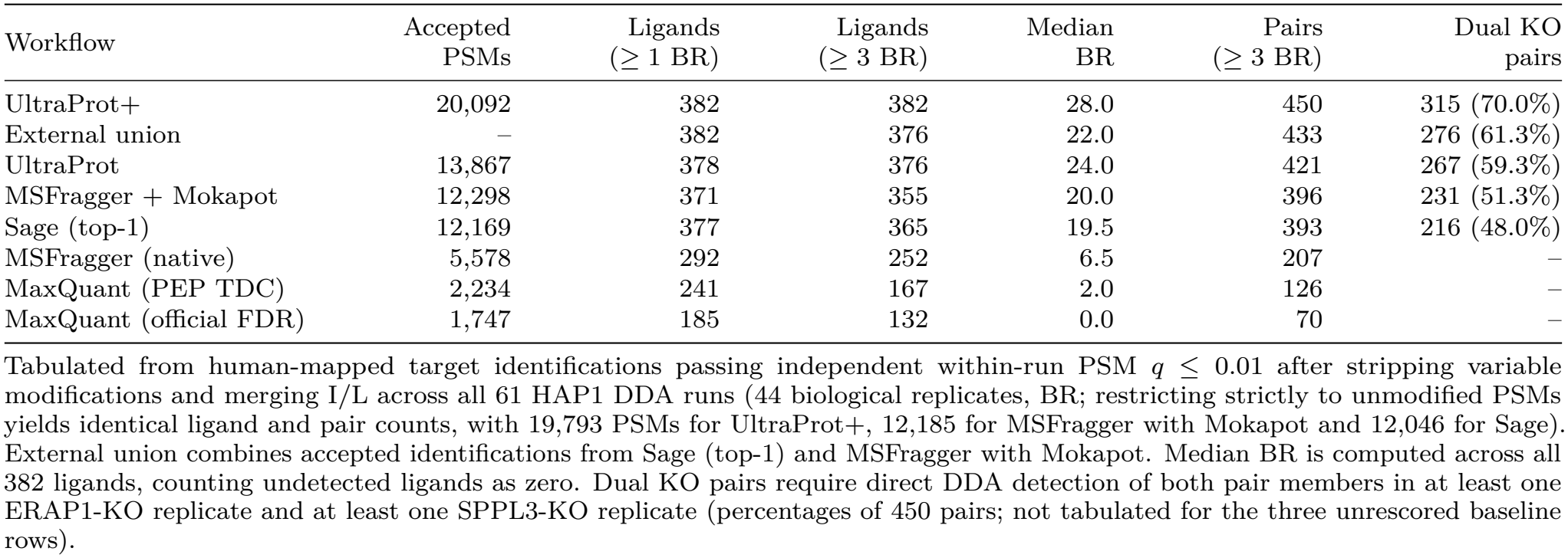
DDA sequence-support depth across the 382 distinct ligands in the 450 complete pairs (61 RAW files, 44 biological replicates).

**Supplementary Table S10.** Gastric cohort and sample mapping.

| Analysis population | RAW files | Biological scope |
|---|---|---|
| Regional benchmark (subset of normal mucosa) | 50 | 5 patients, 4 gastric regions |
| Normal regional gastric mucosa | 421 | 72 mapped tissues |
| Paired gastric cancer | 586 | 49 pairs, 98 mapped tissues |
| Unmapped public runs | 59 | Excluded from cohort analyses |
| Total deposited PXD011821 runs | 1,066 | 170 mapped tissues total |

Of the 1,066 RAW files in PXD011821, 421 map to 72 normal gastric mucosa samples and 586 to 98 tumor and adjacent tissue samples (170 samples in total). The 50-RAW regional benchmark draws from five patients within the normal mucosa collection. The 59 public runs lacking resolvable sample metadata are excluded from both regional and paired cohort analyses.

**Supplementary Table S11.**
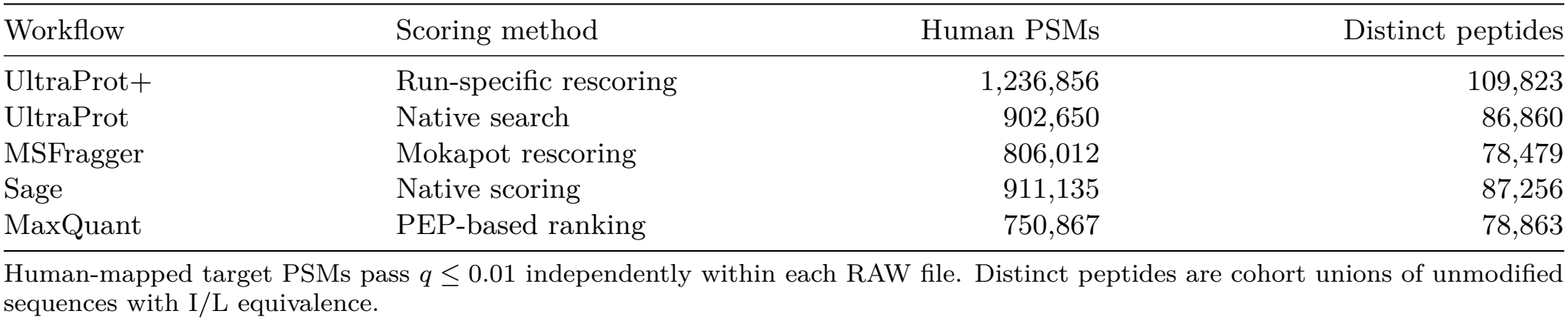
Gastric identification results and regional search yields (50 RAW files).

| Workflow | Scoring method | Human PSMs | Distinct peptides |
|---|---|---|---|
| UltraProt+ | Run-specific rescoring | 1,236,856 | 109,823 |
| UltraProt | Native search | 902,650 | 86,860 |
| MSFragger | Mokapot rescoring | 806,012 | 78,479 |
| Sage | Native scoring | 911,135 | 87,256 |
| MaxQuant | PEP-based ranking | 750,867 | 78,863 |

Human-mapped target PSMs pass *q* ≤ 0.01 independently within each RAW file. Distinct peptides are cohort unions of unmodified sequences with I/L equivalence.

**Supplementary Table S12.**
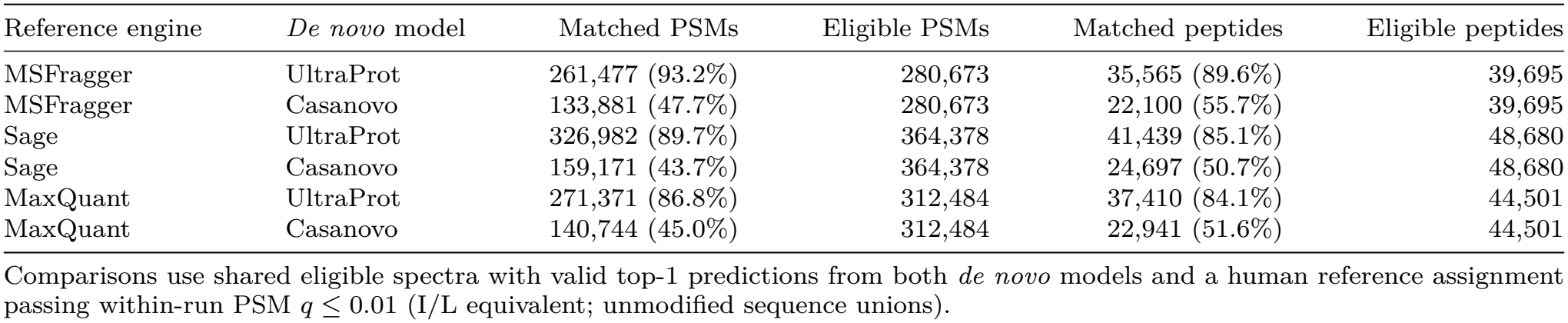
Gastric *de novo* sequencing concordance against three database search engines (50 RAW files).

| Reference engine | *De novo* model | Matched PSMs | Eligible PSMs | Matched peptides | Eligible peptides |
|---|---|---|---|---|---|
| MSFragger | UltraProt | 261,477 (93.2%) | 280,673 | 35,565 (89.6%) | 39,695 |
| MSFragger | Casanovo | 133,881 (47.7%) | 280,673 | 22,100 (55.7%) | 39,695 |
| Sage | UltraProt | 326,982 (89.7%) | 364,378 | 41,439 (85.1%) | 48,680 |
| Sage | Casanovo | 159,171 (43.7%) | 364,378 | 24,697 (50.7%) | 48,680 |
| MaxQuant | UltraProt | 271,371 (86.8%) | 312,484 | 37,410 (84.1%) | 44,501 |
| MaxQuant | Casanovo | 140,744 (45.0%) | 312,484 | 22,941 (51.6%) | 44,501 |

Comparisons use shared eligible spectra with valid top-1 predictions from both *de novo* models and a human reference assignment passing within-run PSM *q* ≤ 0.01 (I/L equivalent; unmodified sequence unions).

**Supplementary Table S13.**
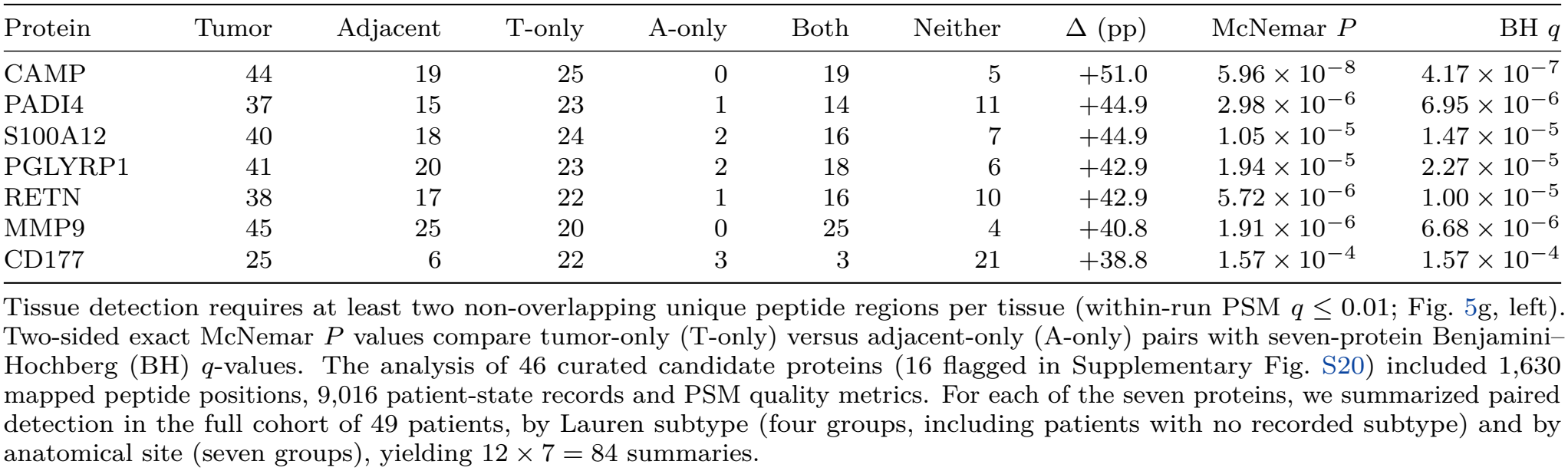
Paired UltraProt+ detection of the seven neutrophil-associated gastric proteins (49 matched pairs).

| Protein | Tumor | Adjacent | T-only | A-only | Both | Neither | Δ (pp) | McNemar *P* | BH *q* |
|---|---|---|---|---|---|---|---|---|---|
| CAMP | 44 | 19 | 25 | 0 | 19 | 5 | +51.0 | 5.96 × 10<sup>−8</sup> | 4.17 × 10<sup>−7</sup> |
| PADI4 | 37 | 15 | 23 | 1 | 14 | 11 | +44.9 | 2.98 × 10<sup>−6</sup> | 6.95 × 10<sup>−6</sup> |
| S100A12 | 40 | 18 | 24 | 2 | 16 | 7 | +44.9 | 1.05 × 10<sup>−5</sup> | 1.47 × 10<sup>−5</sup> |
| PGLYRP1 | 41 | 20 | 23 | 2 | 18 | 6 | +42.9 | 1.94 × 10<sup>−5</sup> | 2.27 × 10<sup>−5</sup> |
| RETN | 38 | 17 | 22 | 1 | 16 | 10 | +42.9 | 5.72 × 10<sup>−6</sup> | 1.00 × 10<sup>−5</sup> |
| MMP9 | 45 | 25 | 20 | 0 | 25 | 4 | +40.8 | 1.91 × 10<sup>−6</sup> | 6.68 × 10<sup>−6</sup> |
| CD177 | 25 | 6 | 22 | 3 | 3 | 21 | +38.8 | 1.57 × 10<sup>−4</sup> | 1.57 × 10<sup>−4</sup> |

Tissue detection requires at least two non-overlapping unique peptide regions per tissue (within-run PSM *q* ≤ 0.01; Fig. 5g, left). Two-sided exact McNemar *P* values compare tumor-only (T-only) versus adjacent-only (A-only) pairs with seven-protein Benjamini–Hochberg (BH) *q*-values. The analysis of 46 curated candidate proteins (16 flagged in Supplementary Fig. S20) included 1,630 mapped peptide positions, 9,016 patient-state records and PSM quality metrics. For each of the seven proteins, we summarized paired detection in the full cohort of 49 patients, by Lauren subtype (four groups, including patients with no recorded subtype) and by anatomical site (seven groups), yielding 12 × 7 = 84 summaries.

**Supplementary Table S14.** External gastric cohorts used for protein-level comparisons.

| Cohort | Assay | Markers | Pairs | Records and statistical summary |
|---|---|---|---|---|
| Shi et al. [48] | LC–MS/MS | All 7 | 194 | Paired protein matrix and floor sensitivity (169/194 panel median > 0; 59/76 all above 10<sup>−6</sup>) |
| Ge et al. [49] | LC–MS/MS | All 7 | 84 | Paired protein matrix and four-state detection coverage |
| Li et al. [45] | Tissue Olink | S100A12, PADI4 | 14 | Patient-level ΔNPX (S100A12 12/14, *P* = 0.0023, *q* = 0.0046; PADI4 11/14, *P* = 0.035, *q* = 0.035) |
| Shen et al. [46] | Tissue Olink | S100A12 | 100 | Enrolled pairs, group summary (adjacent 5.5 ± 1.3 versus tumor 6.4 ± 0.8 NPX, mean ± s.d., FDR = 6.75 × 10<sup>−6</sup>) |
| Kubben et al. [47] | Tissue ELISA | MMP9 | 81 | Group summary (mucosa 9.0 ± 0.9 versus tumor 24.7 ± 2.3 ng mg<sup>−1</sup> total protein, mean ± s.e.m., 2.74-fold, *P* ≤ 0.001) |

For the 14 pairs of tissue Olink profiles from Li et al. [45], we calculated *P* values using exact two-sided Wilcoxon signed-rank tests and *q*-values using the Benjamini–Hochberg procedure across the two tests. S100A12 is annotated as EN-RAGE in Shen et al. [46].

**Supplementary Fig. S1.**
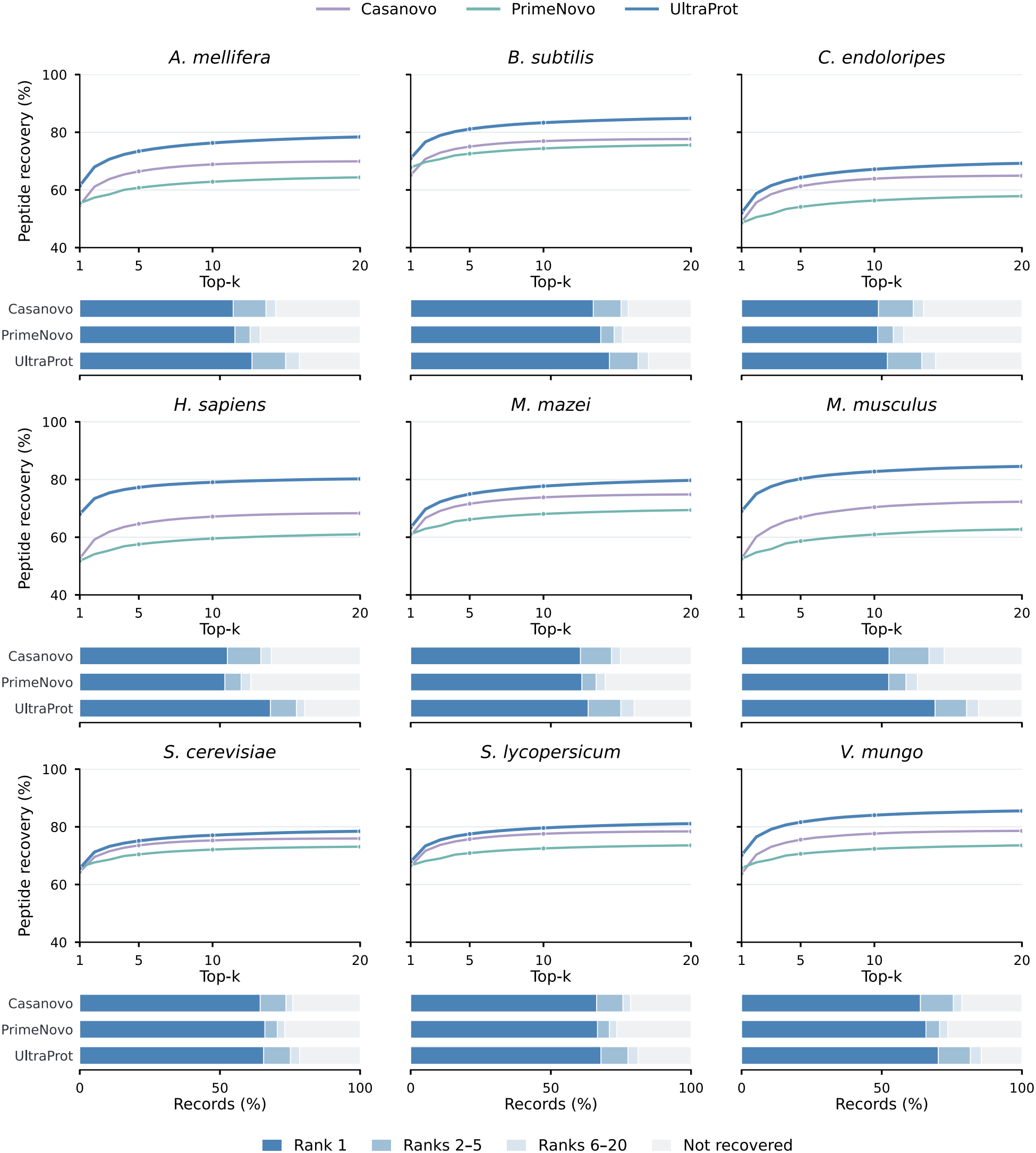
Species-resolved recovery and ranking of native peptide candidates. Each panel shows cumulative peptide recovery among the first *k* candidates (upper) and the position of the first matching peptide (lower). All nine species and the original top-20 candidate order are retained. Upper axes span 40–100%; lower bars represent all evaluated records, including unmatched references. Matching uses the full-peptide mass criteria in Supplementary Note 4. Evaluated populations are method-specific. The top-to-bottom method order in the lower panels is Casanovo, PrimeNovo and UltraProt.

**Supplementary Fig. S2.**
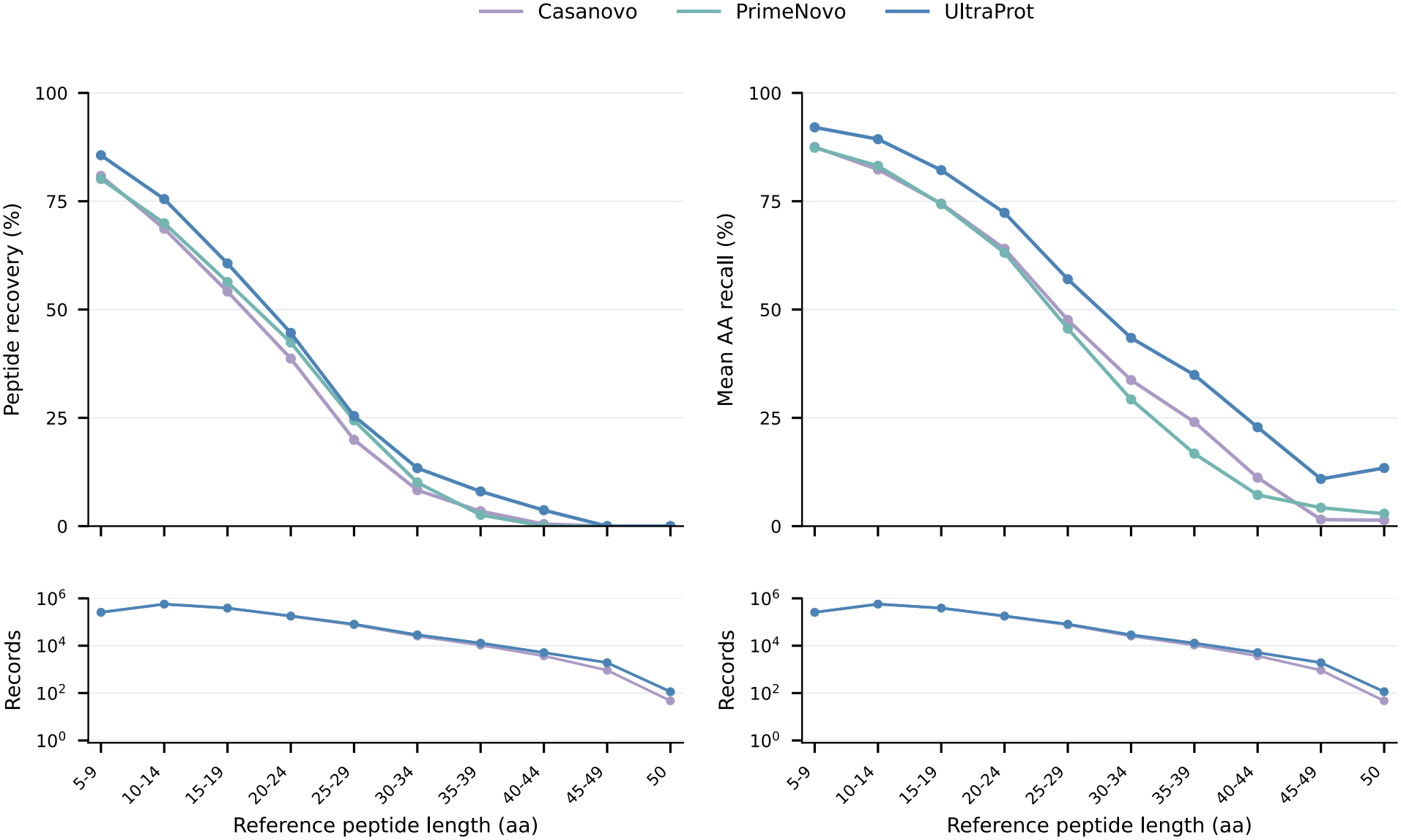
Length-stratified top-1 recovery on the nine-species benchmark. Upper panels show full-peptide recovery using mass-based matching and mean per-record amino-acid recall for Casanovo, PrimeNovo and UltraProt. Lower panels show the corresponding numbers of evaluated predictions on logarithmic axes. Top-1 predictions with original reference peptide lengths of 5–50 residues are included without filtering by confidence score. Reference lengths exclude modification annotations. Five-residue bins span 5–49 residues; the final bin contains peptides of exactly 50 residues.

**Supplementary Fig. S3.**
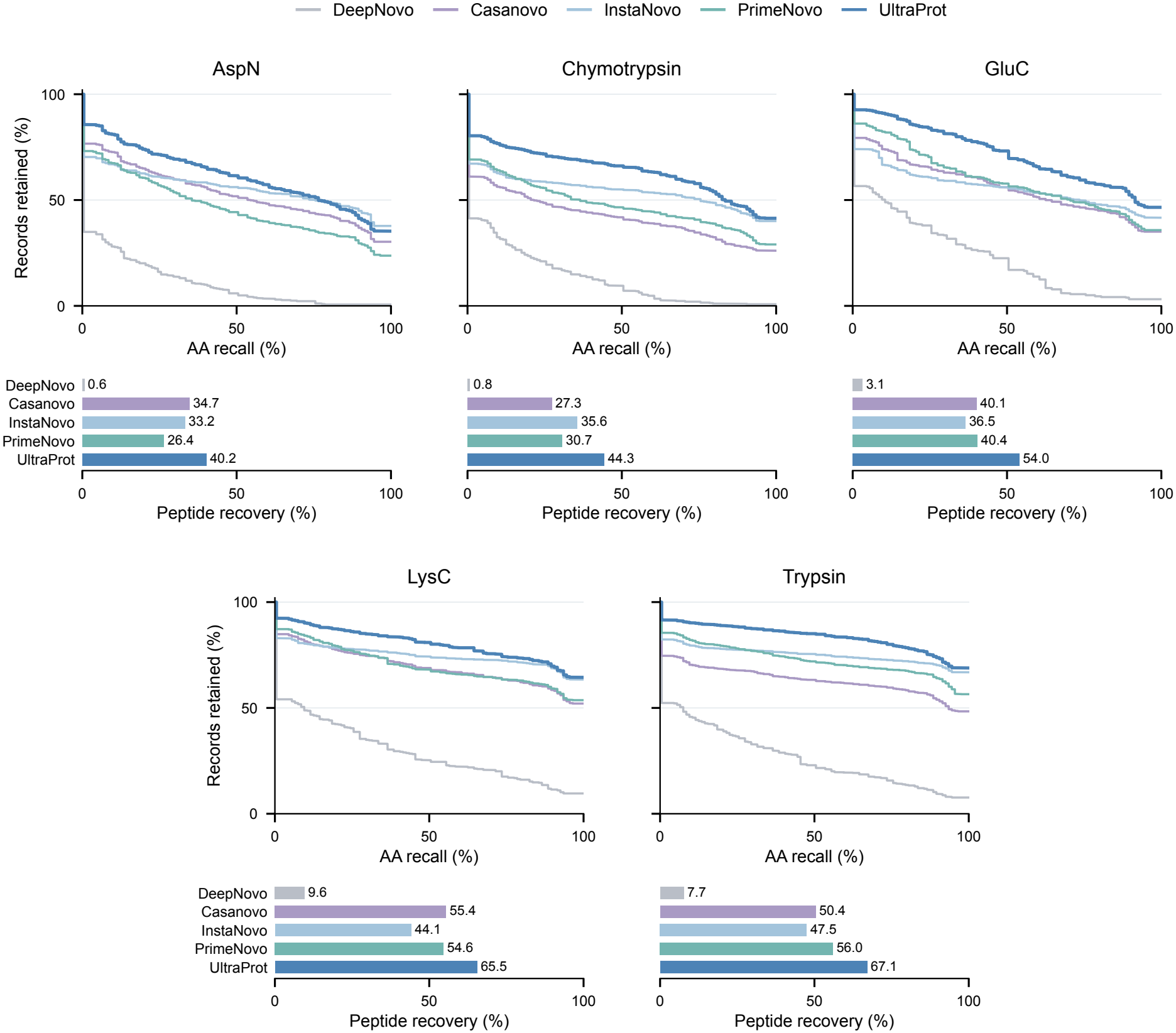
IgG1 heavy-chain recovery across five shared digestion conditions. Upper panels show the fraction of top-1 predictions at or above each amino-acid recall threshold; lower panels show top-1 full-peptide recovery using mass-based matching on MSV000079801 digests (beam width five; evaluated spectrum counts in Supplementary Note 4). Amino-acid recall is grouped into percentage bins. These enzyme-resolved summaries match the trypsin and other-enzyme aggregates in Fig. 2e.

**Supplementary Fig. S4.**
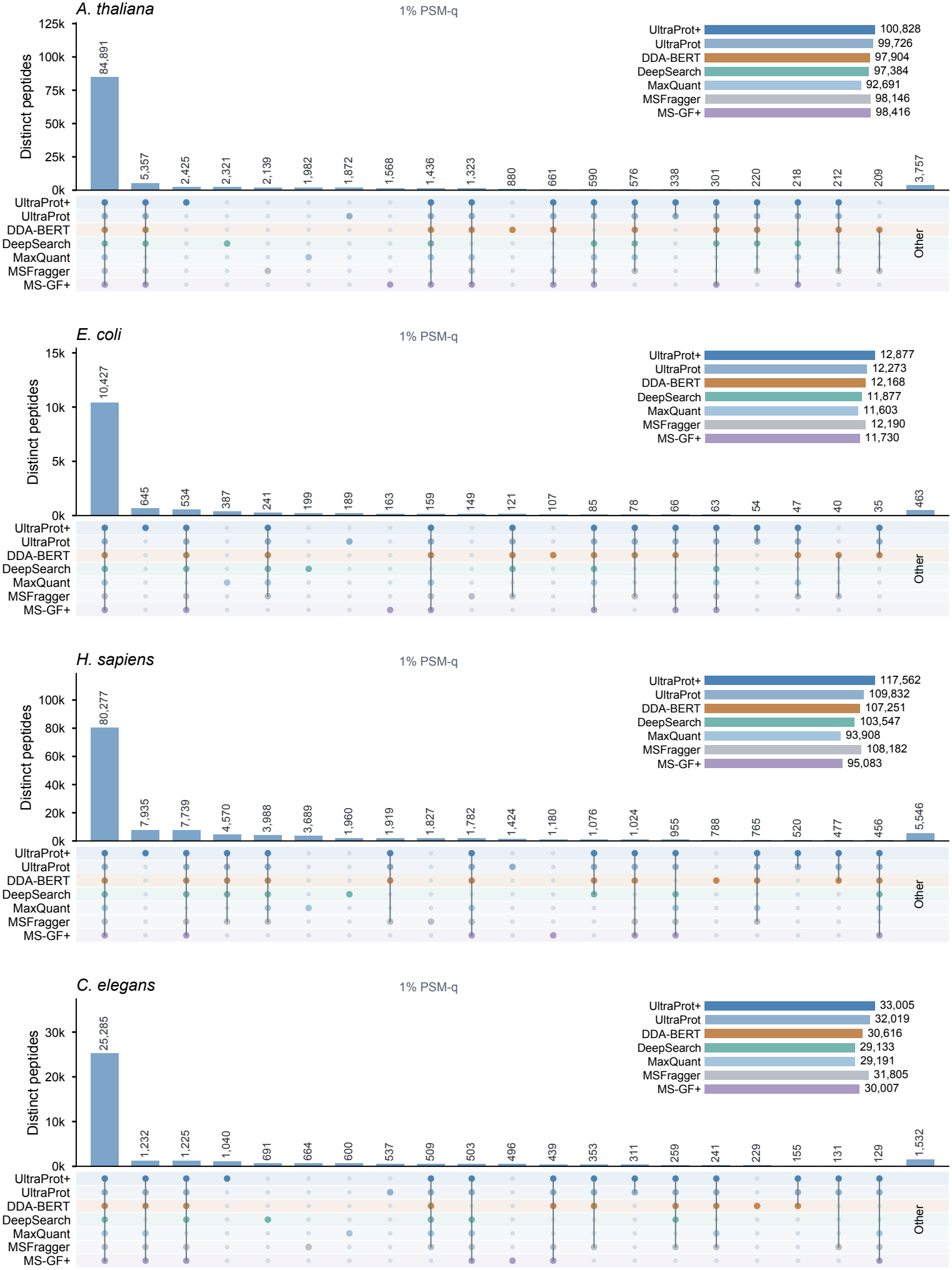
Peptide identifications by species for the seven database search workflows in **Fig. 2f**. UpSet plots compare UltraProt+, UltraProt, DDA-BERT, DeepSearch, MaxQuant, MSFragger and MS-GF+ within each species. Connected dots indicate membership, vertical bars show mutually exclusive intersection sizes, and inset horizontal bars give method totals. The 20 largest intersections are displayed for each species; the remaining intersections are summed as Other. Peptides are distinct unmodified sequences with I/L equivalence after species-level PSM *q ≤* 0.01 filtering.

**Supplementary Fig. S5.**
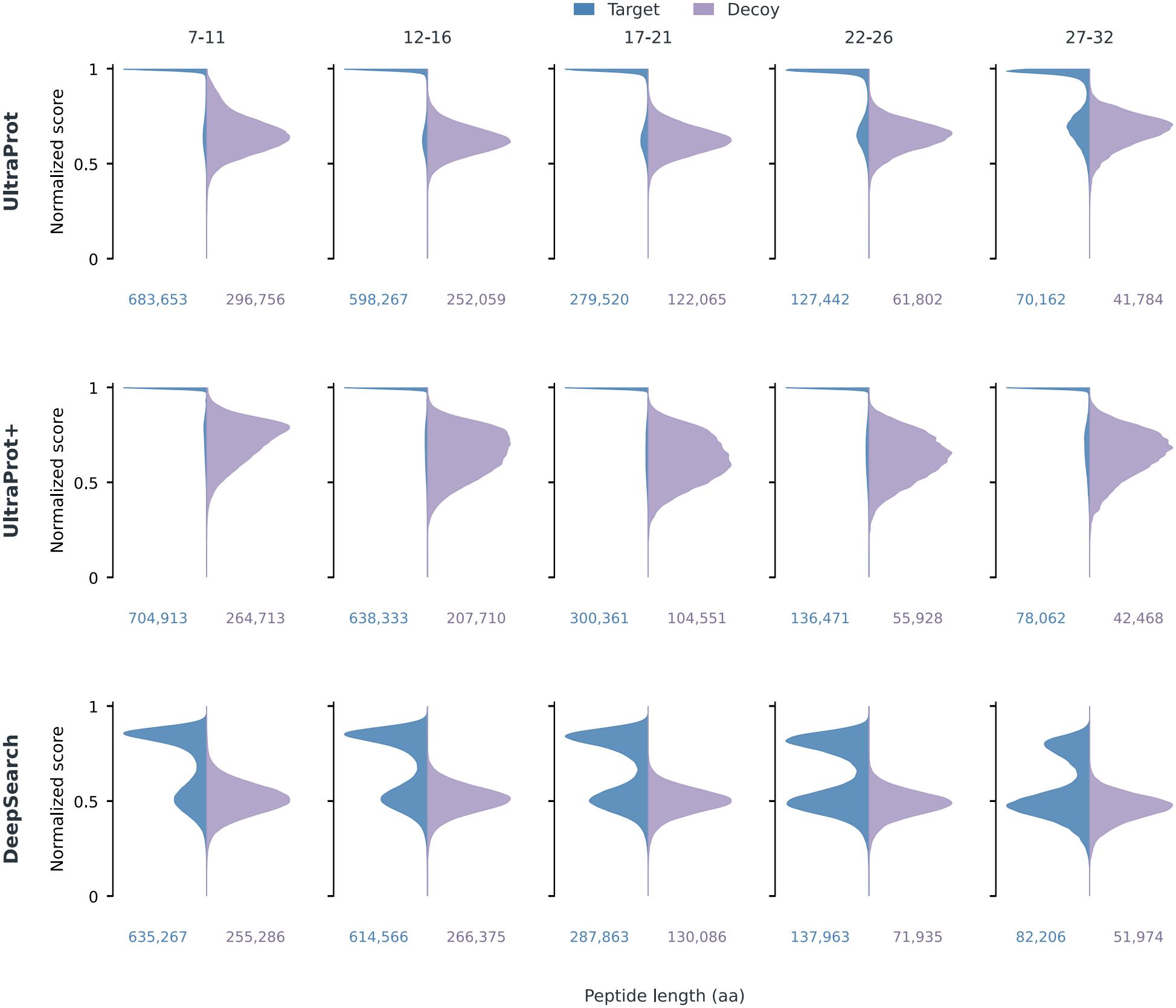
Target and decoy score distributions across peptide lengths. Rows show UltraProt, UltraProt+ and DeepSearch across the 97-RAW benchmark before FDR filtering. The UltraProt and DeepSearch distributions correspond to Fig. 2h. Scores are min–max scaled within each method using all target and decoy winners. Blue left halves show targets and purple right halves show decoys; labels give record counts. Distributions use 180 bins and Gaussian smoothing with a standard deviation of 1.3 bins, with each half independently normalized to its maximum width.

**Supplementary Fig. S6.**
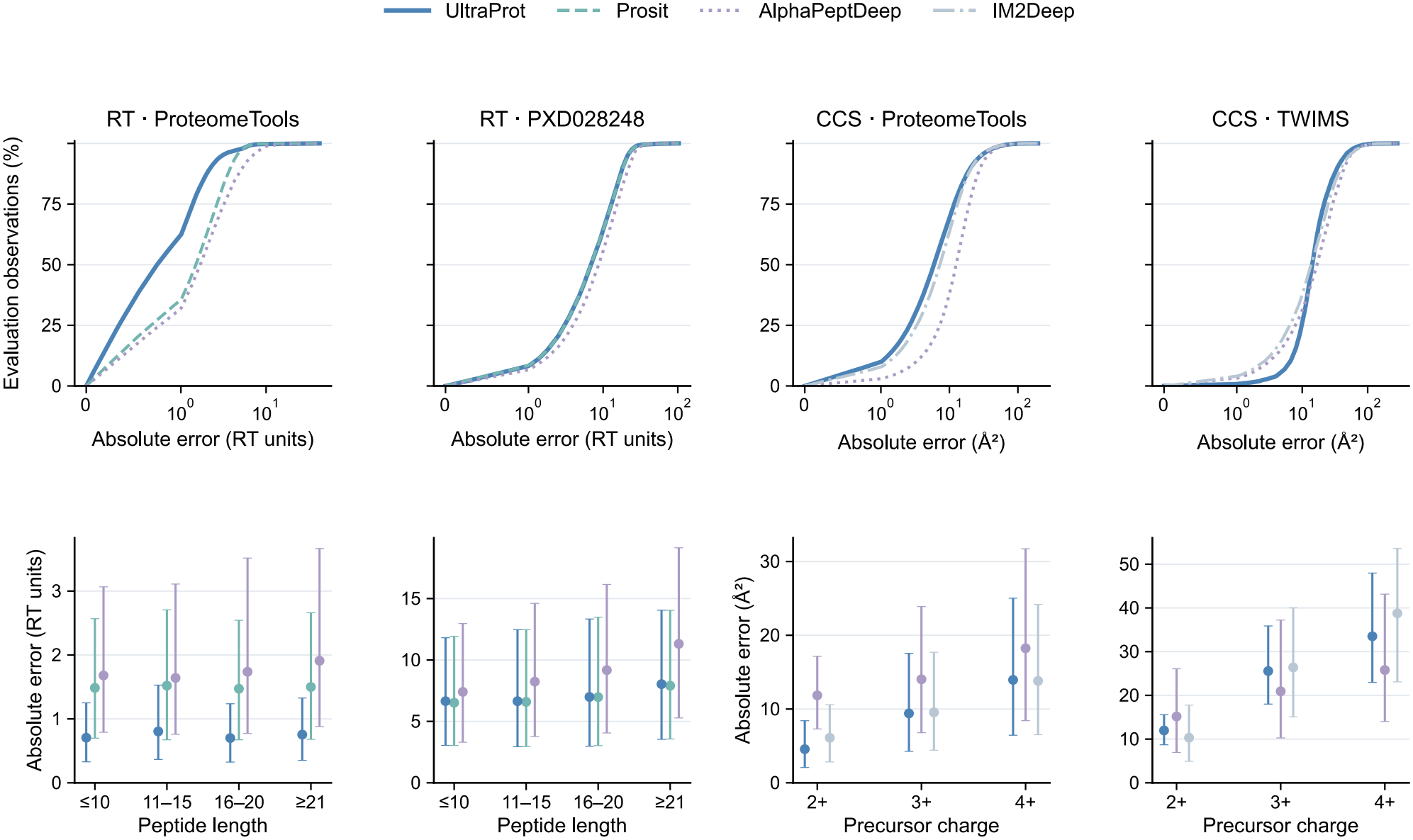
Error distributions and stratified property-prediction performance. Upper row, empirical cumulative distributions of absolute prediction error for the four datasets in Fig. 3a. Each dataset uses records with finite predictions from all compared methods, without imputation. RT calibration uses shared peptide-disjoint anchors excluded from evaluation; CCS comparisons use charges 2^+^–4^+^. Lower row, median absolute error and interquartile range within RT peptide-length or CCS precursor-charge strata. Intervals describe empirical dispersion. Sample and anchor counts, MAE, RMSE and the 90th percentile of absolute error are listed in Supplementary Table S5.

**Supplementary Fig. S7.**
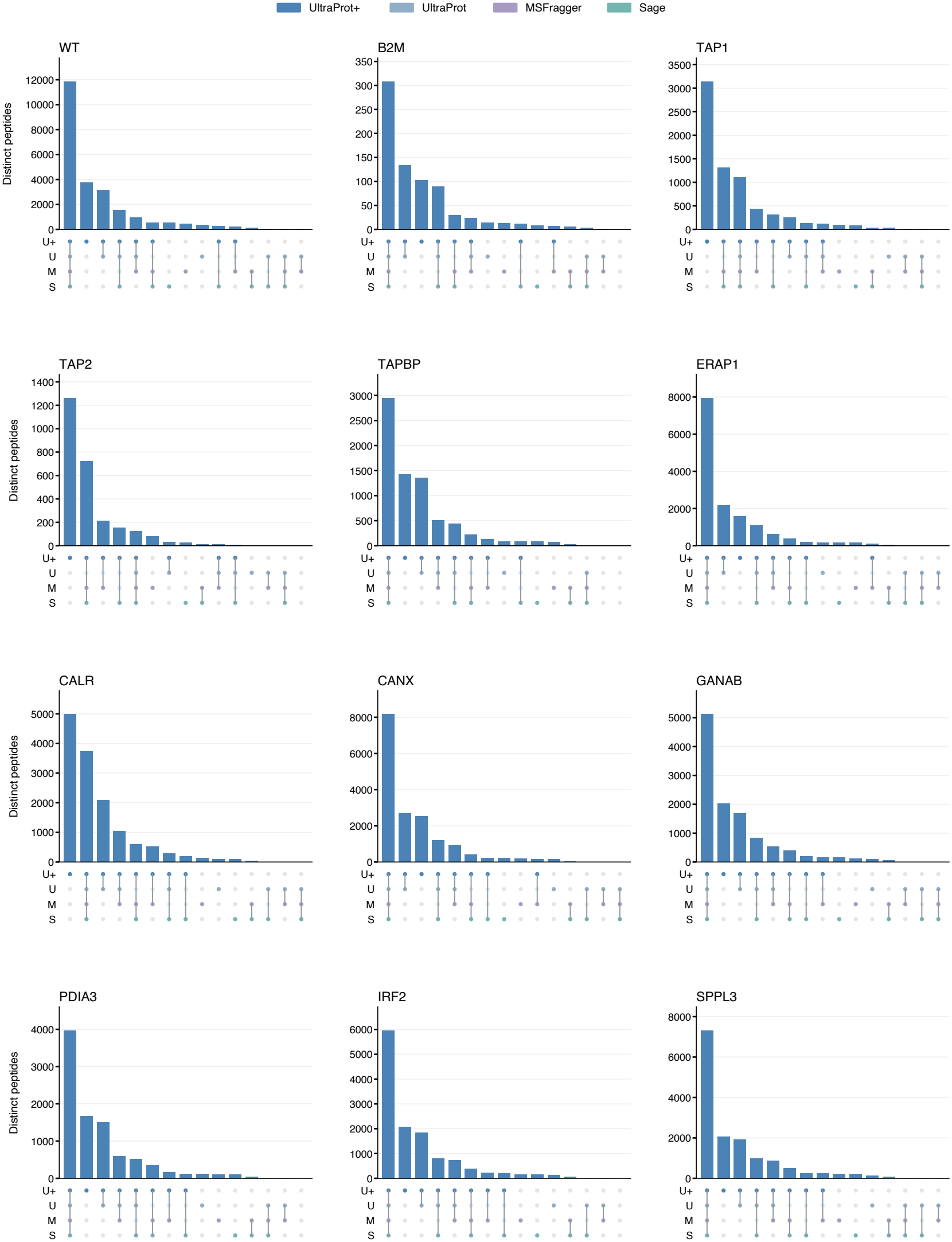
Identification overlap across HAP1 perturbation conditions. Condition-specific intersections of human-mapped unmodified peptides identified by UltraProt+, UltraProt, MSFragger and Sage after independent per-RAW PSM *q ≤* 0.01 filtering. Peptide counts merge I/L and pool biological replicates within each condition. Bars give intersection sizes and connected dots indicate workflow membership. Intersections are ordered separately within each condition.

**Supplementary Fig. S8.**
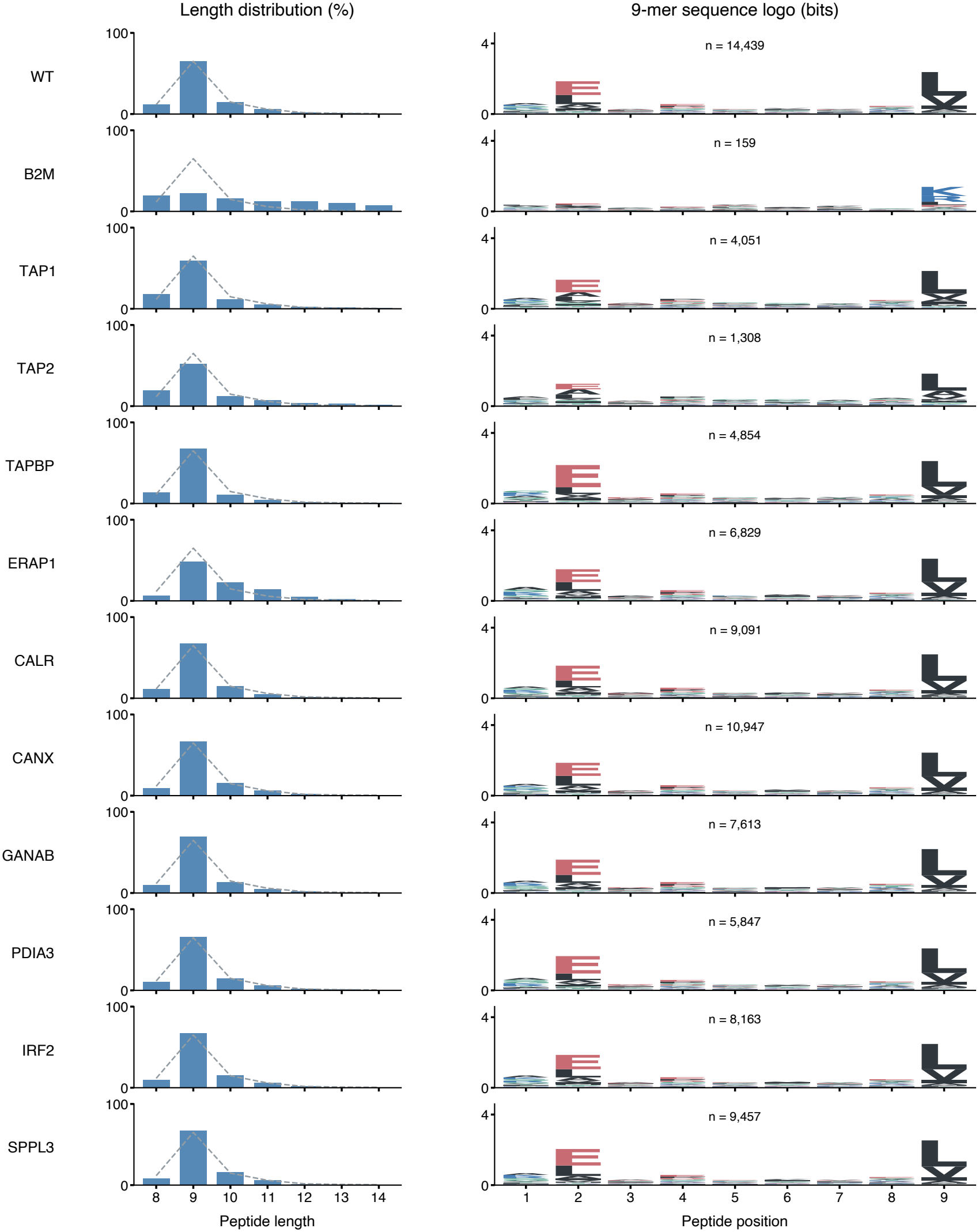
Peptide length and sequence composition across WT and KO conditions. Left, length distributions of human-mapped UltraProt+ peptides accepted at per-RAW PSM *q ≤* 0.01 and pooled within each condition with I/L equivalence; the dashed curve denotes WT. Right, sequence logos for observed I/L-resolved nine-residue peptides without predicted-HLA stratification. Values of *n* denote distinct nine-mer sequences within each condition (for example, *n* = 14,439 in WT and *n* = 159 in B2M KO). Letter heights show information content against a uniform 20-amino-acid background with small-sample correction, and colors distinguish amino-acid physicochemical classes. Each sequence is counted once per condition.

**Supplementary Fig. S9.**
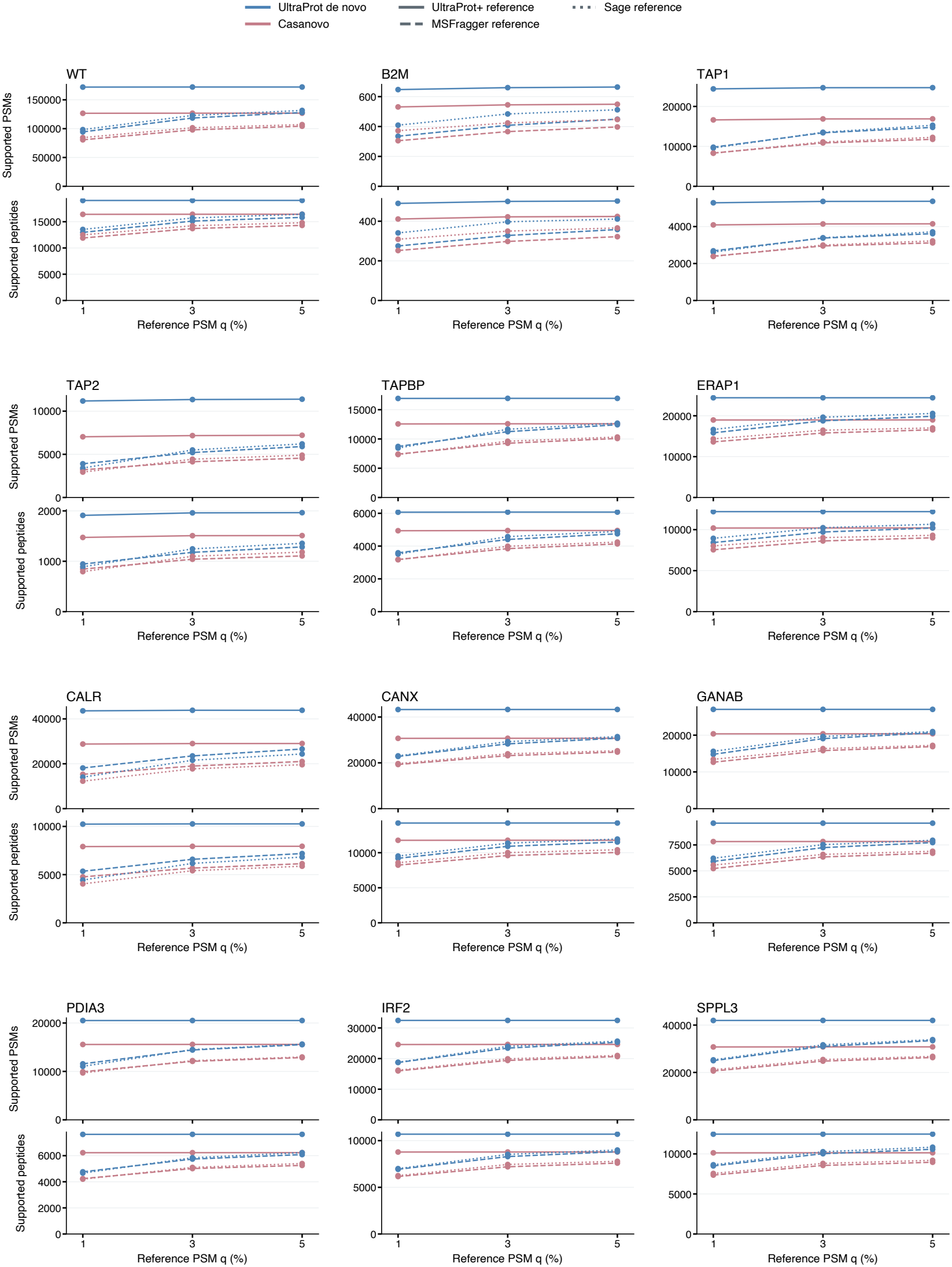
Search-supported *de novo* predictions across HAP1 conditions. Upper panels show supported PSMs and lower panels show distinct supported peptides for UltraProt *de novo* and Casanovo. The horizontal axis gives reference PSM *q*-value thresholds of 1%, 3% and 5%, estimated independently within each RAW file for UltraProt+, MSFragger and Sage (MSFragger and Sage serve as independent references, whereas UltraProt+ incorporates the decoder’s teacher-forced score). All shared eligible spectra with valid top-1 predictions from both sequencing models are included. Support requires I/L-equivalent sequence agreement with the search assignment; peptide counts merge I/L within each condition.

**Supplementary Fig. S10.**
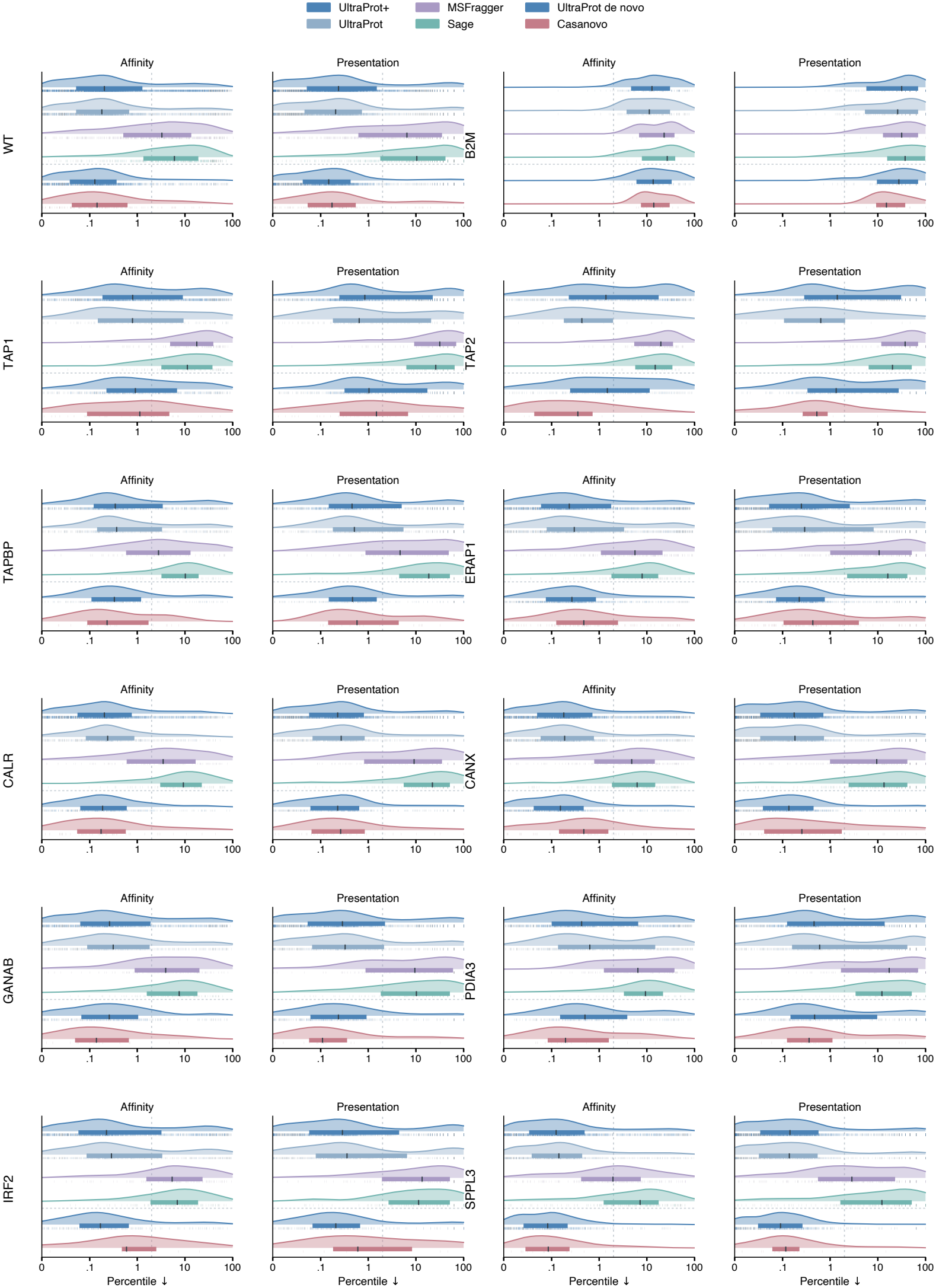
HLA prediction support across perturbation conditions. Affinity and presentation percentile distributions for the method-exclusive peptide sets in Fig. 4d, intersected with accepted detections in each condition. UltraProt+ and UltraProt exclusivity is defined against MSFragger and Sage; *de novo* exclusivity compares the two search-supported, proteome-mapped sets. Set membership uses I/L equivalence, while HLA predictions retain observed I/L-resolved sequences. Rainclouds show density, individual observations, medians and interquartile ranges. Lower percentiles indicate stronger predicted compatibility on an arcsinh(percentile*/*0.02) axis.

**Supplementary Fig. S11.**
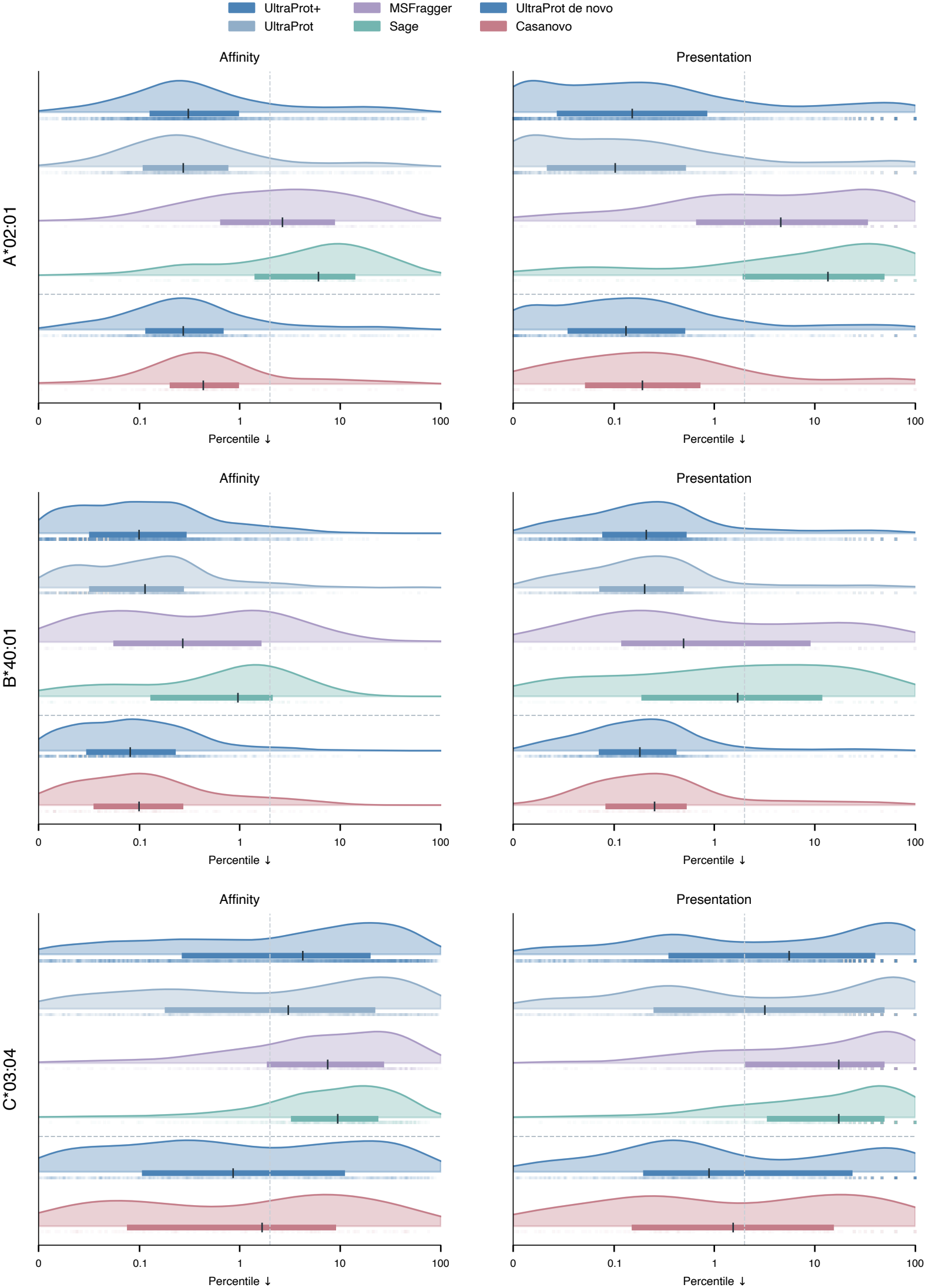
HLA-stratified affinity and presentation predictions. The exclusive sets in Supplementary Fig. S10 are stratified by the allele with the highest predicted presentation score among HLA-A*02:01, HLA-B*40:01 and HLA-C*03:04. Affinity and presentation percentiles come from that allele and retain observed I/L-resolved sequences. Densities, individual observations, medians and interquartile ranges describe the distributions.

**Supplementary Fig. S12.**
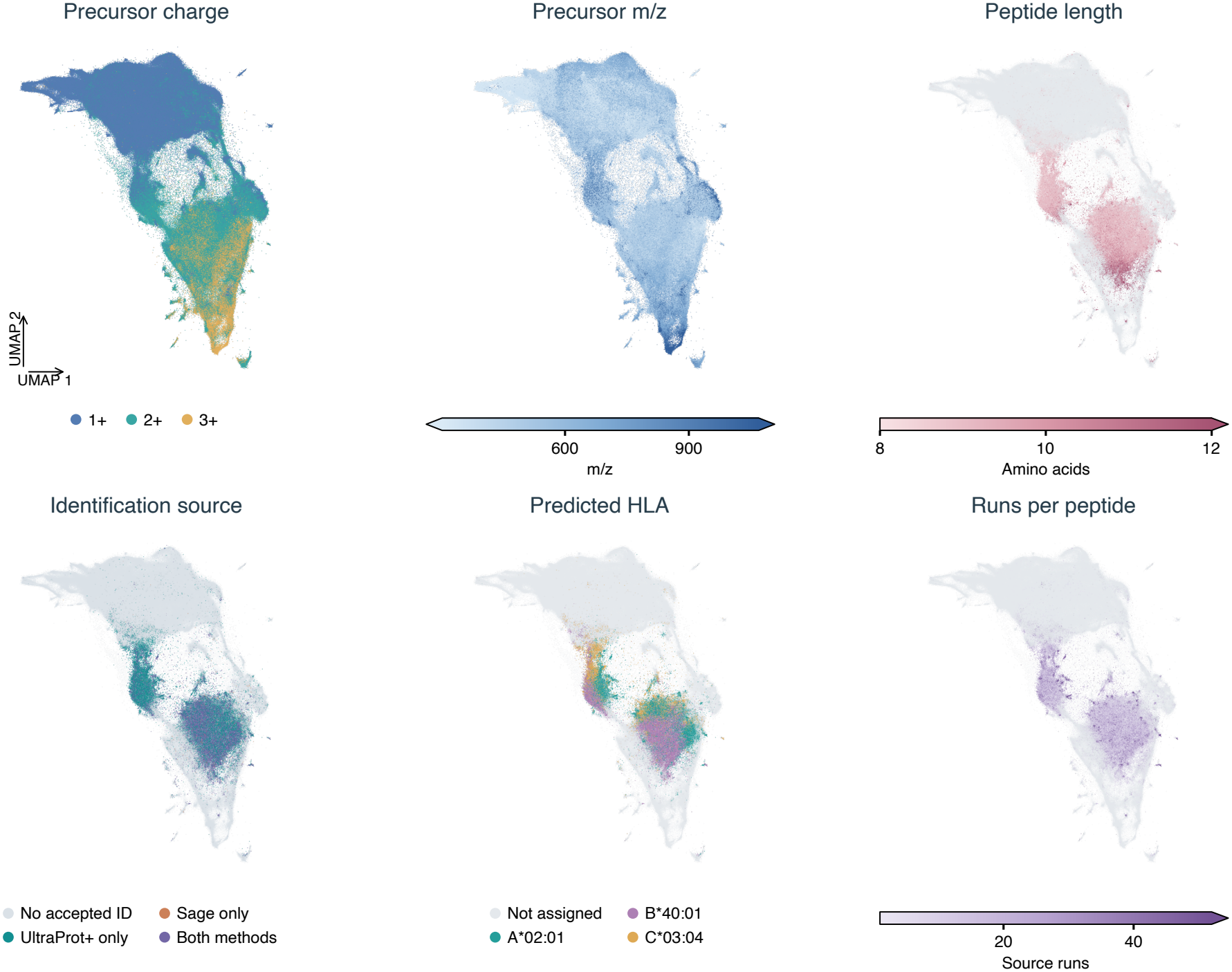
Immunopeptidome spectral embedding attributes. Each point represents one of 1,499,031 tandem mass spectra from 61 HAP1 runs. Top row, precursor charge, precursor *m/z* and accepted peptide length. Bottom row, identification source, predicted HLA assignment and number of source runs detecting the accepted peptide. Identification annotations use human-target UltraProt+ and Sage assignments after independent per-RAW PSM *q ≤* 0.01 filtering. Peptide length and HLA predictions retain the actual accepted sequence; UltraProt+ supplies the annotation when both workflows identify a spectrum. Run recurrence counts distinct source runs per unmodified, I/L-merged peptide. Predicted HLA is the lowest-affinity-percentile allele among HLA-A*02:01, HLA-B*40:01 and HLA-C*03:04 and is displayed when that percentile is *≤* 2. Coordinates use a label-blind PCA and UMAP fit on 100,000 spectra followed by projection, sharing full axis limits, marker sizes and randomized drawing order across panels. Continuous color scales span the 1st–99th percentiles, with tail values clipped to endpoint colors and missing annotations shown in neutral colors.

**Supplementary Fig. S13.**
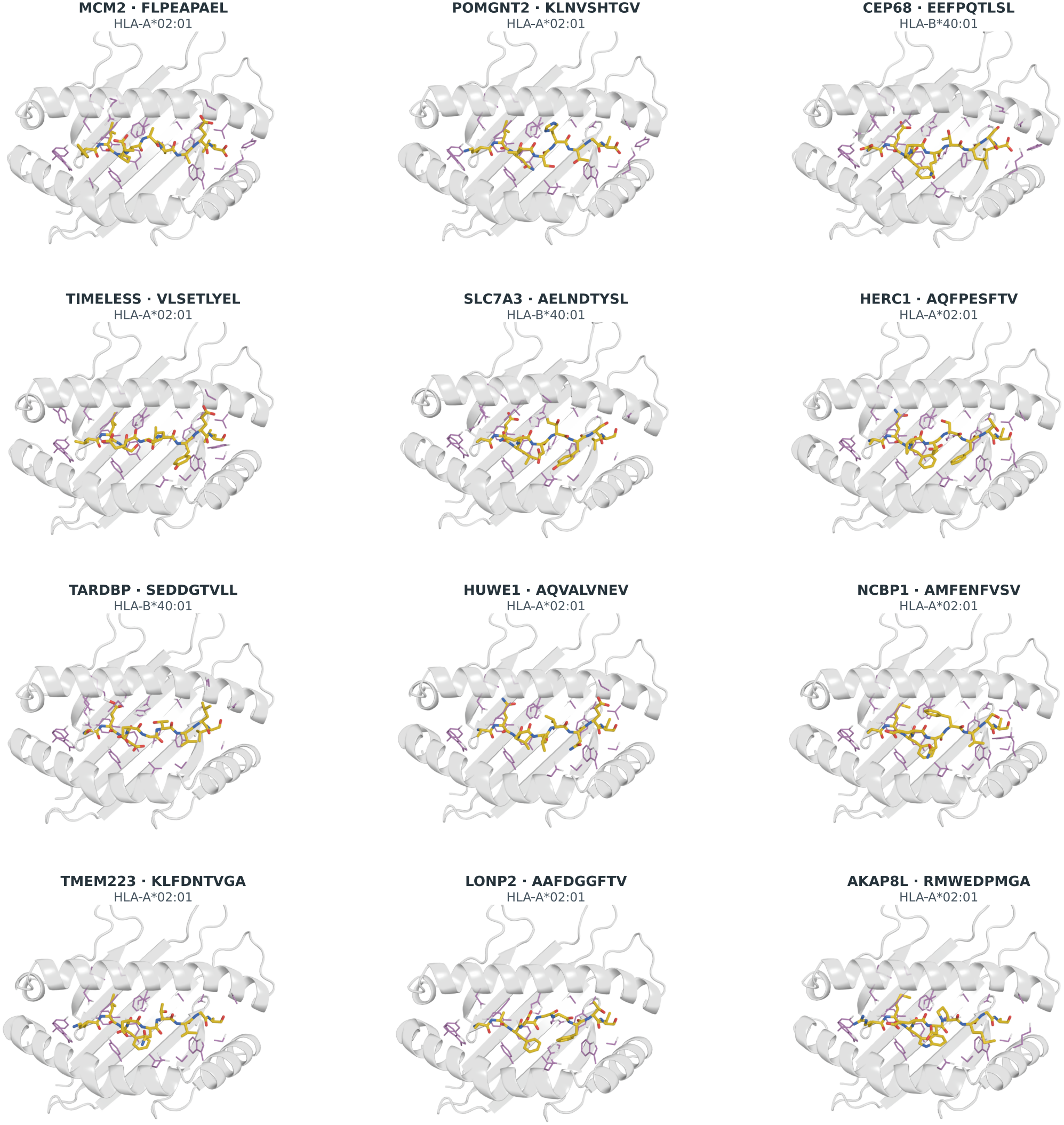
Predicted peptide–HLA complexes for twelve candidate ligands. PMGen AlphaFold binding-groove views for twelve selected nine-residue candidate ligands [39]. Labels identify the source protein, peptide sequence and modeled HLA allele. The twelve candidates are MCM2, POMGNT2, CEP68, TIMELESS, SLC7A3, HERC1, TARDBP, HUWE1, NCBP1, TMEM223, LONP2 and AKAP8L.

**Supplementary Fig. S14.**
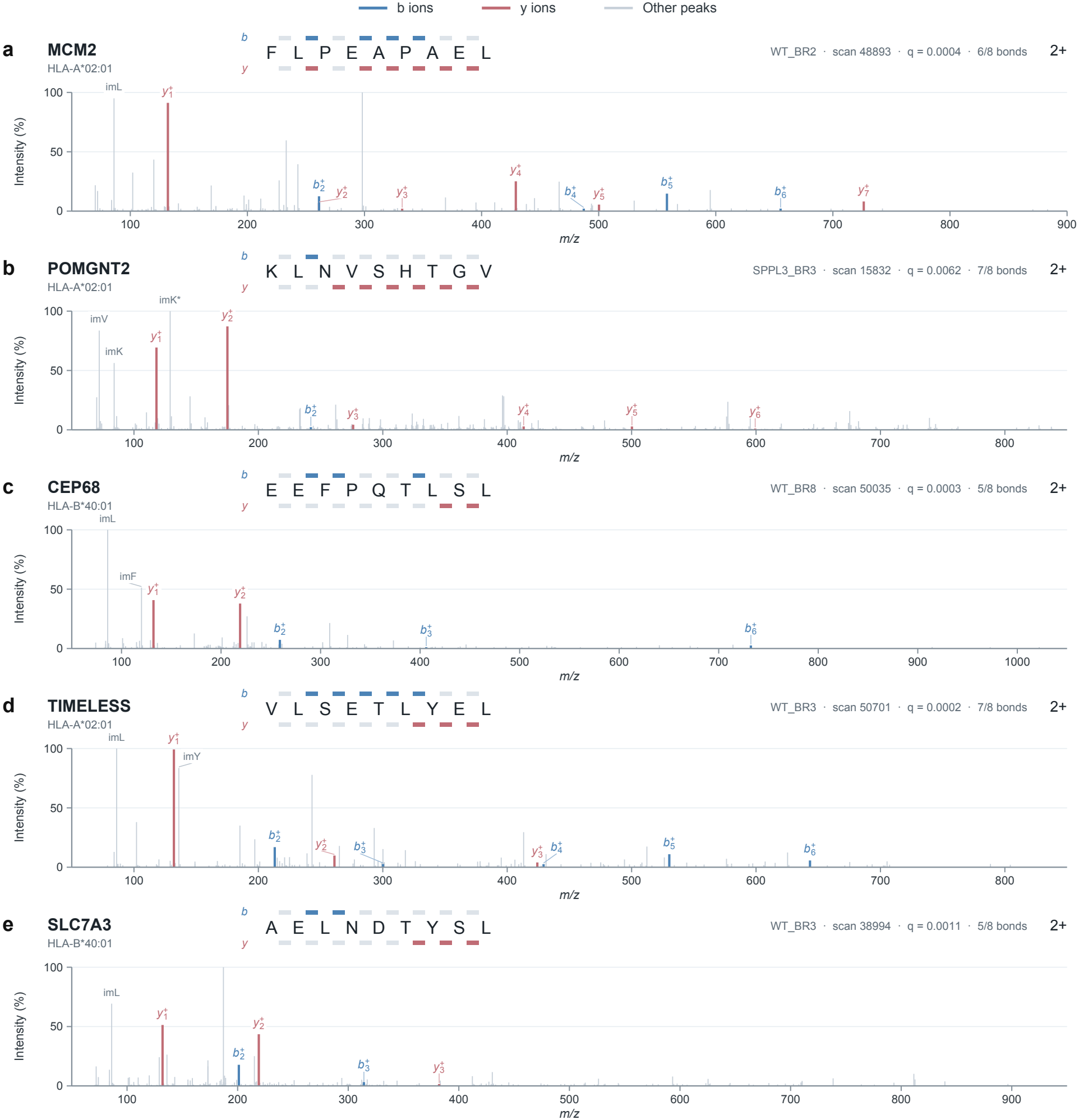
Measured tandem mass spectra of five candidate HLA-I ligands. Representative observed fragment spectra ordered to match Fig. 4e and Supplementary Fig. S13, showing **a**, MCM2 FLPEAPAEL (WT_BR2, scan 48893, *q* = 0.0004), **b**, POMGNT2 KLNVSHTGV (SPPL3_BR3, scan 15832, *q* = 0.0062), **c**, CEP68 EEFPQTLSL (WT_BR8, scan 50035, *q* = 0.0003), **d**, TIMELESS VLSETLYEL (WT_BR3, scan 50701, *q* = 0.0002) and **e**, SLC7A3 AELNDTYSL (WT_BR3, scan 38994, *q* = 0.0011). For each peptide, one doubly charged spectrum accepted by UltraProt+ (within-run PSM *q ≤* 0.01, preferring WT replicates when present) was selected by maximizing distinct covered backbone cleavage sites (*b*_2_–*b*_8_ and *y*_1_–*y*_8_ within *±*20 ppm at relative intensity *≥* 1%), breaking ties by matched ion count, matched intensity fraction and lowest PSM *q*-value. All measured peaks are retained on a linear 0–100% relative intensity scale. Theoretical ions were matched one-to-one by nearest mass within *±*20 ppm, excluding unstable unmodified 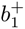 ions and restricting doubly charged fragments to ions of at least four residues containing a basic K, R or H residue; all 35 annotated backbone peaks across panels **a**–**e** are singly charged *b*^+^ (blue) or *y*^+^ (red) ions. Sequence strips above each spectrum mark detected *b*- and *y*-ion backbone cleavages. Dominant sequence-resident immonium-related ions (relative intensity *≥* 50%, *±*20 ppm) are noted in gray without coloring as backbone fragments, including deaminated Lys at *m/z* 84.08 (imK) and cyclic Lys at *m/z* 129.10 (imK*, isobaric with 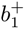) in panel **b**.

**Supplementary Fig. S15.**
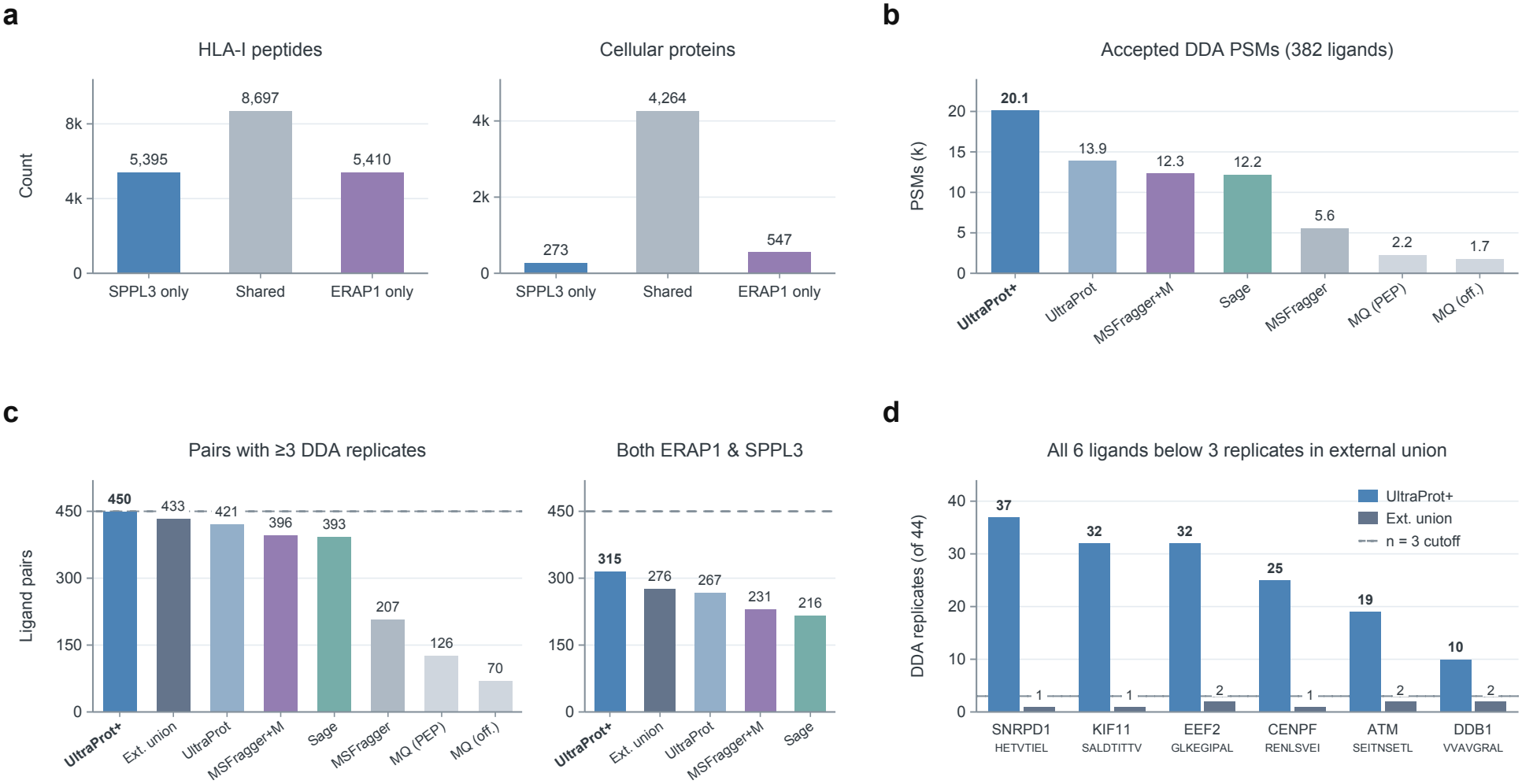
Repertoire detection overlap and DDA sequence-support depth across the 450 quantified ligand pairs. **a**, Shared and condition-specific detections in SPPL3- and ERAP1-knockout HAP1 cells for UltraProt+ DDA human HLA-I peptides (left, I/L-merged, within-run PSM *q ≤* 0.01; 14,092 and 14,107 total, 8,697 shared) and published whole-cell MaxLFQ proteins detected in at least two biological replicates per condition (right, 4,264 shared of 5,084 total [36]). **b**, Total accepted DDA PSMs (in thousands) across the 382 distinct ligands forming the 450 complete pairs (61 DDA runs, 44 biological replicates, within-run PSM *q ≤* 0.01, stripping variable modifications and merging I/L). **c**, Ligand pairs retaining at least three DDA biological replicates for both members (left) and pairs with direct DDA detection of both members in both ERAP1- and SPPL3-knockout cells (right; dashed line marks 450 total pairs). Ext. union combines accepted identifications from Sage (top-1) and MSFragger with Mokapot (MSFragger+M); MQ denotes MaxQuant with PEP target–decoy competition (PEP) or official native FDR (off.). **d**, DDA biological-replicate counts (of 44) for all six ligands (SNRPD1 HETVTIEL, KIF11 SALDTITTV, EEF2 GLKEGIPAL, CENPF RENLSVEI, ATM SEITNSETL and DDB1 VVAVGRAL) exceeding the three-replicate cutoff (dashed line) in UltraProt+ while remaining below three replicates in the external union.

**Supplementary Fig. S16.**
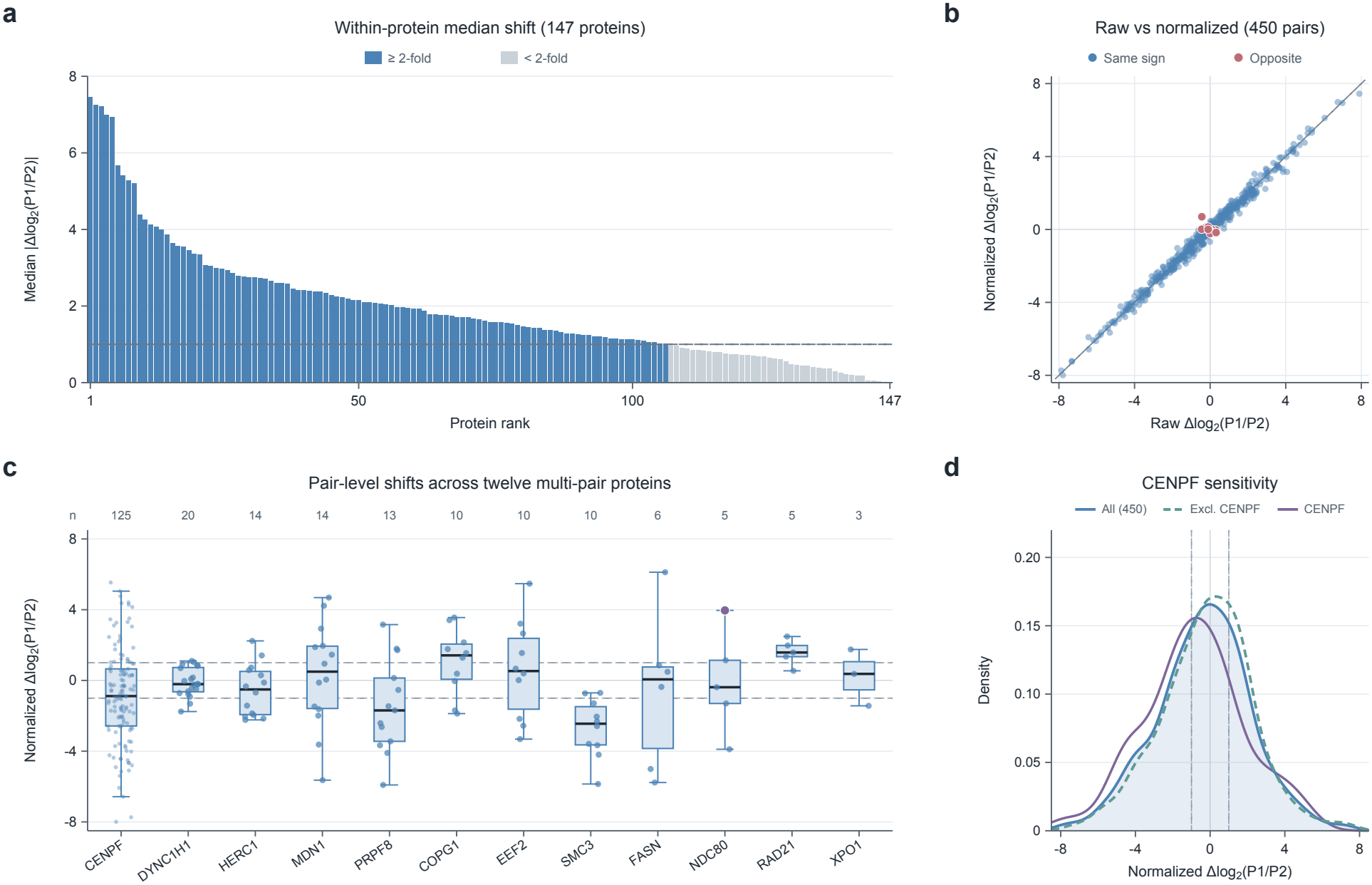
Within-protein ligand-ratio remodeling across 147 proteins and multi-pair sensitivity. **a**, All 147 source proteins ranked by within-protein median absolute shift |Δ log_2_(*P*_1_*/P*_2_)| (ERAP1 KO minus SPPL3 KO, normalized published DIA signals, upstream *P*_1_ over downstream *P*_2_); 106 of 147 proteins (72.1%, blue) reach at least twofold (|Δ*| ≥* 1, dashed line) and 41 remain below twofold (gray). **b**, Concordance between raw and normalized Δ log_2_(*P*_1_*/P*_2_) across all 450 complete ligand pairs (437 of 450 same sign, 97.1%, blue; 13 near-zero opposite-sign pairs, red; Pearson *r* = 0.995, Spearman *ρ* = 0.993; dashed line marks equality). **c**, Distribution of normalized Δ log_2_(*P*_1_*/P*_2_) across twelve multi-pair proteins ordered by complete-pair count (*n*, shown above each box), comprising six named examples (NDC80, CENPF, XPO1, RAD21, EEF2 and FASN) and six additional proteins chosen by complete-pair count with alphabetical tie-breaking (DYNC1H1, HERC1, MDN1, PRPF8, COPG1 and SMC3). Boxes span the interquartile range with median lines, whiskers extend to 1.5*×* the interquartile range, points show individual pairs (purple point in NDC80 marks the ALNEQIARL/GLNEEIARV pair at +3.96 in Fig. 4g) and dashed horizontal lines mark *±*1 (twofold). **d**, Kernel density estimates of signed normalized Δ log_2_(*P*_1_*/P*_2_) for all 450 pairs (301 at least twofold, 66.9%, median |Δ| = 1.58), the 325 pairs excluding CENPF (215 at least twofold, 66.2%, median |Δ| = 1.54) and the 125 CENPF pairs alone (86 at least twofold, 68.8%, median |Δ| = 1.76).

**Supplementary Fig. S17.**
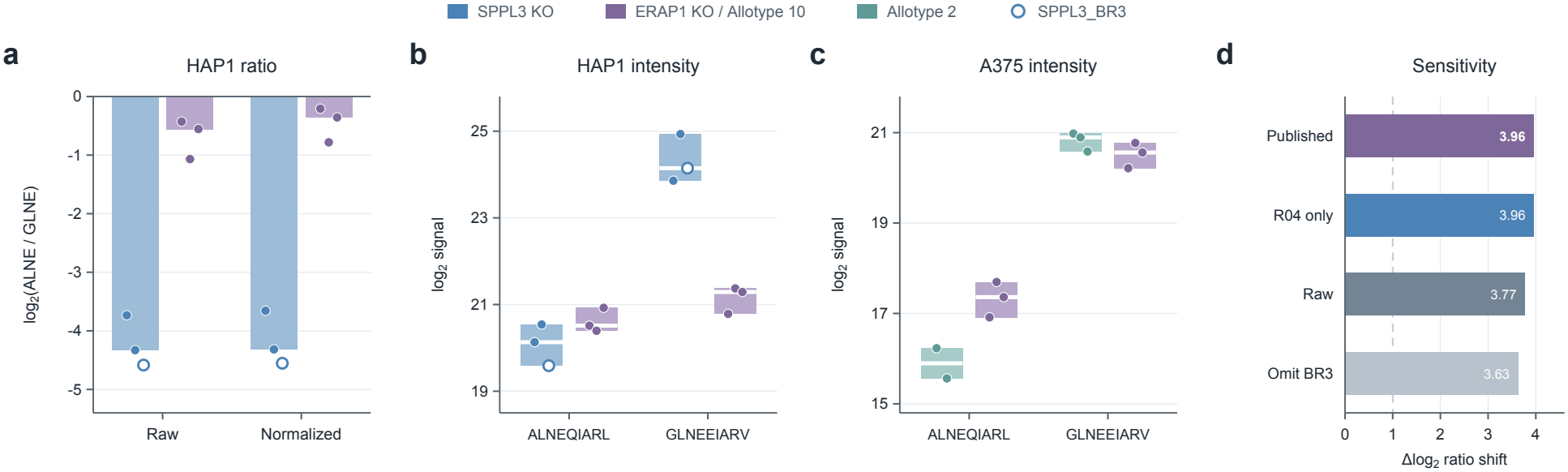
Quantitative normalization, absolute-signal and sensitivity checks for the NDC80 epitope pair. Supplementary controls accompanying Fig. 4g for ALNEQIARL (residues 274–282) and GLNEEIARV (residues 330–338 of UniProt O14777). **a**, Median raw and normalized log_2_(ALNEQIARL*/*GLNEEIARV) bars (points show biological replicates) in same-day SPPL3- and ERAP1-knockout HAP1 acquisitions (2020-12-11; median shift +3.774 raw versus +3.960 normalized). **b**, Absolute log_2_ normalized DIA precursor intensities for ALNEQIARL and GLNEEIARV in HAP1 (*n* = 3 biological replicates per condition; boxes span minimum to maximum with white median lines; open circles mark SPPL3_BR3; ERAP1 minus SPPL3 median shift +0.38 and *−*2.86). **c**, Absolute log_2_ precursor intensities in the independent melanoma A375 ERAP1-allotype cohort (allotype 2, *n* = 2 observed for ALNEQIARL with unit 3 undetected and *n* = 3 for GLNEEIARV; allotype 10, *n* = 3 for both; allotype 10 minus allotype 2 median shift +1.46 and *−*0.33 [42]). **d**, Sensitivity of the HAP1 ERAP1-minus-SPPL3 median Δ log_2_ ratio shift across the published normalized summary (+3.96, 15.6-fold), injection R04 alone for SPPL3_BR3 (+3.96, 15.6-fold), raw intensities (+3.77, 13.7-fold) and omitting SPPL3_BR3 entirely (*n* = 5 biological replicates, +3.63, 12.4-fold). Dashed line indicates a twofold shift.

**Supplementary Fig. S18.**
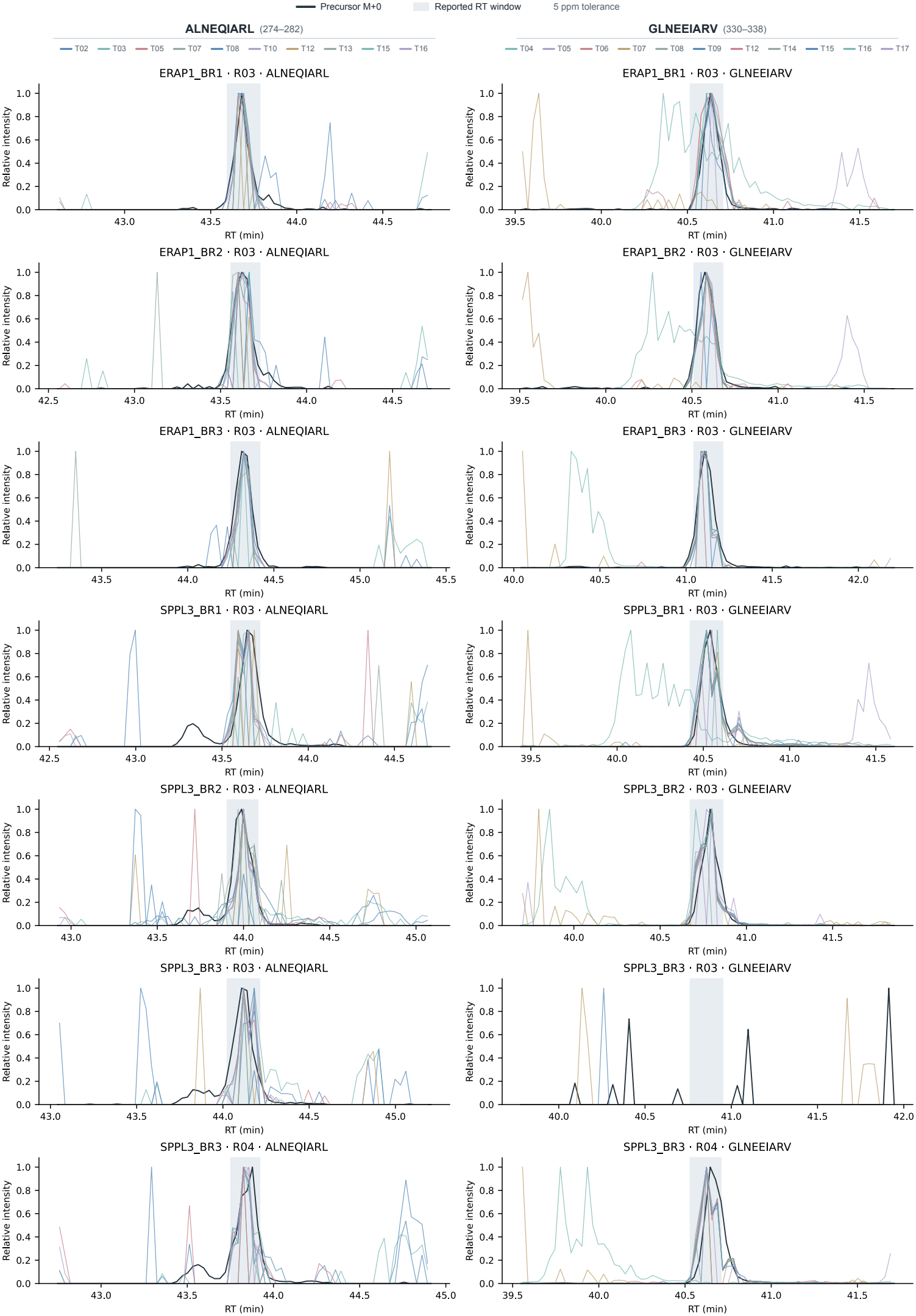
NDC80 precursor and fragment ion traces at 5 ppm mass tolerance. The two columns show ALNEQIARL (residues 274–282, left) and GLNEEIARV (residues 330–338, right) across seven DIA runs from six biological replicates (ERAP1 BR1–3 and SPPL3 BR1–3, including both technical injections R03 and R04 for SPPL3_BR3). External column headers identify precursor M+0 traces (dark curve), in-range library fragment transitions (colored curves) and reported retention-time windows (gray bands). All stored time points are plotted, with each trace normalized to its own maximum for peak-shape inspection rather than abundance comparison. In SPPL3_BR3, GLNEEIARV showed no detectable peak within the reported retention-time window in injection R03, whereas injection R04 confirmed coeluting precursor and library-fragment peaks (13 of 15 transitions, cosine 0.994) in the same biological replicate. Extracting the same seven runs at 10 ppm mass tolerance reproduced identical peak profiles.

**Supplementary Fig. S19.**
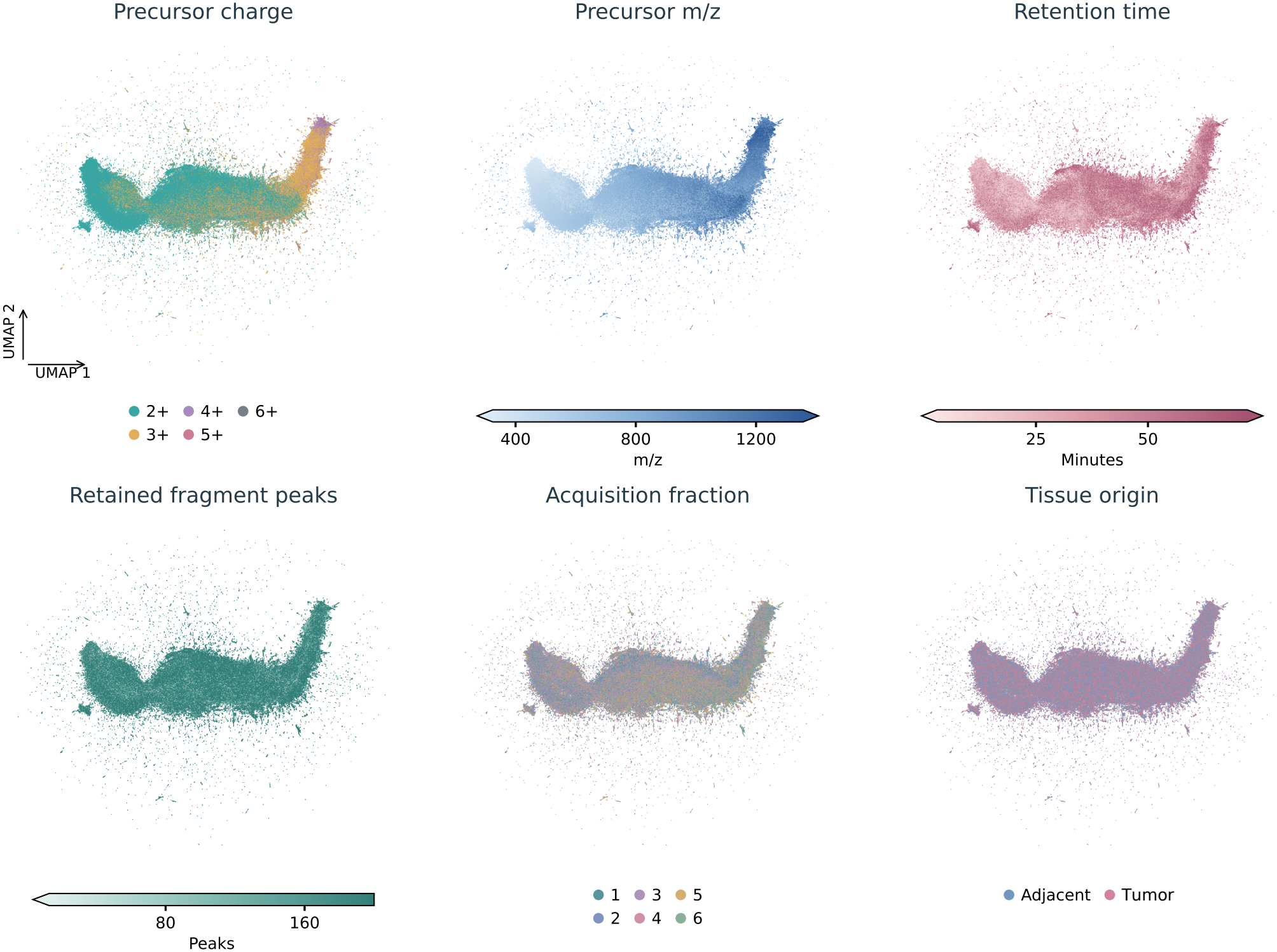
Gastric spectral embedding attributes across the paired clinical cohort. Each point represents one of 599,789 sampled tandem mass spectra from 586 RAW files spanning 49 paired patients and 98 tissues. Top row, precursor charge, precursor *m/z* and observed retention time (RT) in minutes. Bottom row, retained fragment-peak count (200-peak cap), acquisition fraction (1–6) and tissue origin (adjacent versus tumor). RT is matched to source records using charge and *m/z* checks without cross-run alignment. All panels share the same tissue-label-blind UMAP embedding coordinates, axis limits, marker sizes and randomized drawing order. Continuous color scales span the 1st–99th percentiles, with tail values clipped to endpoint colors.

**Supplementary Fig. S20.**
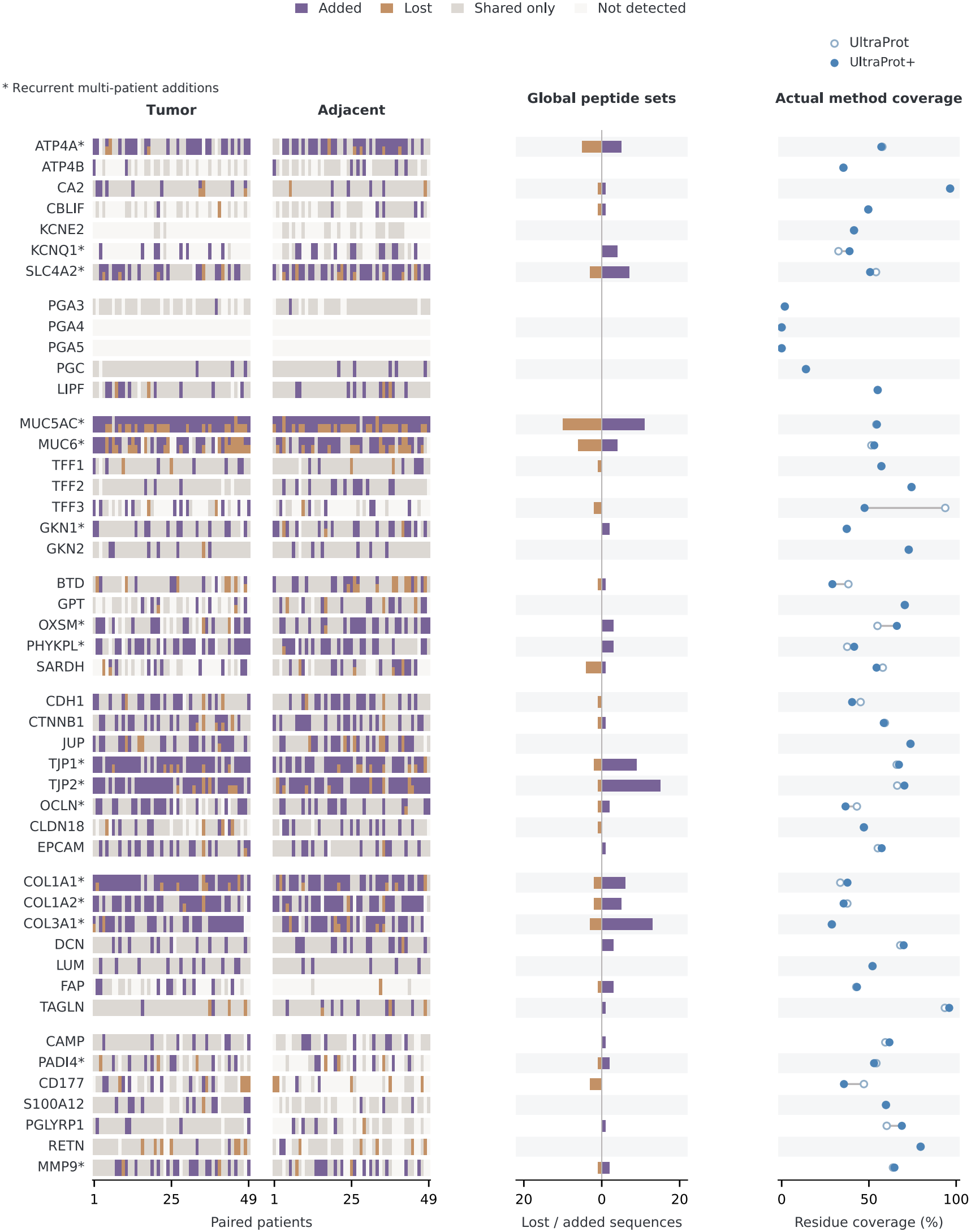
Complete gastric protein-candidate evidence. Left, patient-local peptide changes for all 46 curated gastric proteins across 49 paired patients, using peptide identifications that map specifically to their source proteins. Columns preserve patient identity across tissues. Solid purple and solid brown cells indicate additions only and losses only, respectively; split halves indicate concurrent additions and losses; gray denotes shared peptides only, and white denotes no mapped detection. Asterisks identify 16 proteins, each with at least two cohort-wide added sequences and at least one addition detected in at least two patients. Middle, cohort-wide numbers of added and lost unmodified sequences relative to native UltraProt (108 added, 54 lost, net +54). Right, union-of-residues sequence coverage for native UltraProt (open circles) and UltraProt+ (filled circles). All panels share protein order.

**Supplementary Fig. S21.**
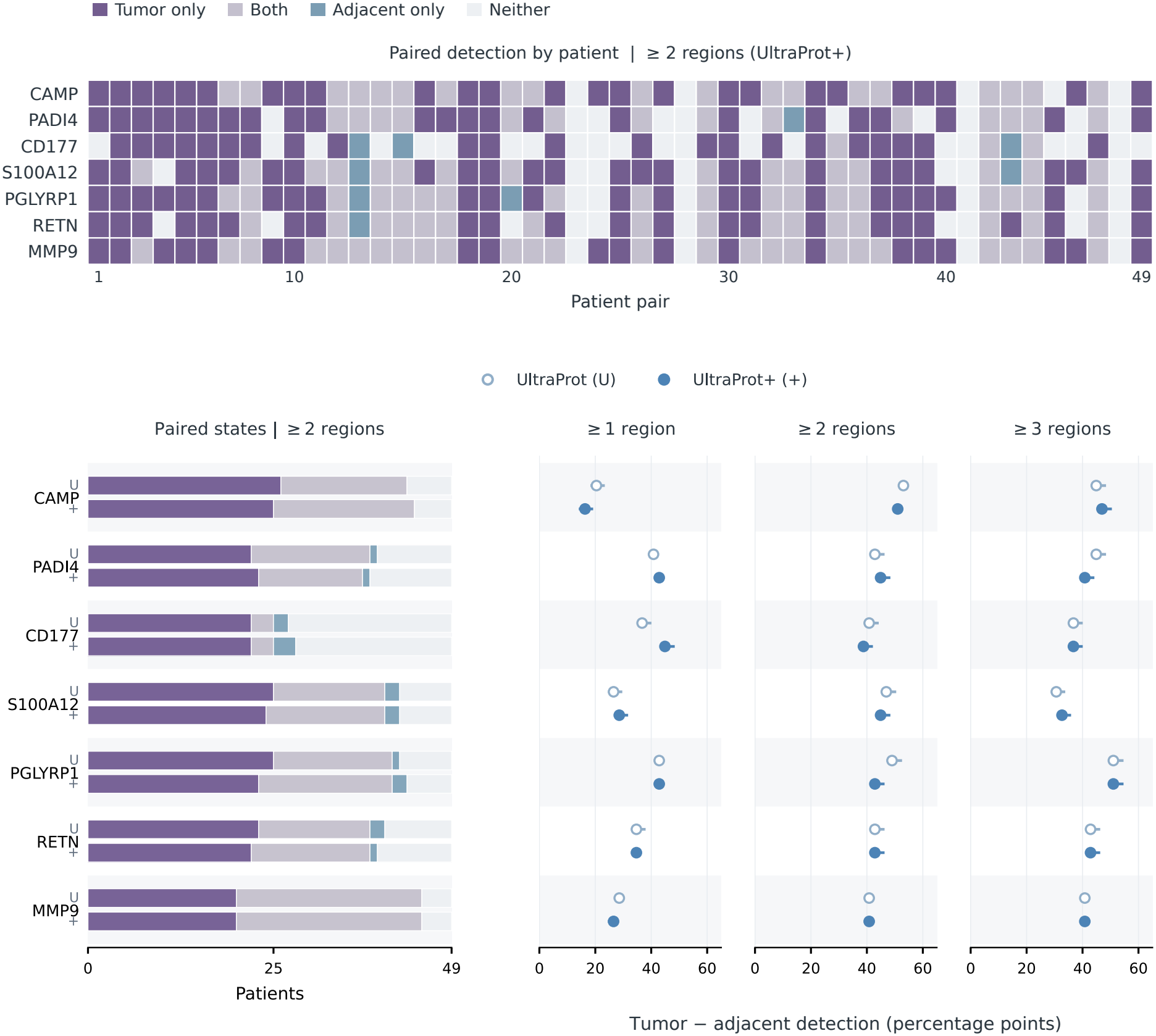
Paired detection states and sensitivity to peptide-region support. All panels align the seven neutrophil-associated proteins across 49 matched tumor and adjacent tissue pairs. Top, patient-resolved 7 *×* 49 UltraProt+ detection matrix at two or more non-overlapping unique peptide regions per tissue (columns preserve original patient-pair order). Bottom left, collapsed patient counts in each detection state comparing native UltraProt (U) and UltraProt+ (+). Bottom right, tumor-minus-adjacent detection prevalence at thresholds of one, two and three non-overlapping regions; open and filled circles show UltraProt and UltraProt+, and horizontal bars denote leave-one-patient-out ranges. Two-region UltraProt+ totals correspond to Fig. 5g (left).

**Supplementary Fig. S22.**
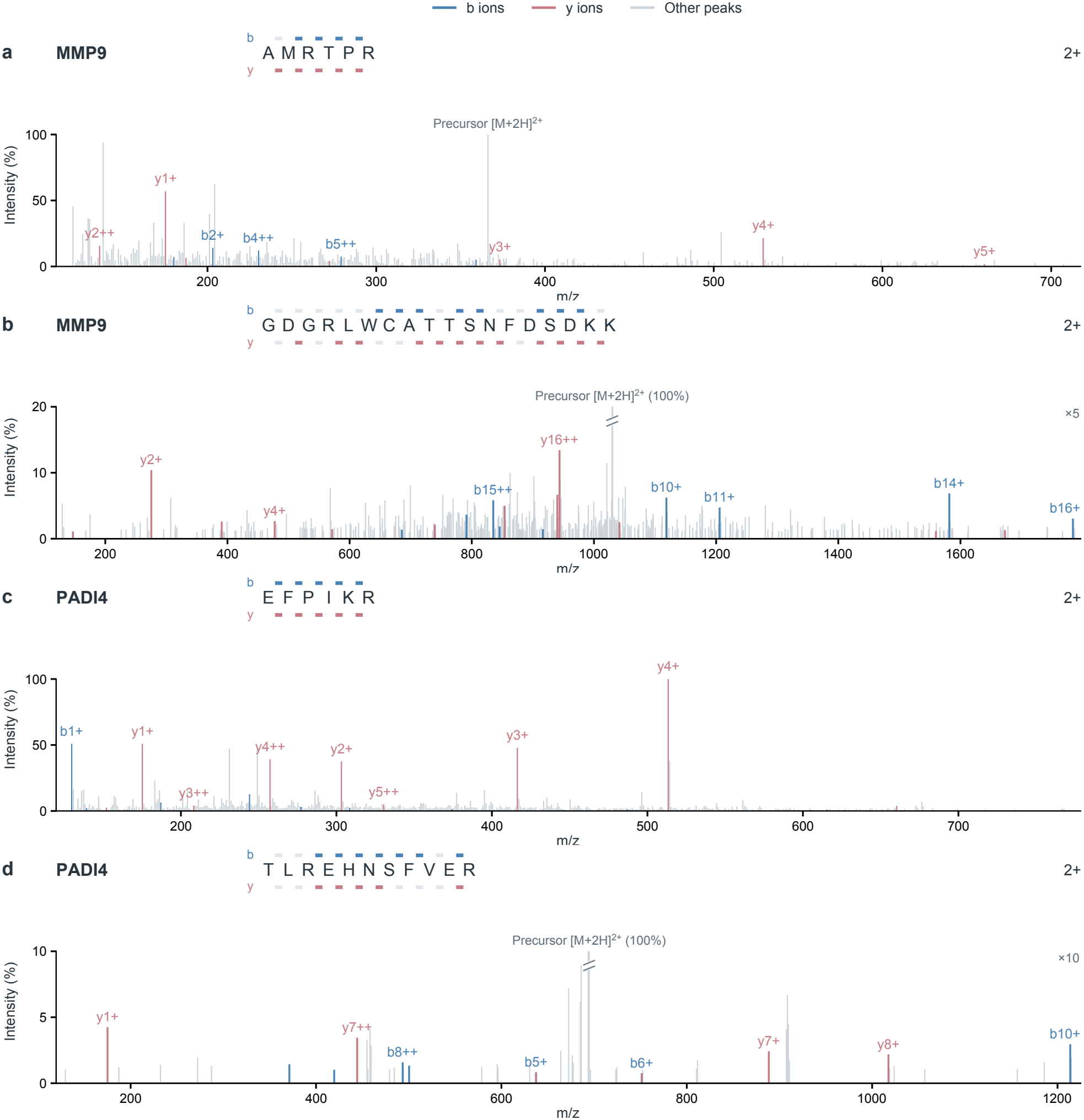
Observed tandem mass spectra and fragment coverage of cohort-wide added MMP9 and PADI4 peptides. **a**–**d**, Representative doubly charged spectra closest to the median spectral cosine among accepted unmodified PSMs (*q ≤* 0.01) for MMP9 AMRTPR (residues 93–98; **a**), MMP9 GDGRLWCATTSNFDSDKK (residues 367–384; **b**), PADI4 EFPIKR (residues 378–383; **c**) and PADI4 TLREHNSFVER (residues 534–544; **d**). Sequence strips mark matched *b*-ion (blue) and *y*-ion (red) backbone cleavages; gray peaks denote other observed signals. Unfragmented residual precursor ions are labeled in **a**, **b** and **d** ([M + 2H]^2+^ at theoretical monoisotopic *m/z* 366.20, 1,029.47 and 694.36, respectively). To display fragment series clearly, the relative-intensity axis is linearly magnified fivefold (0–20%) in **b** and tenfold (0–10%) in **d**, with the 100% precursor cluster clipped (double slash). Eight representative fragment matches are labeled per spectrum (0.5-Da tolerance; fixed cysteine carbamidomethylation).

**Supplementary Fig. S23.**
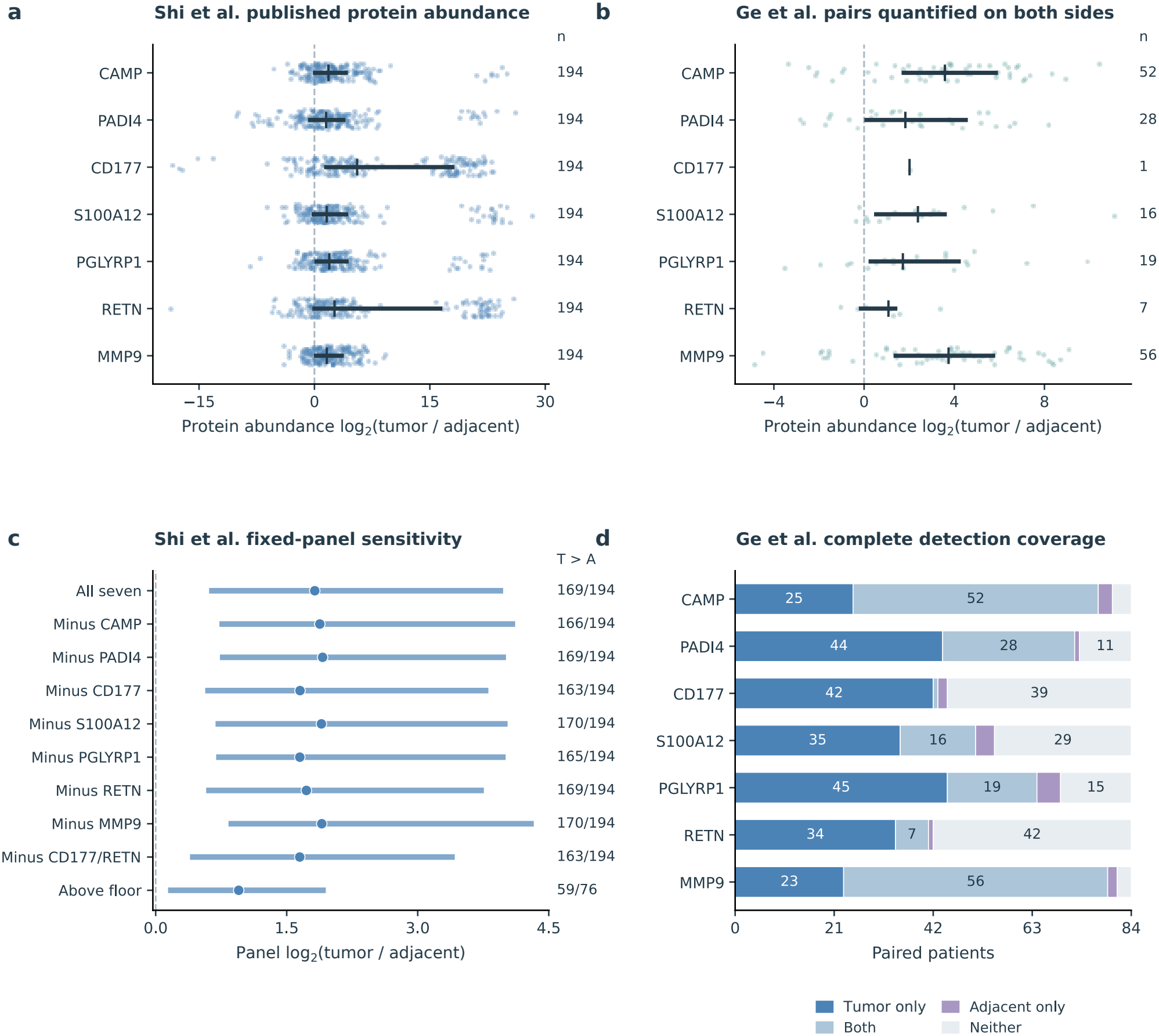
Published mass-spectrometry measurements for the gastric seven-protein panel. **a**, Patient-level log_2_ tumor-to-adjacent ratios in Shi et al. (194 pairs); positive clusters near log_2_ 18–25 reflect pairs at the recurrent deposited value of 10*^−^*^6^ (mainly CD177 and RETN) [48]. **b**, Corresponding ratios in Ge et al. (84 pairs), restricted to positive paired measurements [49]. Points denote patients; black ticks and bars show medians and interquartile ranges, with usable pair counts indicated on the right. **c**, Patient-level median panel ratios in Shi et al. for all seven proteins, leave-one-protein-out variants, CD177 and RETN exclusion and the subset retaining all seven proteins above 10*^−^*^6^ in both tissues (59 of 76 positive). **d**, All 84 Ge et al. pairs partitioned into tumor-only, both-detected, adjacent-only and neither-detected states, with zero values denoting non-detection.

## References

[1] Ruedi Aebersold and Matthias Mann. Mass spectrometry-based proteomics. Nature, 422(6928):198–207, 2003.

[2] Ruedi Aebersold and Matthias Mann. Mass-spectrometric exploration of proteome structure and function. Nature, 537(7620):347–355, 2016.

[3] Juan A Vizcaíno, Eric W Deutsch, Rui Wang, Attila Csordas, Florian Reisinger, Daniel Ríos, et al. ProteomeXchange provides globally coordinated proteomics data submission and dissemination. Nature Biotechnology, 32(3):223–226, 2014.

[4] Yasset Perez-Riverol, Jingwen Bai, Chakradhar Bandla, David García-Seisdedos, Suresh Hewapathirana, Selvakumar Kamatchinathan, et al. The PRIDE database resources in 2022: a hub for mass spectrometry-based proteomics evidences. Nucleic Acids Research, 50(D1):D543–D552, 2022.

[5] Mingxun Wang, Jian Wang, Jeremy Carver, Benjamin S. Pullman, Seong Won Cha, and Nuno Bandeira. Assembling the community-scale discoverable human proteome. Cell Systems, 7(4):412–421.e5, 2018.

[6] Daniel P Zolg, Mathias Wilhelm, Karsten Schnatbaum, Johannes Zerweck, Tobias Knaute, Bernard Delanghe, et al. Building ProteomeTools based on a complete synthetic human proteome. Nature Methods, 14(3):259–262, 2017.

[7] Andy T Kong, Felipe V Leprevost, Dmitry M Avtonomov, Dattatreya Mellacheruvu, and Alexey I Nesvizhskii. MSFragger: ultrafast and comprehensive peptide identification in mass spectrometry-based proteomics. Nature Methods, 14(5):513–520, 2017.

[8] Michael R. Lazear. Sage: an open-source tool for fast proteomics searching and quantification at scale. Journal of Proteome Research, 22(11):3652–3659, 2023.

[9] Yonghan Yu and Ming Li. Towards highly sensitive deep learning-based end-to-end database search for tandem mass spectrometry. Nature Machine Intelligence, 7(1):85–95, 2025.

[10] Jun A, Pu Liu, Yingying Sun, Jiaying Lin, Xiaofan Zhang, Zongxiang Nie, Jingnan Liu, Zhiguo Yu, Yuqi Zhang, Ziyuan Xing, Yi Chen, and Tiannan Guo. DDA-BERT: end-to-end training for data-dependent acquisition mass spectrometry-based proteomics. Nature Communications, 17:5752, 2026.

[11] Melih Yilmaz, William E. Fondrie, Wout Bittremieux, Carlo F. Melendez, Rowan Nelson, Varun Ananth, et al. Sequence-to-sequence translation from mass spectra to peptides with a transformer model. Nature Communications, 15(1):6427, 2024.

[12] Kevin Eloff, Konstantinos Kalogeropoulos, Amandla Mabona, Oliver Morell, Rachel Catzel, Esperanza Rivera-de Torre, et al. InstaNovo enables diffusion-powered de novo peptide sequencing in large-scale proteomics experiments. Nature Machine Intelligence, 7(4):565–579, 2025.

[13] Xiang Zhang, Tianze Ling, Zhi Jin, Sheng Xu, Zhiqiang Gao, Boyan Sun, et al. *π*-PrimeNovo: an accurate and efficient non-autoregressive deep learning model for de novo peptide sequencing. Nature Communications, 16(1):267, 2025.

[14] Jun A, Xiang Zhang, Xiaofan Zhang, Jiaqi Wei, Te Zhang, Yamin Deng, Pu Liu, Zongxiang Nie, Yiwen Yu, Yi Chen, Nanqing Dong, Zhiqiang Gao, Siqi Sun, and Tiannan Guo. MassNet: billion-scale AI-ready mass spectral corpus empowering scalable deep learning in proteomics. Nature Methods, 23:2206–2218, 2026.

[15] Wout Bittremieux, Damon H. May, Jeffrey Bilmes, and William Stafford Noble. A learned embedding for efficient joint analysis of millions of mass spectra. Nature Methods, 19(6):675–678, 2022.

[16] Siegfried Gessulat, Tobias Schmidt, Daniel Paul Zolg, Patroklos Samaras, Karsten Schnatbaum, Johannes Zerweck, et al. Prosit: proteome-wide prediction of peptide tandem mass spectra by deep learning. Nature Methods, 16(6):509–518, 2019.

[17] Xie-Xuan Zhou, Wen-Feng Zeng, Hao Chi, Chunjie Luo, Chao Liu, Jianfeng Zhan, et al. pDeep: predicting MS/MS spectra of peptides with deep learning. Analytical Chemistry, 89(23):12690–12697, 2017.

[18] Wen-Feng Zeng, Xie-Xuan Zhou, Sander Willems, Constantin Ammar, Maria Wahle, Isabell Bludau, et al. AlphaPept-Deep: a modular deep learning framework to predict peptide properties for proteomics. Nature Communications, 13(1):7238, 2022.

[19] Robbe Devreese, Alireza Nameni, Arthur Declercq, Emmy Terryn, Ralf Gabriels, Francis Impens, et al. Collisional cross-section prediction for multiconformational peptide ions with IM2Deep. Analytical Chemistry, 97(28):15113–15121, 2025.

[20] William E. Fondrie and William S. Noble. mokapot: fast and flexible semisupervised learning for peptide detection. Journal of Proteome Research, 20(4):1966–1971, 2021.

[21] Lukas Käll, Jesse D. Canterbury, Jason Weston, William Stafford Noble, and Michael J. MacCoss. Semi-supervised learning for peptide identification from shotgun proteomics datasets. Nature Methods, 4(11):923–925, 2007.

[22] Roman Bushuiev, Anton Bushuiev, Raman Samusevich, Corinna Brungs, Josef Sivic, and Tomáš Pluskal. Self-supervised learning of molecular representations from millions of tandem mass spectra using DreaMS. Nature Biotechnology, 44(4):630–640, 2026.

[23] Chinese Human Proteome Project (CNHPP) Consortium, Ying Jiang, Aihua Sun, Yang Zhao, Wantao Ying, Huichuan Sun, et al. Proteomics identifies new therapeutic targets of early-stage hepatocellular carcinoma. Nature, 567(7747):257–261, 2019.

[24] Florian Meier, Niklas D. Köhler, Andreas-David Brunner, Jean-Marc H. Wanka, Eugenia Voytik, Maximilian T. Strauss, et al. Deep learning the collisional cross sections of the peptide universe from a million experimental values. Nature Communications, 12(1):1185, 2021.

[25] Liudmila Prokhorenkova, Gleb Gusev, Aleksandr Vorobev, Anna Veronika Dorogush, and Andrey Gulin. CatBoost: unbiased boosting with categorical features. In Advances in Neural Information Processing Systems, volume 31, 2018.

[26] Ngoc Hieu Tran, Xianglilan Zhang, Lei Xin, Baozhen Shan, and Ming Li. De novo peptide sequencing by deep learning. Proceedings of the National Academy of Sciences, 114(31):8247–8252, 2017.

[27] Ngoc Hieu Tran, M. Ziaur Rahman, Lin He, Lei Xin, Baozhen Shan, and Ming Li. Complete de novo assembly of monoclonal antibody sequences. Scientific Reports, 6(1):31730, 2016.

[28] Jürgen Cox and Matthias Mann. MaxQuant enables high peptide identification rates, individualized p.p.b.-range mass accuracies and proteome-wide protein quantification. Nature Biotechnology, 26(12):1367–1372, 2008.

[29] Jürgen Cox, Nadin Neuhauser, Annette Michalski, Richard A. Scheltema, Jesper V. Olsen, and Matthias Mann. Andromeda: a peptide search engine integrated into the MaxQuant environment. Journal of Proteome Research, 10(4):1794–1805, 2011.

[30] Sangtae Kim and Pavel A. Pevzner. MS-GF+ makes progress towards a universal database search tool for proteomics. Nature Communications, 5(1):5277, 2014.

[31] Claudia Escher, Lukas Reiter, Brendan MacLean, Reto Ossola, Franz Herzog, John Chilton, et al. Using iRT, a normalized retention time for more targeted measurement of peptides. Proteomics, 12(8):1111–1121, 2012.

[32] Johannes Griss, Yasset Perez-Riverol, Steve Lewis, David L Tabb, José A Dianes, Noemi del Toro, et al. Recognizing millions of consistently unidentified spectra across hundreds of shotgun proteomics datasets. Nature Methods, 13(8):651–656, 2016.

[33] Wout Bittremieux, Kris Laukens, William Stafford Noble, and Pieter C. Dorrestein. Large-scale tandem mass spectrum clustering using fast nearest neighbor searching. Rapid Communications in Mass Spectrometry, 39(S1):e9153, 2025.

[34] Matthew The and Lukas Käll. MaRaCluster: a fragment rarity metric for clustering fragment spectra in shotgun proteomics. Journal of Proteome Research, 15(3):713–720, 2016.

[35] Johannes Griss, Joseph M Foster, Henning Hermjakob, and Juan Antonio Vizcaíno. PRIDE Cluster: building a consensus of proteomics data. Nature Methods, 10(2):95–96, 2013.

[36] Ilja E. Shapiro, Clélia Maschke, Justine Michaux, Huisong Pak, Laura Wessling, Tamara Verkerk, et al. Deleterious KOs in the HLA class I antigen processing and presentation machinery induce distinct changes in the immunopeptidome. Molecular & Cellular Proteomics, 24(5):100951, 2025.

[37] Ana Marcu, Leon Bichmann, Leon Kuchenbecker, et al. HLA Ligand Atlas: a benign reference of HLA-presented peptides to improve T-cell-based cancer immunotherapy. Journal for ImmunoTherapy of Cancer, 9(4):e002071, 2021.

[38] Timothy J. O’Donnell, Alex Rubinsteyn, and Uri Laserson. MHCflurry 2.0: improved pan-allele prediction of MHC class I-presented peptides by incorporating antigen processing. Cell Systems, 11(1):42–48.e7, 2020.

[39] Amir H. Asgary, Amirreza Aleyasin, Jonas A. Mehl, et al. PMGen: from peptide-MHC structure prediction to peptide generation. Bioinformatics, 42(6):btag381, 2026.

[40] John Jumper, Richard Evans, Alexander Pritzel, et al. Highly accurate protein structure prediction with AlphaFold. Nature, 596:583–589, 2021.

[41] Martin G. Klatt, Tao Dao, Zhiyuan Yang, Jianying Liu, Sung Soo Mun, et al. A TCR mimic CAR T cell specific for NDC80 is broadly reactive with solid tumors and hematologic malignancies. Blood, 140(8):861–874, 2022.

[42] Martha Nikopaschou, Martina Samiotaki, Anna Kannavou, Nikolaos V. Angelis, Ourania Tsitsilonis, George Panayotou, and Efstratios Stratikos. ERAP1 allotypes 2 and 10 differentially regulate the immunopeptidome of melanocytes. Immunology, 177(2):398–412, 2026.

[43] Xiaotian Ni, Zhaoli Tan, Chen Ding, Chunchao Zhang, Lan Song, Shuai Yang, et al. A region-resolved mucosa proteome of the human stomach. Nature Communications, 10(1):39, 2019.

[44] Hannes L. Röst, Uwe Schmitt, Ruedi Aebersold, and Lars Malmström. pyOpenMS: a Python-based interface to the OpenMS mass-spectrometry algorithm library. Proteomics, 14(1):74–77, 2014.

[45] Xueke Li, Qian Wang, Simin Luo, Zhanli Guo, Yan Xu, Xi Fu, Fengming You, and Yifang Jiang. High-throughput Olink proteomics elucidates the immuno-neurological landscape of gastric cancer. Journal of Proteome Research, 25(7):3634–3648, 2026.

[46] Qiujin Shen, Karol Polom, Coralie Williams, Felipe Marques Souza de Oliveira, Mariana Guergova-Kuras, Frédérique Lisacek, Niclas G. Karlsson, Franco Roviello, and Masood Kamali-Moghaddam. A targeted proteomics approach reveals a serum protein signature as diagnostic biomarker for resectable gastric cancer. EBioMedicine, 44:322–333, 2019.

[47] F. J. G. M. Kubben, C. F. M. Sier, W. van Duijn, G. Griffioen, R. Hanemaaijer, C. J. H. van de Velde, J. H. J. M. van Krieken, C. B. H. W. Lamers, and H. W. Verspaget. Matrix metalloproteinase-2 is a consistent prognostic factor in gastric cancer. British Journal of Cancer, 94(7):1035–1040, 2006.

[48] Wenhao Shi, Yushen Wang, Chen Xu, Yan Li, et al. Multilevel proteomic analyses reveal molecular diversity between diffuse-type and intestinal-type gastric cancer. Nature Communications, 14:835, 2023.

[49] Sai Ge, Xia Xia, Chen Ding, Bei Zhen, et al. A proteomic landscape of diffuse-type gastric cancer. Nature Communications, 9:1012, 2018.

[50] Florian Huber, Lars Ridder, Stefan Verhoeven, Jurriaan H. Spaaks, Faruk Diblen, Simon Rogers, and Justin J. J. van der Hooft. Spec2Vec: improved mass spectral similarity scoring through learning of structural relationships. PLOS Computational Biology, 17(2):e1008724, 2021.

[51] Florian Huber, Sven van der Burg, Justin J. J. van der Hooft, and Lars Ridder. MS2DeepScore: a novel deep learning similarity measure to compare tandem mass spectra. Journal of Cheminformatics, 13(1):84, 2021.

[52] Mingxun Wang, Jeremy J Carver, Vanessa V Phelan, Laura M Sanchez, Neha Garg, Yao Peng, et al. Sharing and community curation of mass spectrometry data with Global Natural Products Social Molecular Networking. Nature Biotechnology, 34(8):828–837, 2016.

[53] Ashish Vaswani, Noam Shazeer, Niki Parmar, Jakob Uszkoreit, Llion Jones, Aidan N. Gomez, Łukasz Kaiser, and Illia Polosukhin. Attention is all you need. In Advances in Neural Information Processing Systems, volume 30, 2017.

[54] Kaiming He, Haoqi Fan, Yuxin Wu, Saining Xie, and Ross Girshick. Momentum contrast for unsupervised visual representation learning. In Proceedings of the IEEE/CVF Conference on Computer Vision and Pattern Recognition, pages 9729–9738, 2020.

[55] Aaron van den Oord, Yazhe Li, and Oriol Vinyals. Representation learning with contrastive predictive coding. arXiv preprint arXiv:1807.03748, 2018.

[56] Ilya Loshchilov and Frank Hutter. Decoupled weight decay regularization. In International Conference on Learning Representations, 2019.

[57] The UniProt Consortium. UniProt: the Universal Protein Knowledgebase in 2025. Nucleic Acids Research, 53(D1):D609– D617, 2025.

[58] Schrödinger, LLC. The PyMOL Molecular Graphics System. https://pymol.org/. Accessed 12 October 2026.

[59] R. Vita, N. Blazeska, D. Marrama, et al. The Immune Epitope Database (IEDB): 2024 update. Nucleic Acids Research, 53(D1):D436–D443, 2025.

[60] Zeping Mao, Ruixue Zhang, Lei Xin, and Ming Li. Mitigating the missing-fragmentation problem in de novo peptide sequencing with a two-stage graph-based deep learning model. Nature Machine Intelligence, 5:1250–1260, 2023.

